# Young and undamaged recombinant albumin regulates skeletal muscle homeostasis and adaptation: a role for SPARC-dependent IGF-1 presentation

**DOI:** 10.64898/2026.12.16.774438

**Authors:** Enkai Li, Yuhang Gao, Zhenghang Ni, Xuan Dong, Jingyi Zhu, Zhangrao Huang, Yongzhang Luo

## Abstract

Low circulating albumin is associated with poor muscle health, but whether albumin itself contributes causally to skeletal muscle homeostasis has remained unclear. Here, we combined constitutive albumin deficiency and adult-onset albumin knockdown with albumin repletion in deficient mice and supplementation in selected models of ageing, catabolic stress, chronic disease and resistance training. Albumin deficiency exacerbated muscle wasting and impaired adaptive growth, whereas repletion and supplementation improved muscle preservation and training responses. Transcriptomic, proteomic and functional analyses identified IGF-1–IGF1R signalling as necessary for albumin-dependent muscle protection. Albumin associated reversibly with IGF-1 and promoted its SPARC-dependent membrane-proximal enrichment, supporting a model of enhanced local IGF-1 presentation and signalling. Muscle-specific IGF1R loss and global SPARC deficiency markedly blunted protection in vivo. Recombinant human serum albumin elicited IGF ligand- and SPARC-dependent responses in human primary skeletal myotubes. These findings identify circulating albumin availability as a determinant of skeletal muscle resilience and adaptive capacity.

## 1. Introduction

Skeletal muscle is essential for locomotion, physical function, and whole-body metabolic homeostasis. Its mass and strength decline with ageing and in diverse pathological conditions, contributing to frailty, disability, and adverse health outcomes[1,2]. Despite this vulnerability, skeletal muscle retains marked plasticity, adapting to mechanical loading while remaining susceptible to catabolic stress[3]. Accordingly, preserving muscle mass, strength and adaptive capacity is central to healthy ageing and disease resilience.

Albumin is the most abundant circulating protein and has classically been viewed as a determinant of plasma oncotic pressure and a high-capacity carrier for endogenous and exogenous ligands[4]. Yet observational studies have associated lower serum albumin concentrations with lower skeletal muscle mass and strength, subsequent declines in these measures, and smaller training-associated gains in muscle thickness in older adults[5–9]. These associations are difficult to interpret because hypoalbuminaemia commonly accompanies malnutrition, systemic inflammation, frailty, and chronic organ disease. Whether albumin availability itself contributes to skeletal muscle homeostasis, and how this circulating protein might regulate local muscle signalling, therefore remain unresolved.

Here, we combined constitutive albumin deficiency and adult-onset albumin knockdown with repletion in deficient mice and supplementation in selected models of ageing, catabolic stress, chronic disease and resistance training. Genetic and interventional studies established circulating albumin availability as a determinant of muscle resilience and adaptation, while multi-model omics and biochemical analyses implicated IGF/insulin-related signalling and proteostasis. Albumin potentiated IGF-1–IGF1R-associated signalling in mouse skeletal muscle cells, while recombinant human serum albumin elicited IGF ligand- and SPARC-dependent responses in human primary skeletal myotubes. Muscle-specific IGF1R loss and global SPARC deficiency markedly blunted albumin-dependent protection in vivo. Together, these findings support a model in which SPARC helps organize membrane-proximal albumin–IGF-1 co-enrichment, potentially facilitating local IGF-1 presentation and signalling.

## 2. Methods

### 2.1 Animals and ethical approval

Wild-type SPF-grade male C57BL/6J mice (WT) were purchased from Charles River. All animal studies were approved by the Institutional Animal Care and Use Committee of Tsinghua University (Beijing, China) and were conducted in accordance with institutional guidelines for the care and use of laboratory animals. Mice were housed under specific-pathogen-free barrier conditions at the Laboratory Animal Research Center, Tsinghua University (THU-LARC), at 23 °C under a 12-h light/12-h dark cycle, with ad libitum access to standard chow and water unless otherwise specified. Unless indicated otherwise, experiments were performed in male mice aged 9–13 weeks. Young and naturally aged cohorts were analysed at 16 and 80 weeks of age, respectively, and female validation cohorts were 11–14 weeks old. Mice were randomly assigned to experimental groups, and outcome analyses were performed blinded to group allocation. Each mouse constituted one biological replicate.

### 2.2 Mouse strains, breeding and genotyping

Constitutive albumin-knockout mice (AKO; *Alb*^−/−^; The Jackson Laboratory, strain no. 025200) and mice carrying floxed *Igf1r* alleles (*Igf1r*^fl/fl^; The Jackson Laboratory, strain no. 012251) were obtained from The Jackson Laboratory and subsequently maintained and expanded in-house. Albumin-floxed mice (C57BL/6JGpt-Albem1Cflox/Gpt; GemPharmatech, strain no. T009922) were obtained from GemPharmatech and bred in-house. Genotyping of the Jackson Laboratory lines was performed according to the corresponding vendor-recommended protocols. Global SPARC-knockout mice were custom generated by Beijing Vitalstar Biotechnology Co., Ltd. using CRISPR–Cas9-mediated genome editing. Genotypes were confirmed using allele-specific PCR primers provided by the supplier, and loss of SPARC protein in skeletal muscle was verified by immunoblotting. *Dmd* KO mice (B10-Dmd-KO; GemPharmatech, strain no. T003035) were purchased from GemPharmatech. SAMP8 and SAMR1 mice were purchased from Beijing HFK Bioscience Co., Ltd.

### 2.3 Generation of acquired depletion

Adult-onset albumin knockdown was induced in *Alb*^fl/fl^ mice by tail-vein administration of AAV2/8-iCre (Shanghai Taitool Bioscience Co., Ltd.) at 1 ×10¹¹ vector genomes (vg) per mouse at 6–8 weeks of age. Age-matched *Alb*^wt/wt^ controls received the same vector. Denervation and dexamethasone challenges began 21 and 22 days after AAV2/8-iCre administration, respectively. Reduced circulating albumin was confirmed by serum immunoblotting at the experimental endpoint. Skeletal muscle-specific IGF1R deletion was induced in *Igf1r*^fl/fl^ mice by tail-vein administration of MyoAAV2A-ACTA1-iCre (Shanghai Taitool Bioscience Co., Ltd.), based on the previously described muscle-tropic MyoAAV2A platform[10], at 5 ×10^11^ vector genomes (vg) per mouse at 6–8 weeks of age. *Igf1r*^wt/wt^ controls received the same vector. Catabolic challenges were initiated after establishment of skeletal muscle-specific IGF1R deletion.

### 2.4 Combined genetic models

Albumin-deficient mice carrying floxed *Igf1r* alleles were generated by crossing the corresponding parental lines, and skeletal muscle-specific IGF1R deletion was induced by MyoAAV2A-ACTA1-iCre as described above. Combined albumin- and SPARC-deficient mice were generated by intercrossing the constitutive albumin-knockout and global SPARC-knockout lines.

### 2.5 Pre-terminal food withdrawal and tissue collection

Except in designated 48-h fasting experiments, grip-strength testing was performed 4 h before euthanasia. Immediately after grip-strength assessment, food was withdrawn for 4 h while water remained available ad libitum. This standardized interval was used to reduce acute feeding- and insulin-related variability while limiting the broader metabolic and catabolic adaptations associated with prolonged fasting. Mice were deeply anaesthetized with tribromoethanol, and terminal blood was collected by orbital enucleation. Mice were subsequently euthanized by cervical dislocation, and skeletal muscles were dissected immediately after euthanasia and weights were recorded using an analytical balance before further processing. Body weight and tibial length were recorded for normalization of muscle mass where indicated.

### 2.6 Grip-strength testing

Absolute four-limb grip strength was measured using a grip-strength meter (YLS-13A; Yiyan Co. Ltd., Shanghai, China). Mice were allowed to grasp the grid with all four limbs and were gently pulled horizontally until grip release. Five measurements were obtained for each mouse, with a 30-s interval between consecutive trials. Maximum grip strength was defined as the highest value recorded across the five trials, whereas mean grip strength was calculated as the arithmetic mean of all five measurements.

### 2.7 Natural ageing cohorts

For physiological ageing studies, male WT and AKO mice were maintained under standard housing conditions and analysed at 16 weeks (young) or 80 weeks (aged) of age. Separate aged WT cohorts were used for albumin-supplementation experiments as indicated in the corresponding experimental design.

### 2.8 Sciatic denervation

Mice were anaesthetized by intraperitoneal injection of tribromoethanol (Avertin; Sigma-Aldrich, St. Louis, MO, USA; T48402) at 400 mg kg^−1^. Hair over the hindlimb was removed, and the skin and overlying fascia were opened to expose the sciatic nerve. For denervation, the sciatic nerve was transected and the incision was subsequently closed. Sham-operated limbs underwent the same surgical exposure without manipulation or transection of the sciatic nerve. Mice were euthanized 5 d after surgery.

### 2.9 Dexamethasone-induced muscle wasting

Dexamethasone (Dex; MedChemExpress, HY-14648) was administered intraperitoneally at 20 mg kg^−1^ once daily to induce glucocorticoid-associated skeletal muscle wasting. Male mice received Dex for 14 consecutive days, whereas female validation cohorts received Dex for 10 consecutive days. Control mice received an equivalent volume of vehicle consisting of 10% DMSO, 40% PEG300, 5% Tween 80 and 45% physiological saline (0.9% NaCl).

Model-specific rMSA treatment schedules are shown in the corresponding experimental schematics.

### 2.10 Fasting-induced muscle wasting

Mice assigned to the fasting condition were deprived of food for 48 h while retaining ad libitum access to water. Fed control mice retained ad libitum access to standard chow and water throughout the corresponding period.

### 2.11 LPS-induced muscle wasting

Lipopolysaccharide (LPS; Sigma-Aldrich, L2630) was dissolved in physiological saline (0.9% NaCl) and administered intraperitoneally at 1 mg kg^−1^ to induce acute inflammatory muscle wasting. Control mice received an equivalent volume of physiological saline. Tissues were collected 48 h after LPS administration. Model-specific rMSA treatment schedules are shown in the corresponding experimental schematics.

### 2.12 Chronic carbon tetrachloride liver injury

Chronic liver injury was induced in male WT mice by intraperitoneal administration of 10% (v/v) carbon tetrachloride (CCl_4_; Acmec, T94802) in corn oil at an injection volume of 2 ml kg^−1^ twice weekly for 12 weeks. Control mice received an equivalent volume of corn oil (Macklin, C805618). Animals were analysed at the end of the 12-week treatment period.

### 2.13 Adenine-induced chronic kidney disease

Chronic kidney injury was induced in male WT mice by feeding a diet containing 0.2% adenine (MedChemExpress, HY-B0152) for 21 d. Control mice received the corresponding control diet. Animals were analysed immediately after completion of the dietary intervention.

### 2.14 Transverse aortic constriction

Transverse aortic constriction (TAC) was performed in male WT mice using a protocol adapted from a previously described procedure[11]. Briefly, the transverse aorta was constricted between the brachiocephalic and left common carotid arteries using a 7-0 nylon suture tied around a 26-gauge needle, which was subsequently removed. Sham-operated mice underwent the corresponding surgical exposure without aortic ligation. Saline or rMSA was administered once weekly during postoperative weeks 1–13, and mice were analysed at week 14.

### 2.15 Genetic disease and accelerated-ageing models

Male *Dmd* KO mice (B10-Dmd-KO; GemPharmatech, T003035) and age-matched male C57BL/10 WT controls obtained from GemPharmatech entered the study at 4 weeks of age and were analysed at approximately 8 weeks of age. Male senescence-accelerated mouse prone 8 (SAMP8) mice and age-matched senescence-accelerated mouse resistant 1 (SAMR1) controls, obtained from Beijing HFK Bioscience Co., Ltd., entered the study at approximately 11 weeks of age, received saline or rMSA once weekly from 12 to 36 weeks of age and were analysed at 37 weeks of age. Experimental intervention schedules are shown in the corresponding schematics.

### 2.16 Albumin administration and control interventions

Ultrapure young and undamaged recombinant mouse serum albumin (rMSA) was prepared as previously described[12]. The designation “young and undamaged” was based on the free thiol content of rMSA and its low levels of carbonylation, advanced glycation end products and homocysteinylation[12]. Unless otherwise indicated, rMSA was administered intravenously via the tail vein at 1 g kg^−1^ body weight for albumin supplementation and at 1.5 g kg^−1^ body weight for albumin repletion. Control mice received an equal volume of sterile physiological saline (0.9% NaCl). For oral-albumin control experiments, rMSA was administered by oral gavage at 1.5 g kg^−1^ body weight. All groups in this experiment received both an intravenous and an oral intervention: mice receiving intravenous rMSA received oral saline, mice receiving oral rMSA received intravenous saline, and control mice received saline by both routes. For colloid-control experiments, Dextran 70 (MedChemExpress, HY-112624B) was administered intravenously at 1 g kg^−1^ body weight at the same concentration and injection volume as rMSA. Model-specific treatment schedules are shown in the corresponding experimental schematics.

### 2.17 Resistance-training protocol

A progressive weighted ladder-climbing protocol was used as a resistance-training paradigm. Mice climbed a 1-m ladder positioned at an 85° incline. External loads of different masses were secured to the tail with adhesive tape and were calculated relative to individual body weight. During week 1, mice underwent unloaded ladder climbing for acclimation. External loads were subsequently increased weekly to 50%, 75%, 100%, 125%, 150%, 175% and 200% of body weight during weeks 2–8, respectively. Each daily training session consisted of three sets of ten climbs from the bottom to the top of the ladder, with mice returned to the starting position after each climb and allowed to rest for 3 min between sets. Training was performed five times per week for 8 weeks, and all mice completed the prescribed climbing protocol. In the 8-week experiments, saline or rMSA was administered intravenously once weekly during weeks 0–7. WT mice received rMSA at 1 g kg^−1^ for supplementation, and AKO mice received 1.5 g kg^−1^ for repletion. Sedentary control mice did not undergo ladder training. Animals were analysed 48 h after the final training session. Grip strength was assessed 4 h before terminal tissue collection, immediately followed by the standardized 4-h food-withdrawal period described above.

Acute resistance-exercise experiments were performed in independent cohorts. Where indicated, mice received a single intravenous injection of rMSA via the tail vein 2 d before the exercise bout, at 1 g kg^−1^ body weight for supplementation in WT mice or 1.5 g kg^−1^ body weight for repletion in AKO mice. Corresponding control mice received an equal volume of saline, and sedentary controls were treated on the same schedule. Mice underwent unloaded ladder-climbing acclimation 1 d before the experimental bout. On the experimental day, mice completed six sets of five climbs, with external loads corresponding to 25%, 50%, 75%, 100%, 125% and 125% of body weight for sets 1–6, respectively, and a 2-min rest interval between sets. Immediately after exercise, food was withdrawn for 4 h while water remained available ad libitum. Sedentary control mice underwent the same 4-h food-withdrawal period without exercise. Gastrocnemius muscles were collected 4 h after completion of the exercise bout for subsequent immunoblot analysis.

### 2.18 Histology and morphometric analysis

Gastrocnemius muscles were fixed overnight in 4% paraformaldehyde and processed for paraffin embedding. Paraffin sections were subjected to haematoxylin and eosin (H&E) staining or wheat germ agglutinin (WGA) staining using WGA-Alexa Fluor 488 (Invitrogen, W11261) as indicated. Routine histological staining was performed using standard procedures. Myofibre cross-sectional area (CSA) was quantified using ImageJ. For each animal, at least 200 myofibres from at least two fields were analysed. CSA distributions were calculated separately for each mouse before aggregation across animals. In *Dmd* KO muscle, centrally nucleated myofibres were identified by the presence of centrally located nuclei, and their CSA was quantified accordingly.

### 2.19 Muscle-fibre typing

Gastrocnemius muscles were embedded in optimal cutting temperature (OCT) compound and processed as frozen sections for myofibre-type analysis. Sections were immunostained with rabbit anti-laminin antibody (1:150; Sigma-Aldrich, L9393) to delineate myofibre boundaries and with monoclonal antibodies against myosin heavy-chain (MyHC) isoforms: BA.D5 supernatant for type I fibres (1:100; Developmental Studies Hybridoma Bank (DSHB), Iowa City, IA, USA), SC.71 supernatant for type IIa fibres (1:100; DSHB) and BF.F3 IgM supernatant for type IIb fibres (1:100; DSHB). Secondary antibodies were Alexa Fluor 647-conjugated goat anti-mouse IgG2b (1:250; Invitrogen, A21242), Alexa Fluor 488-conjugated goat anti-mouse IgG1 (1:500; Invitrogen, A21121), Alexa Fluor 555-conjugated goat anti-mouse IgM (1:250; Invitrogen, A21426) and Alexa Fluor 405-conjugated goat anti-rabbit IgG (H+L) cross-adsorbed secondary antibody (1:500; Invitrogen, A31556), respectively. Myofibres were classified according to their MyHC immunoreactivity, and fibre-type-specific cross-sectional area was quantified using ImageJ. Type IIx fibres were not directly labelled or included in the fibre-type-specific analyses.

### 2.20 Fibrosis and organ-pathology analysis

Liver, kidney, skeletal muscle and cardiac tissues were fixed in 4% paraformaldehyde and processed for paraffin embedding. Masson’s trichrome, Sirius Red and periodic acid–Schiff (PAS) staining was performed using standard histological procedures. Fibrotic area was quantified using ImageJ by threshold-based measurement of positively stained area and expressed relative to the total tissue area analysed. At least three representative fields were analysed per animal, and measurements were performed blinded to experimental group. Tubular injury in PAS-stained kidney sections was assessed using a previously described semiquantitative scoring system[13].

### 2.21 C2C12 cell culture and experiments

C2C12 myoblasts (Procell, CL-0044) were maintained in Dulbecco’s modified Eagle medium (DMEM) supplemented with 10% fetal bovine serum. Myogenic differentiation was induced by switching to DMEM supplemented with 2% horse serum for 5–7 d. Differentiated myotubes were serum-starved overnight before experimental treatments. Unless otherwise indicated, serum-starved C2C12 myotubes were treated with rMSA at 150 μM for 4 h. For concentration-response experiments, rMSA was applied at the concentrations indicated in the corresponding figures, whereas time-course experiments used 150 μM rMSA for the indicated durations. For induction of myotube atrophy, differentiated C2C12 myotubes were treated with dexamethasone (Dex; MedChemExpress, HY-14648; 10 μM) or tumour necrosis factor-alpha (TNF-alpha; MedChemExpress, HY-P7090; 20 ng ml^−1^) for 24 h, with rMSA added during the final 4 h of treatment. Dex was prepared in DMSO and TNF-alpha in double-distilled water (ddH₂O), with the corresponding vehicles used as controls. Bovine serum albumin (BSA; Beyotime, ST025) was used at 150 μM as a protein control where indicated. For comparison of albumin preparations, differentiated C2C12 myotubes were treated with plasma-derived mouse serum albumin (pMSA) or rMSA at 150 μM for 4 h. For assessment of de novo protein synthesis using the surface sensing of translation (SUnSET) assay[14], differentiated serum-starved C2C12 myotubes were treated with vehicle or rMSA (150 μM) for 4 h, with puromycin (MedChemExpress, HY-B1743; 0.1 μg ml^−1^) added during the final 1 h. Puromycin incorporation was detected by immunoblotting using an anti-puromycin rabbit monoclonal antibody (ABclonal, A23031; 1:5,000), and integrated whole-lane anti-puromycin immunoreactivity was quantified and normalised to beta-actin.

### 2.22 Human primary skeletal muscle cell culture and experiments

Human primary skeletal muscle cells (Procell, CP-H095) were maintained in Human Skeletal Muscle Cell Complete Medium (Procell, CM-H095) according to the manufacturer’s recommendations. Cells were differentiated into myotubes for 5–7 d in differentiation medium containing 2% horse serum and serum-starved overnight before experimental treatments. Young and undamaged recombinant human serum albumin (rHSA) was applied at 150 μM for 4 h where indicated. Like rMSA, rHSA was assessed for molecular quality and met the same criteria for “young and undamaged” albumin[12].

### 2.23 Antibody-based interventions and pharmacological inhibition

For ligand-neutralization experiments, differentiated serum-starved myotubes were treated for 24 h with either an anti-mouse IGF-1 monoclonal antibody (clone 126002; R&D Systems, MAB791; 5 μg ml^−1^) or the corresponding Armenian hamster IgG isotype control (clone HTK888; BioLegend, 400969; 5 μg ml^−1^) for C2C12 experiments, or with xentuzumab (MedChemExpress, HY-P99274; 0.5 μM) or an isotype-matched human IgG1 λ2 control antibody (MedChemExpress, HY-P990096) for human primary skeletal myotube experiments. rMSA or rHSA was added during the final 4 h, as applicable. For antibody-mediated SPARC blockade, C2C12 myotubes were serum-starved overnight and subsequently incubated with an anti-SPARC antibody (R&D Systems, MAB942; 50 μg ml^−1^) or a rat IgG2b isotype control (clone LTF-2; Proteintech, 65211-1-Ig) for 24 h. rMSA (150 μM) was added during the final 4 h of antibody treatment. IGF1R was pharmacologically inhibited using NVP-ADW742 (Selleck Chemicals, S1088; 10 μM), whereas protein tyrosine phosphatase 1B (PTP1B) was inhibited using TCS-401 (MedChemExpress, HY-12312; 1 μM). Inhibitors were applied for 24 h, with rMSA added during the final 4 h where indicated. Recombinant IGF-1 (MedChemExpress, HY-P7070) was used at 50 ng ml^−1^ for IGF-1 add-back and signalling-kinetics experiments.

### 2.24 Myotube immunofluorescence and morphometric analysis

C2C12 myotubes were fixed with 4% paraformaldehyde for 15 min, permeabilized with 0.1% Triton X-100 for 15 min and blocked with goat serum for 30 min. Myotubes were incubated with the MF-20 monoclonal antibody against myosin heavy chain (MyHC; DSHB; 1:100), followed by FITC-conjugated secondary antibody (ZSbio; 1:100). Nuclei were counterstained with DAPI (Beyotime, C1002). Myotube diameter was quantified using ImageJ by measuring the widest region of each MyHC-positive myotube. At least three representative fields were analysed per independent experiment. Measurements from individual myotubes within an experiment were averaged to generate a single experiment-level value for statistical analysis.

### 2.25 siRNA-mediated knockdown

Small interfering RNAs (siRNAs) targeting mouse SPARC, human SPARC, integrin β1 (ITGB1), integrin β3 (ITGB3) or integrin αV (ITGAV), together with a non-targeting control siRNA, were designed and synthesized by GenePharma. The target-specific siRNA sequences were as follows: mouse SPARC, sense 5′-GCUGGAUCAGCACCCUAUUTT-3′ and antisense 5′-AAUAGGGUGCUGAUCCAGCTT-3′; human SPARC, sense 5′-GAGGACAACAACCUUCUGATT-3′ and antisense 5′-UCAGAAGGUUGUUGUCCUCTT-3′; mouse ITGB1, sense 5′-CCAGACGGAGUAACAAUAATT-3′ and antisense 5′-UUAUUGUUACUCCGUCUGGTT-3′; mouse ITGB3, sense 5′-GGUGCUCAGAUGAGACUUUTT-3′ and antisense 5′-AAAGUCUCAUCUGAGCACCTT-3′; and mouse ITGAV, sense 5′-GACCCGUUGUCACUGUAAATT-3′ and antisense 5′-UUUACAGUGACAACGGGUCTT-3′. Cells were transfected with siRNAs at a final concentration of 50 nM using siRNA-Mate Plus transfection reagent (GenePharma, G04026) according to the manufacturer’s protocol. At 48 h after transfection, cells were serum-starved overnight before subsequent experimental treatments. Knockdown efficiency was verified at the protein level by immunoblotting. For assessment of direct IGF-1 responsiveness after SPARC depletion, control- and SPARC-siRNA-transfected myotubes were treated with recombinant IGF-1 (50 ng ml^−1^) for 1 h.

### 2.26 SPARC overexpression

SPARC-expression and GFP control plasmids based on the pcDNA3.1 vector were generated by GenePharma. Cells were transfected with 1 μg plasmid DNA using jetPRIME® transfection reagent according to the manufacturer’s instructions. At 48 h after transfection, cells were serum-starved. rMSA was added at 68 h after transfection, and cells were collected at 72 h, corresponding to a final 4-h rMSA treatment period. SPARC overexpression was verified by immunoblotting.

### 2.27 Immunoblotting

Cells and tissue samples were lysed in western-blot lysis buffer (Beyotime, P0013) supplemented with a combined protease and phosphatase inhibitor cocktail (Beyotime, P1048). Protein concentrations were initially determined using a bicinchoninic acid (BCA) assay. Because severe skeletal muscle wasting can alter the relative abundance of major contractile and loading-control proteins, protein input was optimized where necessary in preliminary blots to maintain loading-control and target signals within a non-saturating detection range. Quantitative analyses were subsequently performed using the target-specific normalization strategy described below. Aliquots of the same protein lysates were resolved on parallel SDS–PAGE gels and transferred to polyvinylidene difluoride (PVDF) membranes. Membranes were blocked with 10% non-fat milk and incubated with the indicated primary antibodies overnight at 4 °C, followed by horseradish peroxidase (HRP)-conjugated secondary antibodies (Cell Signaling Technology) for 1 h. Immunoreactive bands were visualized using Western Blotting Luminol Reagent (Santa Cruz Biotechnology, sc-2048) and imaged using a CCD-based chemiluminescence imaging system (Tanon 4600SF). Band intensities were quantified using ImageJ. Except for p-IGF1R/p-IR in IGF1R-deficient muscle, phosphorylated proteins were normalised to their corresponding total proteins, whereas non-phosphorylated proteins were normalised to the indicated loading control. In IGF1R-deficient muscle, p-IGF1R/p-IR was normalised to vinculin. Each immunoblot shown represents one independent experiment or a set of biological replicates, as applicable, and densitometric measurements from independent experiments or biological replicates were used for quantitative analysis.

Unless otherwise specified, primary antibodies were used at a dilution of 1:1,000. For detection of p-IGF1R/p-IR in mouse tissues and C2C12 cell lysates, phospho-IGF-I receptor β (Tyr1135/1136)/insulin receptor β (Tyr1150/1151) antibody (19H7; Cell Signaling Technology, 3024L) was used. Human primary skeletal muscle cell lysates were analysed using an anti-phospho-IGF1R (Tyr1131/Tyr1135/Tyr1136)/INSR (Tyr1158/Tyr1162/Tyr1163) antibody (Abcam, ab5681). Total IGF1R was detected using anti-IGF1R (Abcam, ab182408) in mouse tissues, IGF1R/CD221 polyclonal antibody (Proteintech, 20254-1-AP) in the indicated mouse tissues and human primary skeletal muscle cells, or IGF-I receptor β (D23H3) antibody (Cell Signaling Technology, 9750L) in C2C12 cells. Other primary antibodies were against phospho-AKT (Ser473; D9E; Cell Signaling Technology, 4060S), pan-AKT (40D4; Cell Signaling Technology, 2920S), ERK1/2 (p44/42 MAPK; 137F5; Cell Signaling Technology, 4695S), phospho-ERK1/2 (Thr202/Tyr204; D13.14.4E; Cell Signaling Technology, 4370S), mTOR (7C10; Cell Signaling Technology, 2983S), phospho-mTOR (Ser2448; D9C2; Cell Signaling Technology, 5536S), p70 S6 kinase 1 (S6K1; E8K6T; Cell Signaling Technology, 34475S), phospho-p70 S6 kinase (Thr389; 108D2; Cell Signaling Technology, 9234S), 4E-BP1 (53H11; Cell Signaling Technology, 9644S), phospho-4E-BP1 (Thr37/46; 236B4; Cell Signaling Technology, 2855S), FoxO1 (C29H4; Cell Signaling Technology, 2880S), FoxO3a (75D8; Cell Signaling Technology, 2497S), phospho-FoxO1 (Thr24)/FoxO3a (Thr32) (Cell Signaling Technology, 9464S), SPARC (D10F10; Cell Signaling Technology, 8725S), albumin (EPR20195; Abcam, ab207327), MAFbx/FBXO32 (EPR9148(2); Abcam, ab168372), MuRF1 (C-11; Santa Cruz Biotechnology, sc-398608; 1:200), MyHC (MF-20; DSHB; 1:100), integrin β1/CD29 (Proteintech, 12594-1-AP), integrin β3/CD61 (Proteintech, 18309-1-AP), integrin αV (Proteintech, 27096-1-AP), vinculin (E1E9V; Cell Signaling Technology, 13901S) and beta-actin (13E5; Cell Signaling Technology, 4970S).

### 2.28 RNA isolation and quantitative reverse-transcription PCR

Total RNA was extracted from differentiated C2C12 myotubes using the HiPure Universal RNA Mini Kit (Magen, R4130-02) according to the manufacturer’s instructions. Genomic DNA was removed and first-strand cDNA was synthesized using HiScript IV RT SuperMix for qPCR (+gDNA wiper) (Vazyme, R423-01). Quantitative reverse-transcription PCR (RT–qPCR) was performed using Taq Pro Universal SYBR qPCR Master Mix (Vazyme, Q712-02) on a LightCycler 480 II Real-Time PCR System (Roche). Relative *Igf1* mRNA expression was normalised to *Actb* and calculated using the 2^−ΔΔCt^ method relative to the corresponding control condition. Primer sequences were as follows: *Igf1*, forward 5′-GGCATTGTGGATGAGTGTTG-3′ and reverse 5′-TCTCCTTTGCAGCTTCGTTT-3′; *Actb*, forward 5′-AGCCATGTACGTAGCCATCC-3′ and reverse 5′-CTCTCAGCTGTGGTGGTGAA-3′.

### 2.29 Fluorescent protein imaging by TIRF microscopy

Undifferentiated C2C12 cells were used for total internal reflection fluorescence (TIRF) imaging because differentiated C2C12 myotubes, which require high cell density and extensive cell–cell contact for myogenic differentiation, form closely apposed and geometrically complex multinucleated structures that are unsuitable for resolving membrane-proximal fluorescence at the coverslip interface. Undifferentiated C2C12 cells were therefore used as an imaging-compatible myogenic-cell model. Before TIRF imaging or signalling-validation experiments, cells were serum-starved overnight. Their suitability for these experiments was independently assessed by confirming that rMSA elicited receptor-associated and AKT phosphorylation responses comparable in direction to those observed in differentiated C2C12 myotubes.

Alexa Fluor 647-labelled IGF-1 (AF647–IGF-1) was custom prepared by MedChemExpress from recombinant IGF-1 (HY-P7070). Plasma membranes were labelled with XFD350 and Alexa Fluor 488 conjugated wheat germ agglutinin (XFD350-WGA; AAT Bioquest, 25495; AF488-WGA; Invitrogen, W11261) at 5 μg ml^−1^ for 15 min before imaging. Cells were then washed three times with culture medium to remove excess WGA. AF488–WGA was used in Fig. 6d and XFD350–WGA in Fig. 6e,f. For SPARC–RFP imaging, C2C12 cells were transfected using the same transfection conditions as for SPARC overexpression. Cells were treated with AF647–IGF-1 (50 ng ml^−1^) and with BSA, rMSA or FITC-labelled rMSA (each at 150 μM), as indicated. Live-cell TIRF imaging was performed at 37 °C in 5% CO_2_ using an Olympus IX83-ZDC microscope equipped with a ×100 oil-immersion objective. Imaging was initiated at the time of treatment and continued for 15 min to follow membrane-proximal fluorescence dynamics. One cell-containing field was followed during each imaging experiment because of the restricted TIRF imaging field. Experiments were independently repeated at least three times, and representative images are shown.

### 2.30 Sequential acid stripping of cell-associated IGF-1

C2C12 myoblasts and differentiated myotubes were incubated with IGF-1 (50 ng ml^−1^) with or without rMSA (150 μM) for 15 min before acid stripping. Acid-strippable and acid-resistant cell-associated IGF-1 were separated using a sequential acid-stripping and cell-lysis procedure adapted from a published method[15]. Following the indicated treatments, cells were gently washed twice with ice-cold PBS without BSA and incubated with ice-cold acid-stripping buffer containing 0.2 M acetic acid and 0.5 M NaCl (pH 2.5) for 5 min at 4 °C. The acid eluate was collected as the acid-strippable fraction and adjusted to approximately neutral pH with Tris. Cells were subsequently lysed in NP-40 lysis buffer (Beyotime, P0013F) to recover the acid-resistant cell-associated fraction. IGF-1 in both fractions was measured by ELISA as described below.

For pharmacological experiments, cells were pretreated with Dyngo-4a (80 μM; MedChemExpress, HY-13863), dissolved in DMSO, or vehicle for 30 min before simultaneous addition of rMSA and IGF-1[16]. Dyngo-4a remained present throughout the subsequent incubation. Cells were collected after 15 min for acid stripping and ELISA analysis. For signalling analyses, parallel cultures were incubated with rMSA and IGF-1 for 4 h in the continued presence of Dyngo-4a or vehicle and collected without acid stripping. Immunoblotting and quantification were performed as described above.

### 2.31 Serum albumin and IGF-1 measurements

Serum albumin concentrations were measured using the bromocresol green method on a Toshiba automated biochemical analyser at an independent clinical testing centre. IGF-1 concentrations in mouse serum and C2C12-conditioned medium were measured using a mouse IGF-1 ELISA kit (ElaBoX, SEKM-0096). Samples analysed without prior acid dissociation were operationally defined as the assay-defined free IGF-1 fraction. For measurement of total IGF-1[17], samples were treated with 1 M HCl for 30 min to dissociate protein-bound IGF-1 and subsequently neutralized with pH 9.0 Tris–HCl before analysis using the same ELISA assay. The assay-defined free-to-total IGF-1 ratio was calculated by dividing the concentration measured without acid dissociation by that measured after acid dissociation. For C2C12 experiments, conditioned medium was collected at the indicated time points between 2 and 6 h after treatment with rMSA (150 μM). Analytical validation of the IGF-1 measurements included spike-recovery and dilution-parallelism experiments using vehicle- and rMSA-conditioned media. For spike-recovery analysis, recombinant IGF-1 was added to increase the expected concentration by 300 pg ml^−1^, and samples were analysed with or without acid dissociation; concentrations from acid-dissociated samples were corrected for the dilution introduced during acidification and neutralization. For dilution-parallelism analysis, samples were measured neat and at 1:2, 1:3 and 1:4 dilutions, with concentrations back-calculated using the corresponding dilution factors. In a cell-free reconstruction, culture medium containing rMSA (150 μM) and/or recombinant IGF-1 (500 pg ml^−1^) was analysed under non-dissociated and acid-dissociated conditions. The dissociation-dependent pattern was independently assessed using a Mouse/Rat IGF1 ELISA Kit (Proteintech, KE20037).

### 2.32 Surface plasmon resonance

Surface plasmon resonance (SPR) measurements were performed using a Biacore 8K+ system with a CM5 sensor chip. Recombinant mouse IGF-1 (MedChemExpress, HY-P7070) was immobilized on the sensor surface by amine coupling, and rMSA was injected as the analyte at concentrations of 12, 24, 47, 94, 188, 375, 750 and 1,500 μM. Measurements were performed at room temperature at a flow rate of 30 μl min^−1^, with a contact time of 90 s followed by a 90-s dissociation phase. SPR responses were corrected using the reference channel and blank injections. Owing to the low-affinity and rapidly reversible nature of the interaction, concentration-dependent response values measured during the late association phase were fitted by nonlinear regression using the one-site total binding model in GraphPad Prism. The resulting apparent dissociation constant (*K*_D_) was approximately 700 μM.

### 2.33 RNA sequencing

Gastrocnemius muscle samples from WT and AKO mice subjected to fasting, denervation, Dex, LPS or ageing paradigms were submitted directly to BGI (Wuhan, China), where RNA extraction, quality assessment, library preparation and sequencing were performed. Total RNA was extracted from the submitted muscle tissues by BGI. Poly(A)+ mRNA was enriched using oligo(dT)-conjugated magnetic beads and fragmented before reverse transcription using random N6 primers. Double-stranded cDNA was subsequently generated, end-repaired, A-tailed and ligated to sequencing adapters, followed by PCR amplification and library circularization. Libraries that passed quality control were sequenced on the DNBSEQ platform using 150-bp paired-end reads (PE150). For the fasting cohort, *n* = 6 mice per group were analysed; for the denervation, dexamethasone and lipopolysaccharide cohorts, *n* = 4 mice per group; and for the ageing cohort, *n* = 6 WT and *n* = 4 AKO mice. Each RNA-sequencing library was generated from gastrocnemius muscle from one biologically independent mouse. Raw sequencing reads were filtered using SOAPnuke (v1.5.6) to remove adapter-contaminated, ambiguous-base-containing and low-quality reads. Clean reads were aligned to the mouse reference genome using HISAT2 (v2.2.1) and to the reference gene set using Bowtie2 (v2.3.4.3), and gene expression was quantified using RSEM. Differential expression between AKO and WT samples within each experimental model was analysed using DESeq2 (v1.40.2). *P* values were adjusted for multiple testing, and genes with *q* < 0.05 were considered differentially expressed for global differential-expression analyses.

### 2.34 RNA-seq pathway and candidate-module analyses

Kyoto Encyclopedia of Genes and Genomes (KEGG) over-representation analysis was performed separately for the AKO-versus-WT comparison within each of the fasting, denervation, dexamethasone, lipopolysaccharide and ageing models. Differentially expressed genes with *q* < 0.10 were used as input, with upregulated and downregulated genes analysed together to provide a direction-agnostic assessment of pathway perturbation. KEGG enrichment was performed using a hypergeometric test implemented with Phyper as part of the BGI analysis workflow, with multiple-testing-adjusted *q* values calculated for enriched pathways.

For cross-model visualization, 15 biologically prespecified pathways relevant to growth-factor signalling, proteostasis, metabolic adaptation and structural regulation were selected from the enrichment outputs: Insulin signalling, PI3K–Akt signalling, mTOR signalling, FoxO signalling, AMPK signalling, MAPK signalling, PPAR signalling, Insulin resistance, Ubiquitin-mediated proteolysis, Proteasome, Autophagy, Lysosome, Oxidative phosphorylation, Apoptosis and Focal adhesion. Bubble size represents the number of mapped differentially expressed genes, whereas colour represents the pathway-level FDR *q* value. Pathways not recovered in the enrichment output for a given model were designated as NA.

For the candidate-gene analysis, a literature-informed panel of 60 genes was predefined and grouped into six functional modules: IGF/insulin input, PI3K–AKT–MAPK relay, mTOR-dependent translation, FoxO-regulated atrophy and proteostasis, autophagy–lysosome function and metabolic adaptation. For each gene, the DESeq2-derived log_2_ fold change for AKO versus WT was displayed across the five models. The heat-map colour scale was restricted to −1 to +1 for visualization, without altering the underlying statistical analysis. Gene-level significance was annotated using the corresponding multiple-testing-adjusted *q* values.

### 2.35 Quantitative proteomic analysis

Gastrocnemius muscle samples from 80-week-old WT and AKO mice were submitted directly to BGI (Wuhan, China), where protein extraction, quality control, proteolytic digestion, LC–MS/MS acquisition and primary quantitative analysis were performed. The final dataset comprised six WT and four AKO samples, each derived from one biologically independent mouse. Approximately 100 μg protein per sample was processed using 10-kDa ultrafiltration devices and digested with trypsin at a trypsin-to-protein mass ratio of 1:20 for 4 h at 37 °C. Peptides were separated using an UltiMate 3000 UHPLC system and analysed on a Q Exactive HF-X mass spectrometer (Thermo Fisher Scientific) in data-independent acquisition (DIA) mode for label-free protein quantification. DIA acquisition covered an *m/z* range of 400–1,250 using 45 consecutive isolation windows. Full MS scans were acquired at a resolution of 120,000 with a maximum injection time of 50 ms, and fragment ions were detected in the Orbitrap at a resolution of 30,000 using higher-energy collisional dissociation with stepped normalised collision energies of 22.5, 25 and 27.5 and an automatic gain control target of 1 × 10^6^. Database searching used trypsin specificity with up to two missed cleavages, precursor and fragment mass tolerances of 20 ppm, and false discovery rates of 1% at both the peptide-spectrum-match and protein levels. Carbamidomethylation of cysteine was specified as a fixed modification, whereas oxidation of methionine, protein N-terminal acetylation and deamidation of asparagine and glutamine were specified as variable modifications. Protein abundance differences between aged AKO and WT muscle were assessed using Welch’s two-sample *t*-test within the BGI analysis workflow, and multiple-testing-adjusted *q* values generated by the Dr.Tom platform (https://biosys.bgi.com/) were used for statistical inference. Proteins with *q* < 0.05 were considered differentially abundant.

### 2.36 Proteomic pathway enrichment

KEGG pathway over-representation analysis of the aged AKO-versus-WT proteomic dataset was performed by BGI Genomics using a hypergeometric test. Multiple-testing-adjusted *q* values were generated within the Dr.Tom analysis platform (https://biosys.bgi.com/). For cross-pathway visualization, pathways classified primarily as human-disease annotations were excluded to reduce annotation redundancy, and the remaining pathways were ranked according to nominal *P* value. The five highest-ranking pathways were displayed in Fig. 2e. Rich ratio was calculated as the number of differentially abundant proteins mapped to a pathway divided by the number of all identified proteins annotated to that pathway; bubble size represents the number of mapped proteins and colour represents −log_10_(nominal *P* value). Pathways with *q* < 0.05 were considered significant after correction for multiple testing, whereas pathways with nominal *P* < 0.05 but *q* ≥ 0.05 were considered nominally enriched.

**Fig. 1.**
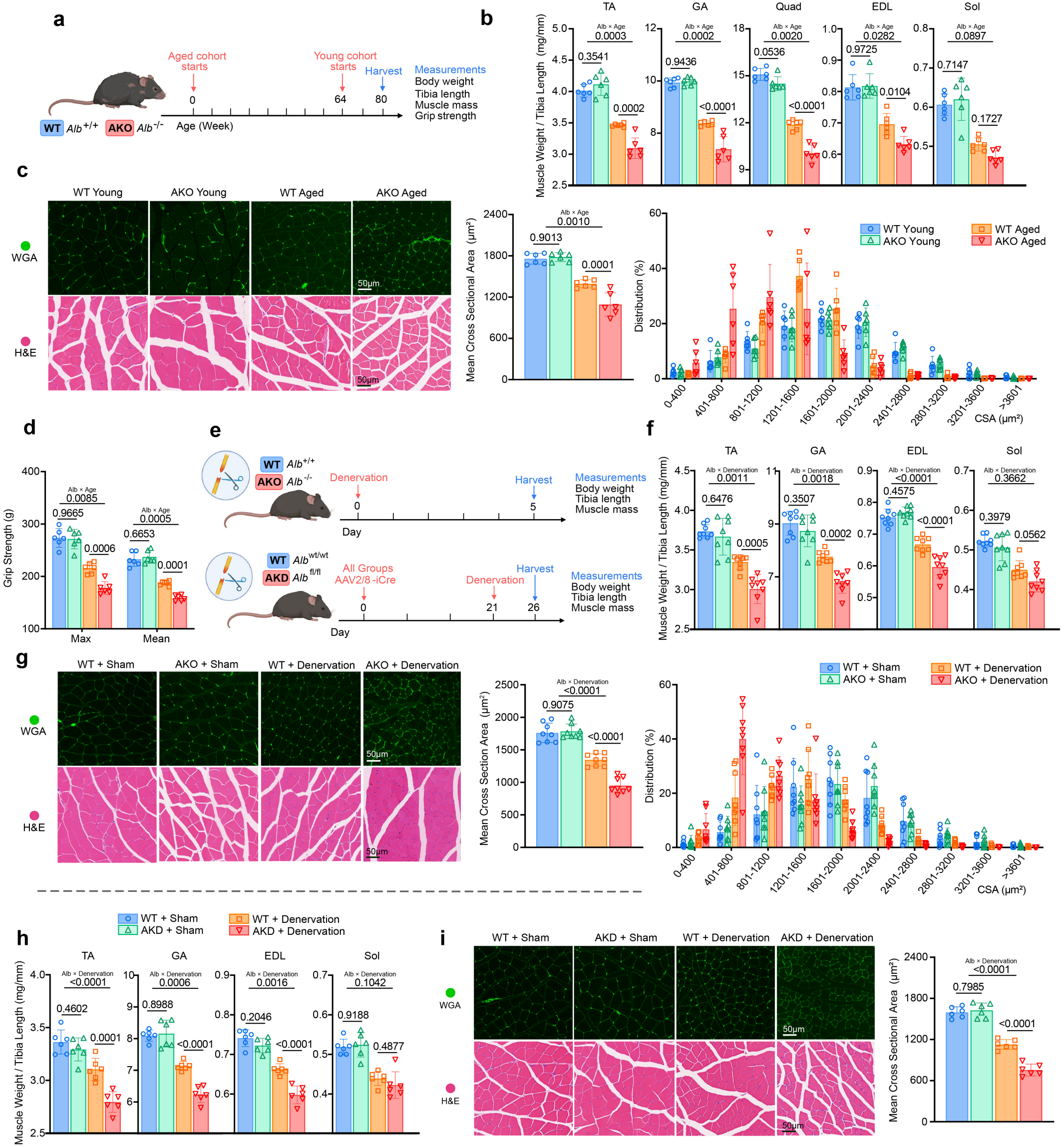
Albumin deficiency exacerbates age- and denervation-associated skeletal muscle wasting. (a) Experimental design for 16-week-old (young) and 80-week-old (aged) male wild-type (WT; *Alb*^+/+^) and constitutive albumin-knockout (AKO; *Alb*^−/−^) mice. (b) Tibialis anterior (TA), gastrocnemius (GA), quadriceps (Quad), extensor digitorum longus (EDL) and soleus (Sol) weights normalised to tibial length. (c) Representative wheat germ agglutinin (WGA)- and haematoxylin and eosin (H&E)-stained GA sections, mean myofibre cross-sectional area (CSA) and CSA distribution. (d) Absolute maximum and mean four-limb grip strength. (e) Designs for unilateral sciatic denervation in constitutive AKO mice and AAV2/8-iCre-induced adult-onset albumin knockdown (AKD, *Alb*^fl/fl^) mice. (f–i) Muscle weights normalised to tibial length (f, h) and GA histology and morphometry (g, i) in WT and AKO mice (f, g; *n* = 8 per genotype) or WT and AKD mice (h, i; *n* = 6 per genotype) 5 days after denervation. For (b–d), *n* = 6 mice per group. Data are mean ±SD; each point represents one biologically independent mouse. Ordinary two-way ANOVA followed by Šídák’s multiple-comparisons test was used for (b, d) and mean CSA in (c, g, i); two-way repeated-measures ANOVA followed by Šídák’s test was used for (f, h), with limbs paired within mice. CSA distributions show mouse-level percentages within each interval. Exact interaction and multiplicity-adjusted *P* values are shown. Scale bars, 50 μm.

**Fig. 2.**
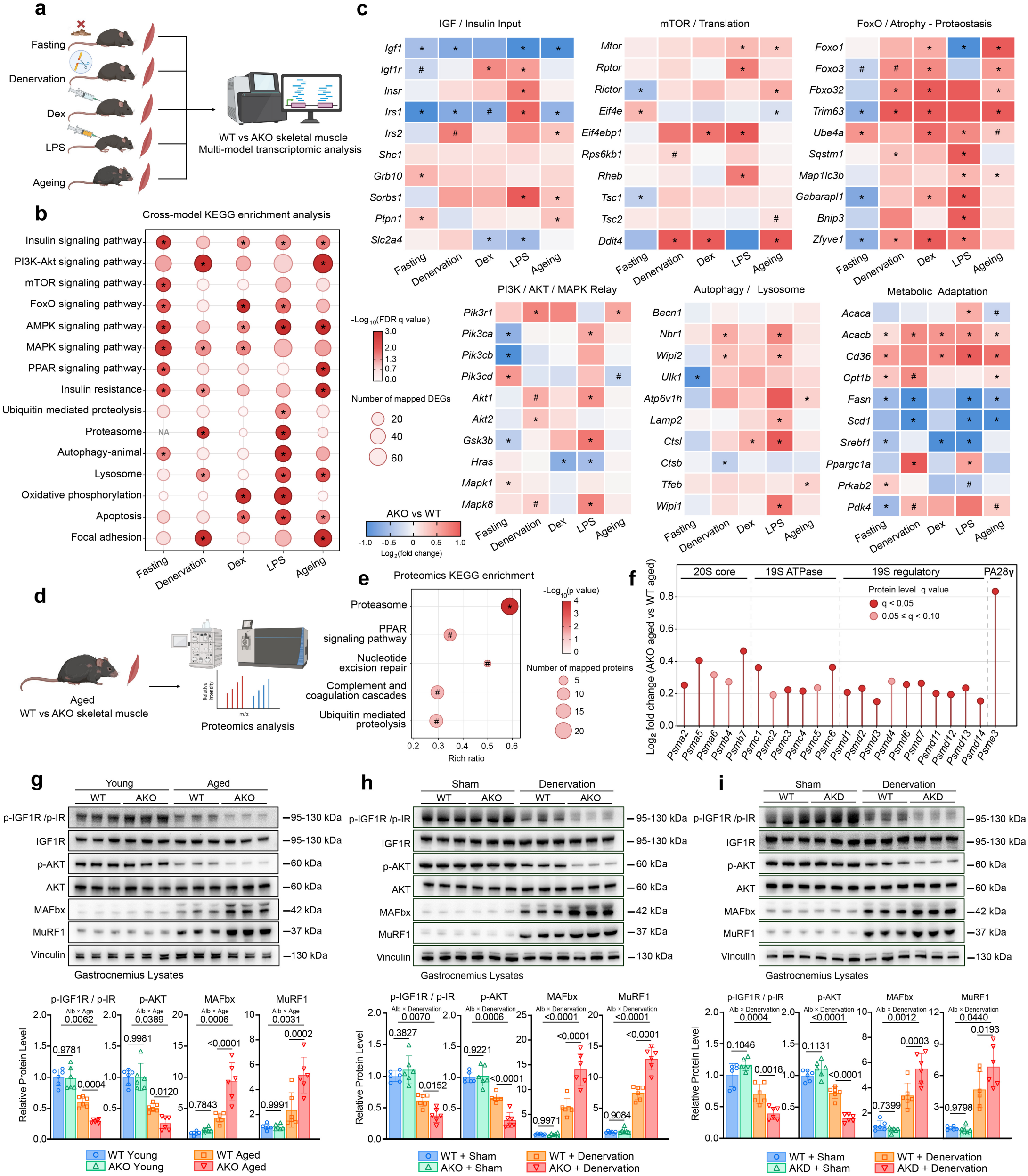
Cross-model transcriptomics and protein-level analyses implicate IGF/insulin-related signalling and proteostasis. (a) RNA sequencing of gastrocnemius (GA) muscle from male wild-type (WT; *Alb*^+/+^) and constitutive albumin-knockout (AKO; *Alb*^−/−^) mice across fasting, denervation, dexamethasone (Dex), lipopolysaccharide (LPS) and ageing. (b) Cross-model Kyoto Encyclopedia of Genes and Genomes (KEGG) over-representation of 15 prespecified pathways using combined upregulated and downregulated differentially expressed genes (DEGs) with *q* < 0.10. Bubble size indicates the number of mapped DEGs, and colour indicates the negative base-10 logarithm of the pathway-level false discovery rate (FDR) *q* value. Asterisks indicate *q* < 0.05, hash symbols indicate 0.05 ≤ *q* < 0.10 and NA indicates that the pathway was not recovered for that model. (c) Heat map of log_2_ fold changes for AKO versus WT in a prespecified, hypothesis-informed panel of 60 genes grouped into IGF/insulin input, PI3K–AKT–MAPK relay, mTOR/translation, FoxO/atrophy–proteostasis, autophagy–lysosome and metabolic-adaptation modules. The display scale was capped at −1 and +1; asterisks indicate *q* < 0.05 and hash symbols indicate 0.05 ≤ *q* < 0.10. (d) Quantitative proteomics of GA muscle from 80-week-old male WT and AKO mice. (e) Top five KEGG pathways ranked by nominal *P* value after excluding disease-annotation categories. Bubble position indicates the rich ratio, size indicates the number of mapped proteins and colour indicates the negative base-10 logarithm of the nominal *P* value. Asterisks indicate FDR *q* < 0.05, and hash symbols indicate nominal *P* < 0.05 with *q* ≥ 0.05. (f) Log_2_ fold changes in 22 proteasome-associated proteins grouped by proteasome component; dark and light red indicate *q* < 0.05 and 0.05 ≤ *q* < 0.10, respectively. (g–i) Immunoblots and quantification of immunoreactivity for the phosphorylated forms of insulin-like growth factor 1 receptor and insulin receptor (p-IGF1R/p-IR), phosphorylated AKT (p-AKT), muscle atrophy F-box protein (MAFbx; also known as Atrogin-1) and muscle RING-finger protein 1 (MuRF1) in young and aged WT and AKO mice (g), sham-operated and denervated WT and AKO mice (h), and WT and adult-onset albumin knockdown (AKD) mice (i). p-IGF1R/p-IR and p-AKT were normalised to total IGF1R and total AKT; MAFbx and MuRF1 were normalised to Vinculin. For RNA sequencing, *n* = 6 per group for fasting, *n* = 4 per group for denervation, Dex and LPS, and *n* = 6 WT and *n* = 4 AKO for ageing. For proteomics, *n* = 6 WT and *n* = 4 AKO. Each omics sample represents one mouse. For (g–i), *n* = 6 samples per group; three representative samples are shown. Data are mean ±SD and were analysed by two-way ANOVA followed by Šídák’s multiple-comparisons test, with albumin status and age (g) or denervation (h, i) as factors. Exact interaction and multiplicity-adjusted *P* values are shown.

For analysis of the proteasome pathway, the 22 quantified proteins contributing to KEGG proteasome enrichment were extracted and grouped according to proteasome complex assignment into the 20S core, 19S ATPase, 19S regulatory particle and PA28γ. Protein abundance changes are presented as log_2_(AKO-aged/WT-aged), with protein-level multiple-testing-adjusted *q* values obtained from the Dr.Tom analysis workflow.

### 2.37 Statistical analysis

Quantitative data are presented as mean ±s.d. unless otherwise indicated. Statistical analyses were performed using GraphPad Prism 9.5.0. For comparisons between two independent groups, two-tailed Welch’s *t*-test was used. Comparisons among three or more groups involving a single experimental factor were performed using one-way ANOVA followed by Tukey’s multiple-comparisons test, except for concentration-response and time-course experiments involving prespecified comparisons against a common control, for which Dunnett’s multiple-comparisons test was used. Serum albumin concentration datasets were analysed according to the number of groups: two-group comparisons used two-tailed Welch’s *t*-test, whereas comparisons among three or four groups used one-way ANOVA followed by Tukey’s multiple-comparisons test. Experiments involving two experimental factors were analysed by ordinary two-way ANOVA followed by Šídák’s multiple-comparisons test unless otherwise specified. For denervation experiments in which muscle wet weights from sham-operated and denervated limbs of the same mouse were analysed together, repeated-measures two-way ANOVA followed by Šídák’s multiple-comparisons test was used, with limbs paired within mice. Mean myofibre CSA and other outcomes in denervation experiments involving two experimental factors were analysed by ordinary two-way ANOVA followed by Šídák’s multiple-comparisons test. For paired measurements of assay-defined free and total IGF-1 in culture supernatants, repeated-measures two-way ANOVA followed by Šídák’s multiple-comparisons test was used, with free and total measurements paired within independent experiments; the free-to-total IGF-1 ratio was analysed by two-tailed Welch’s *t*-test. PAS tubular-injury scores were analysed using the Kruskal–Wallis test followed by Dunn’s multiple-comparisons test. Unless otherwise indicated, *P* < 0.05 was considered statistically significant.

For animal studies, each mouse constituted one biological replicate. For cell-culture experiments, *n* denotes the number of independent experiments rather than individual wells, fields or cells. Where multiple microscopic fields or individual myotubes were analysed within an experiment, these measurements were averaged to generate a single experiment-level value for statistical analysis. Human primary skeletal muscle cell experiments similarly used independent experiments as the unit of replication. Exact sample sizes and statistical tests are indicated in the corresponding figure legends. Multiple-testing-adjusted *q* values used for transcriptomic and proteomic analyses were defined as described in the respective omics-analysis sections. AI was used to assist manuscript drafting and revision, including language editing, structural refinement and critical review of the text. The authors reviewed and verified all AI-assisted content and take full responsibility for the final manuscript.

### 2.38 Data availability

The RNA-sequencing data generated in this study have been deposited in the NCBI Gene Expression Omnibus under accession GSE345636. The mass spectrometry proteomics data have been deposited in the ProteomeXchange Consortium via the PRIDE partner repository under accession PXD083401.

## 3. Results

### 3.1 Albumin deficiency increases skeletal muscle vulnerability during ageing and catabolic stress

To assess whether albumin deficiency modifies age-associated skeletal muscle phenotypes, we compared 16- and 80-week-old male wild-type (WT; *Alb*⁺/⁺) and constitutive albumin-knockout (AKO; *Alb*⁻/⁻) mice (Fig. 1a). Serum albumin was undetectable by immunoblot in AKO mice. Body weight did not differ significantly between genotypes within either age group, and tibial length did not differ significantly across the four groups (Fig. S1a). At 16 weeks, genotypes did not differ significantly in the mass of the examined hindlimb muscles, gastrocnemius myofibre cross-sectional area (CSA) or grip strength. At 80 weeks, however, AKO mice had lower tibialis anterior (TA), gastrocnemius (GA), quadriceps and extensor digitorum longus (EDL) mass, smaller mean gastrocnemius myofibre CSA and lower maximum and mean grip strength than WT mice, with significant genotype-by-age interactions across these endpoints (Fig. 1b–d). The soleus was comparatively less affected.

Five days after unilateral sciatic denervation, AKO mice showed greater losses of TA, GA and EDL mass and mean gastrocnemius myofibre CSA than WT mice, accompanied by a further shift towards smaller fibres and significant genotype-by-denervation interactions for muscle mass and mean CSA (Fig. 1e–g). After denervation, mean CSA was lower in AKO than in WT mice for type IIa and IIb myofibres, with no significant genotype difference for type I myofibres (Fig. S1e).

To distinguish adult-onset albumin knockdown (AKD) from lifelong deficiency, we administered AAV2/8-iCre intravenously to *Alb*^fl/fl^ mice at 6–8 weeks of age, markedly reducing circulating albumin (Fig. 1e and Fig. S1c). AKD mice showed similar sham-side muscle mass but greater denervation-induced loss of mass across multiple hindlimb muscles and greater myofibre atrophy, with significant albumin-depletion-by-denervation interactions (Fig. 1h,i and Fig. S1d). Recapitulation of the phenotype after adult-onset albumin depletion argues against developmental adaptation as its sole explanation.

Dexamethasone (Dex)-treated constitutive AKO and adult-onset AKD mice showed lower grip strength, hindlimb muscle mass and myofibre CSA than Dex-treated WT controls (Fig. S2a–j). Fasted and lipopolysaccharide (LPS)-treated AKO mice showed similar deficits relative to their corresponding WT controls (Fig. S3a–j). The principal findings were reproduced in female mice subjected to denervation or Dex (Fig. S4a–i). Across models, differences in body weight or tibial length were insufficient to explain the muscle phenotypes.

### 3.2 Cross-model transcriptomics and protein-level analyses implicate IGF/insulin-related signalling and proteostasis

We performed RNA sequencing of gastrocnemius muscle from WT and AKO mice across fasting, denervation, Dex, LPS and ageing to identify programmes associated with albumin-deficient muscle vulnerability (Fig. 2a). Each comparison revealed extensive, model-specific transcriptional changes (Fig. S5a–e). Direction-agnostic Kyoto Encyclopedia of Genes and Genomes (KEGG) over-representation analysis of the combined up- and downregulated differentially expressed genes from each comparison revealed recurrent enrichment of prespecified pathways spanning IGF/insulin-related signalling, PI3K–AKT and mTOR signalling, FoxO signalling, ubiquitin–proteasome and autophagy–lysosome systems, and metabolic adaptation (Fig. 2b).

We visualized a prespecified, hypothesis-informed panel of 60 genes across six functional modules. Although individual-gene responses varied among models, recurrent changes in growth-factor input, anabolic–catabolic regulation, proteostasis and metabolic adaptation suggested functional convergence without a uniform transcriptional signature (Fig. 2c).

Given the established role of IGF/insulin–AKT signalling in restraining FoxO-dependent ubiquitin–proteasome proteolytic programmes in skeletal muscle[18–20], we next asked whether the transcriptomic convergence was accompanied by protein-level proteostasis remodelling in aged muscle. Unbiased proteomic profiling of muscle from 80-week-old WT and AKO mice identified the proteasome as the most strongly enriched pathway and the only one among the five highest-ranking KEGG categories after excluding disease annotations that remained significant after multiple-testing correction; PPAR signalling and ubiquitin-mediated proteolysis showed nominal enrichment (Fig. 2d,e and Fig. S5f). Proteasome enrichment reflected coordinated increases in 22 components spanning the 20S core, 19S ATPase and regulatory particles, and PA28γ, providing independent protein-level support for proteostasis remodelling in albumin-deficient muscle (Fig. 2f).

We next tested whether this omics convergence was reflected biochemically in IGF/insulin receptor-associated AKT signalling and atrophy-related protein outputs. In aged AKO muscle, immunoreactivity for the phosphorylated forms of insulin-like growth factor 1 receptor and insulin receptor (p-IGF1R/p-IR) and phosphorylated AKT (p-AKT), normalised to total IGF1R and total AKT, respectively, were lower than in aged WT muscle, whereas the atrophy-associated E3 ubiquitin ligases muscle atrophy F-box protein (MAFbx; also known as Atrogin-1) and muscle RING-finger protein 1 (MuRF1) were higher[21], with significant genotype-by-age interactions for all four readouts (Fig. 2g). The same pattern recurred after denervation in both constitutive AKO and adult-onset AKD mice, with significant interactions between albumin status and denervation for all four readouts (Fig. 2h,i).

Reductions in p-IGF1R/p-IR and p-AKT were likewise reproduced in Dex-treated AKO and AKD mice, fasted and LPS-treated AKO mice, and female denervation and Dex cohorts; MAFbx and MuRF1 were increased in the models in which they were assessed (Fig. S6a–f). Together, these findings implicate IGF/insulin-related signalling and proteostasis in albumin-deficient muscle and support mechanistic testing of this axis.

### 3.3 Albumin repletion rescues the muscle-wasting phenotype of albumin-deficient mice

To test whether albumin repletion could rescue the muscle-wasting phenotype of albumin-deficient mice, we administered recombinant mouse serum albumin (rMSA) to AKO mice before and after denervation (Fig. 3a). Serum immunoblotting at the endpoint confirmed circulating albumin repletion. rMSA rescued denervation-induced losses of TA, GA and EDL mass and gastrocnemius myofibre CSA in AKO mice (Fig. 3b,c and Fig. S7a–c). This phenotypic rescue was accompanied by restoration of p-IGF1R/p-IR and p-AKT and reductions in MAFbx and MuRF1 (Fig. 3d).

**Fig. 3.**
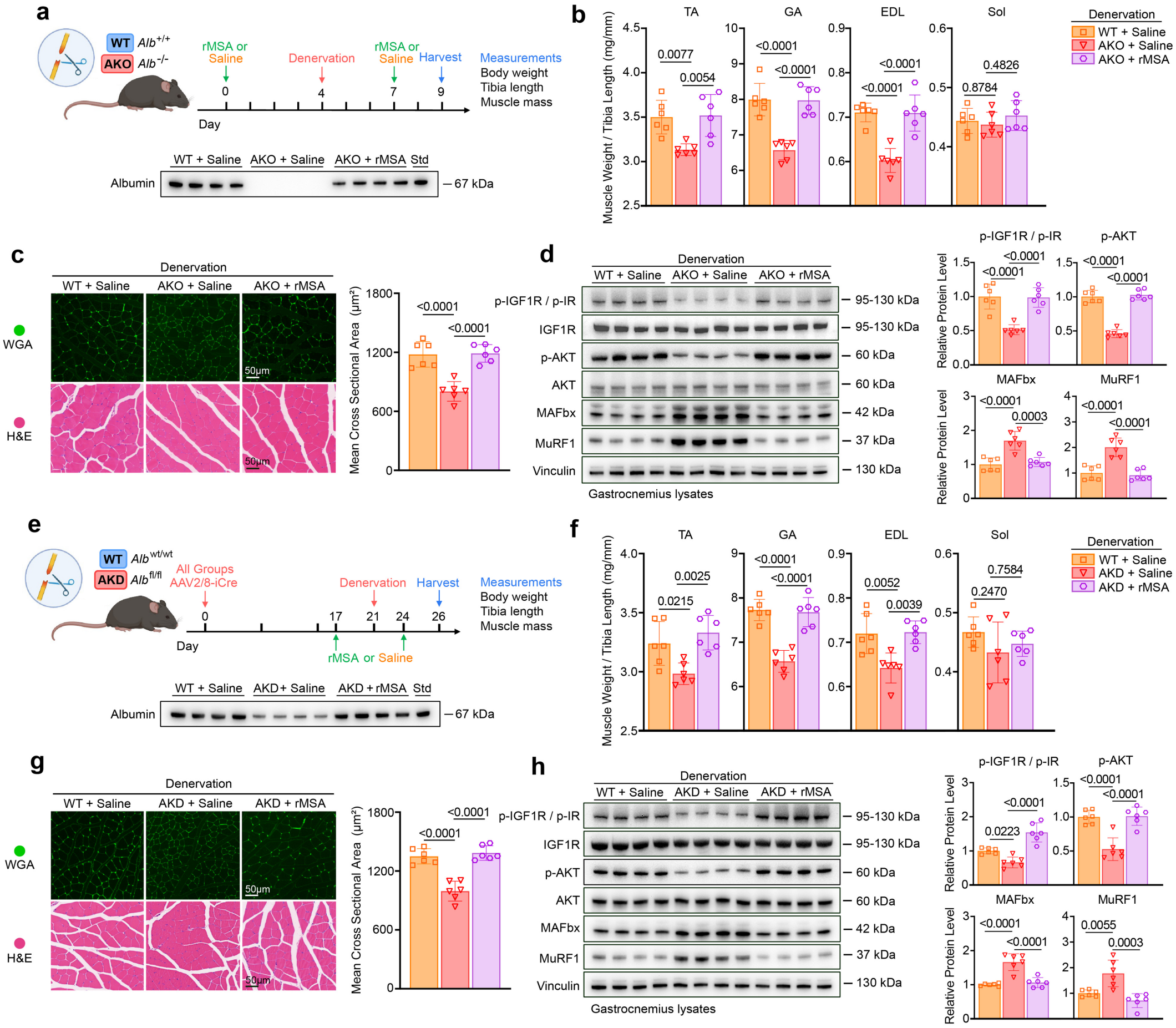
Albumin repletion rescues denervation-induced muscle wasting in albumin-deficient mice. (a–d) Experimental design and serum albumin immunoblot (a), denervated tibialis anterior (TA), gastrocnemius (GA), extensor digitorum longus (EDL) and soleus (Sol) weights normalised to tibial length (b), wheat germ agglutinin (WGA)- and haematoxylin and eosin (H&E)-stained GA sections and mean myofibre cross-sectional area (CSA) (c), and immunoblots and quantification of immunoreactivity for the phosphorylated forms of insulin-like growth factor 1 receptor and insulin receptor (p-IGF1R/p-IR), phosphorylated AKT (p-AKT), muscle atrophy F-box protein (MAFbx; also known as Atrogin-1) and muscle RING-finger protein 1 (MuRF1) (d) in male wild-type (WT; *Alb*^+/+^) and constitutive albumin-knockout (AKO; *Alb*^−/−^) mice receiving saline and AKO mice receiving recombinant mouse serum albumin (rMSA). (e–h) Corresponding analyses in WT (*Alb*^wt/wt^) and AAV2/8-iCre-induced adult-onset albumin knockdown (AKD; *Alb*^fl/fl^) mice receiving saline and in AKD mice receiving rMSA. All mice received AAV2/8-iCre. Tissues were collected 5 days after unilateral sciatic denervation. rMSA was administered intravenously at 1.5 g kg⁻¹ per injection. p-IGF1R/p-IR and p-AKT were normalised to total IGF1R and total AKT, respectively; MAFbx and MuRF1 were normalised to Vinculin. Mice were 9–13 weeks old. Data are mean ±SD; each point represents one biologically independent mouse. For (b–d, f–h), *n* = 6 mice per group; four representative samples per group are shown in each immunoblot. Data were analysed by one-way ANOVA followed by Tukey’s multiple-comparisons test. Exact multiplicity-adjusted *P* values are shown. Scale bars, 50 μm. The Std lane contains a 30 mg ml^−1^ rMSA standard.

In adult-onset AKD mice, rMSA restored circulating albumin and rescued denervation-induced loss of mass across multiple hindlimb muscles and myofibre CSA (Fig. 3e–g and Fig. S7d–f). Albumin repletion increased p-IGF1R/p-IR and p-AKT and reduced MAFbx and MuRF1 abundance (Fig. 3h). In Dex-treated AKO mice, rMSA improved grip strength, mass across multiple hindlimb muscles and myofibre CSA, increased p-IGF1R/p-IR and p-AKT, and reduced MAFbx and MuRF1, without explanatory differences in body weight or tibial length (Fig. S8a–f). Together, these rescue experiments identify ongoing albumin deficiency as a reversible contributor to muscle-wasting susceptibility.

### 3.4 Elevating circulating albumin attenuates skeletal muscle wasting during ageing and catabolic stress

To test whether elevating circulating albumin could protect against muscle wasting, we administered rMSA to albumin-replete WT mice. In the denervation model, rMSA given before and after surgery increased circulating albumin, attenuated losses of TA, GA and EDL mass and preserved GA myofibre CSA. These effects were accompanied by higher p-IGF1R/p-IR and p-AKT and lower MAFbx and MuRF1 abundance (Fig. 4a–d and Fig. S9a,b). After denervation, rMSA preserved type IIa and type IIb myofibre CSA, whereas no significant protection was detected in type I fibres (Fig. S9h).

**Fig. 4.**
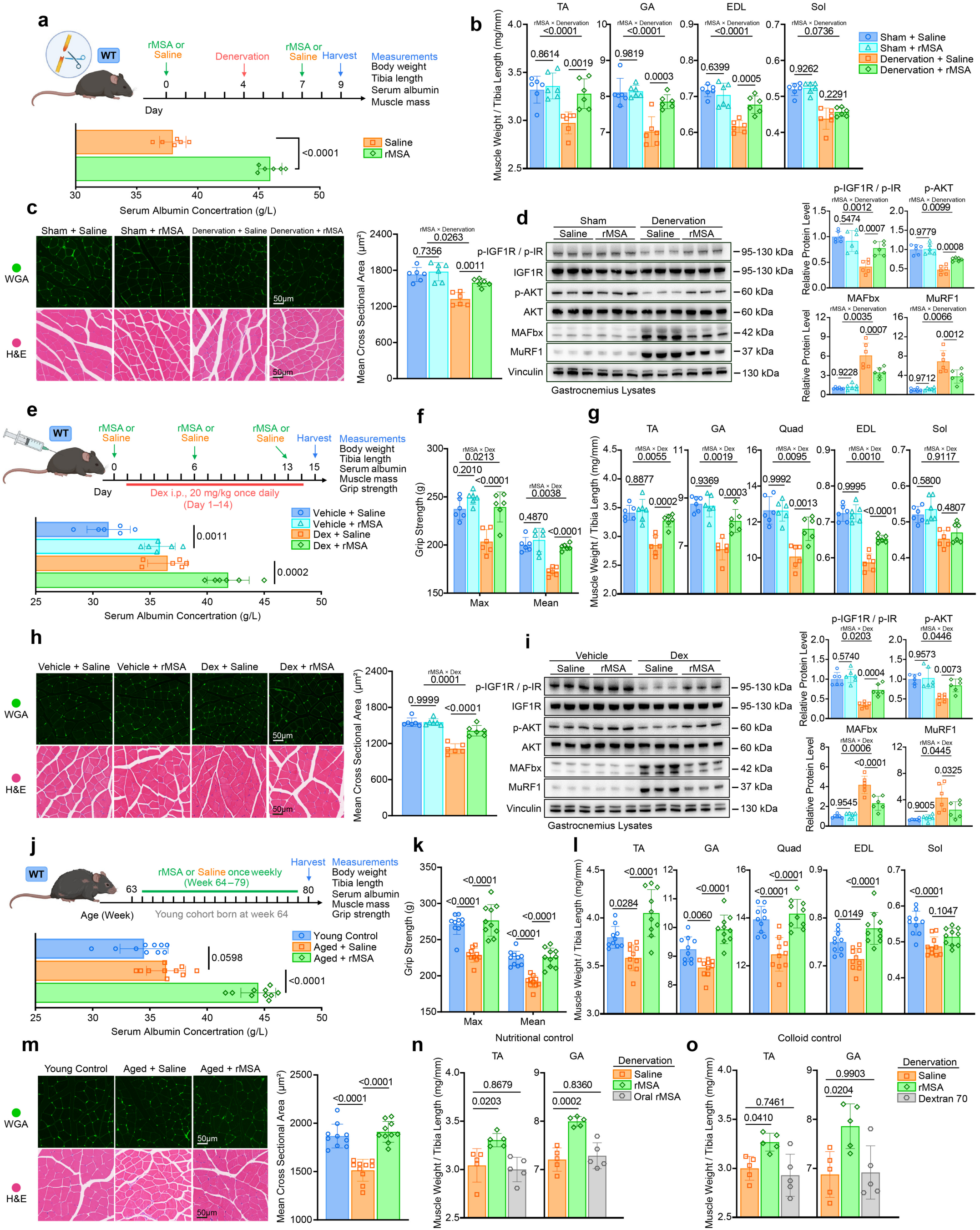
Elevating circulating albumin attenuates skeletal muscle wasting during ageing and catabolic stress. (a–d) Experimental design and endpoint serum albumin concentration (a), sham-operated and denervated tibialis anterior (TA), gastrocnemius (GA), extensor digitorum longus (EDL) and soleus (Sol) weights normalised to tibial length (b), GA wheat germ agglutinin (WGA) and haematoxylin and eosin (H&E) staining and mean myofibre cross-sectional area (CSA) (c), and immunoblots and quantification of immunoreactivity for the phosphorylated forms of insulin-like growth factor 1 receptor and insulin receptor (p-IGF1R/p-IR), phosphorylated AKT (p-AKT), muscle atrophy F-box protein (MAFbx; also known as Atrogin-1) and muscle RING-finger protein 1 (MuRF1) (d) in wild-type (WT; *Alb*^+/+^) mice receiving intravenous saline or recombinant mouse serum albumin (rMSA). (e–i) Corresponding design and analyses in vehicle- or dexamethasone (Dex; 20 mg kg^−1^ daily for 14 days)-treated WT mice receiving saline or rMSA, including serum albumin (e), four-limb grip strength (f), normalised muscle weights (g), GA histology and mean CSA (h), and immunoblot analyses (i). (j–m) Experimental design and serum albumin (j), grip strength (k), normalised muscle weights (l), and GA histology and mean CSA (m) in untreated 16-week-old controls and 80-week-old mice receiving saline or weekly rMSA from 64 to 79 weeks of age. (n, o) Denervated TA and GA weights normalised to tibial length in mice receiving saline, intravenous rMSA or oral rMSA as a nutritional control (n), or saline, rMSA or Dextran 70 as a colloid control (o). p-IGF1R/p-IR and p-AKT were normalised to total IGF1R and total AKT; MAFbx and MuRF1 were normalised to Vinculin. Unless stated otherwise, mice were male and 9–13 weeks old. Data are mean ±SD; each point represents one biologically independent mouse. For (a–i), *n* = 6 mice per group, with three representative samples per group shown in (d, i); for (j–m), *n* = 10 per group; and for (n, o), *n* = 5 per group. Serum albumin in (a) was analysed by two-tailed Welch’s *t*-test; muscle weights in (b) by repeated-measures two-way ANOVA with limbs paired within mice; (c, d, f–i) by two-way ANOVA; and (e, j–o) by one-way ANOVA. Two-way ANOVAs were followed by Šídák’s multiple-comparisons test and one-way ANOVAs by Tukey’s test. Exact *P* values, interaction *P* values and multiplicity-adjusted *P* values are shown. Scale bars, 50 μm.

In Dex-treated WT mice, rMSA increased endpoint circulating albumin, improved grip strength, preserved mass in multiple hindlimb muscles and preserved GA myofibre CSA. These effects were accompanied by higher p-IGF1R/p-IR and p-AKT and lower MAFbx and MuRF1 abundance. Significant rMSA-by-Dex interactions for these muscle outcomes and immunoblot readouts, together with the limited effects on muscle endpoints under vehicle conditions, indicated that protection was most evident during Dex challenge (Fig. 4e–i and Fig. S9c,d).

Weekly rMSA administration from 64 to 79 weeks of age increased circulating albumin and mitigated age-associated reductions in grip strength, mass across multiple hindlimb muscles and GA myofibre CSA, accompanied by higher p-IGF1R/p-IR and p-AKT and lower MAFbx and MuRF1 abundance (Fig. 4j–m and Fig. S9e–g).

To assess nutritional or colloid explanations, we compared intravenous rMSA with oral rMSA and Dextran 70 controls. Oral rMSA, despite a 1.5-fold higher dose, neither increased circulating albumin nor reproduced muscle protection. Concentration-, volume- and mass-matched Dextran 70 likewise failed to reproduce the muscle protection conferred by intravenous rMSA (Fig. 4n,o and Fig. S10a–g). These controls argue against simple nutritional or generic colloid effects as sufficient explanations for rMSA-mediated protection.

In a separate cohort, rMSA given on days 1 and 4 after denervation also attenuated losses of TA, GA and EDL mass and GA myofibre CSA, with similar changes in the immunoblot readouts (Fig. S11a–e). Similar protection and preservation of p-IGF1R/p-IR and p-AKT were observed during fasting and LPS challenge and in female denervation and Dex cohorts (Figs. S12a–f, S13a–f, S14a–e and S15a–f).

### 3.5 Albumin potentiates IGF-1 signalling, and muscle IGF1R is required for albumin-dependent muscle protection

To assess albumin responses in the absence of systemic inputs, we treated serum-starved, differentiated C2C12 myotubes with rMSA. rMSA increased mean myotube diameter relative to control (Fig. 5a). It also increased p-IGF1R/p-IR, p-AKT and MyHC abundance (Fig. 5b), together with phosphorylation of ERK1/2, mTOR, 4E-BP1 and S6K1 (Fig. S16a). Increased puromycin incorporation indicated higher de novo protein synthesis (Fig. S16b). The p-IGF1R/p-IR and p-AKT responses varied with rMSA concentration and treatment duration (Fig. S16c,d).

**Fig. 5.**
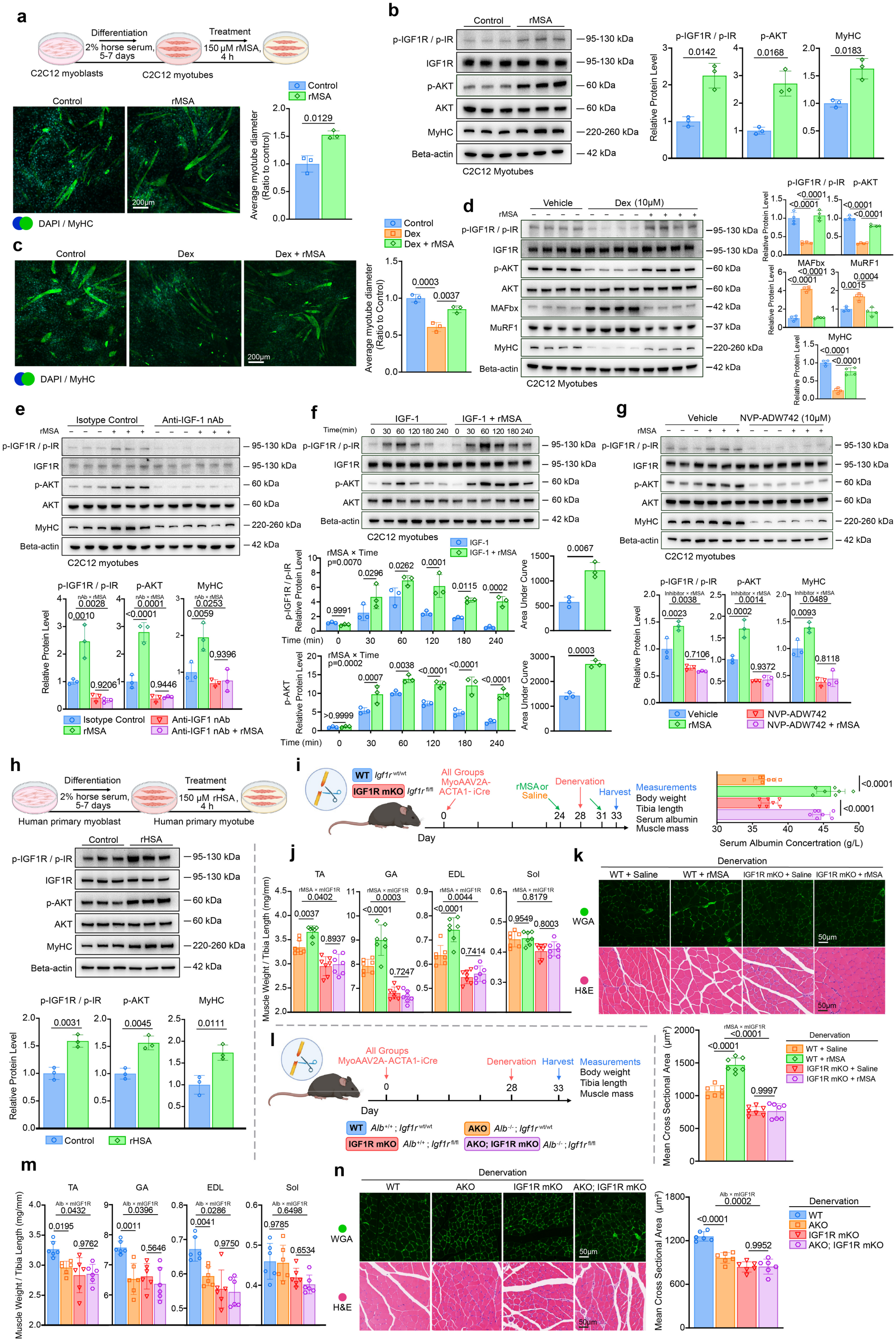
Albumin potentiates IGF-1 signalling, and muscle IGF1R is required for albumin-dependent protection. (a) Experimental design, representative myosin heavy chain (MyHC) and 4′,6-diamidino-2-phenylindole (DAPI) staining, and mean myotube diameter relative to control in serum-starved C2C12 myotubes treated with recombinant mouse serum albumin (rMSA; 150 μM, 4 h). (b) Immunoblots and quantification of immunoreactivity for the phosphorylated forms of insulin-like growth factor 1 receptor and insulin receptor (p-IGF1R/p-IR), phosphorylated AKT (p-AKT) and MyHC after rMSA. (c, d) MyHC/DAPI staining and mean myotube diameter relative to control (c) and immunoblot analyses of p-IGF1R/p-IR, p-AKT, muscle atrophy F-box protein (MAFbx; also known as Atrogin-1), muscle RING-finger protein 1 (MuRF1) and MyHC (d) in control, dexamethasone (Dex; 10 μM) and Dex plus rMSA conditions. Dex was applied for 24 h, with rMSA added during the final 4 h where indicated. (e) p-IGF1R/p-IR, p-AKT and MyHC after selective IGF-1 neutralization with an anti-IGF-1 monoclonal antibody (clone 126002), with or without rMSA. (f) p-IGF1R/p-IR and p-AKT at 0, 30, 60, 120, 180 and 240 min after IGF-1 stimulation (50 ng ml^−1^) with or without rMSA and corresponding areas under the signalling curves. (g) p-IGF1R/p-IR, p-AKT and MyHC after IGF1R inhibition with NVP-ADW742 (10 μM), with or without rMSA. (h) Experimental design and immunoblot analyses in serum-starved human primary skeletal myotubes treated with recombinant human serum albumin (rHSA; 150 μM, 4 h). (i–k) Experimental design and endpoint serum albumin concentration (i), denervated tibialis anterior (TA), gastrocnemius (GA), extensor digitorum longus (EDL) and soleus (Sol) weights normalised to tibial length (j), and GA histology and mean myofibre cross-sectional area (CSA) (k) in wild-type (WT; *Igf1r*^wt/wt^) and skeletal muscle-specific IGF1R-knockout (IGF1R mKO; *Igf1r*^fl/fl^) mice receiving saline or rMSA. All mice received MyoAAV2A-ACTA1-iCre before denervation. (l–n) Corresponding design (l), denervated muscle weights (m) and GA histology and mean CSA (n) in WT (*Alb*^+/+^ *Igf1r*^wt/wt^), constitutive albumin-knockout (AKO; *Alb*^−/−^ *Igf1r*^wt/wt^), IGF1R mKO (*Alb*^+/+^ *Igf1r*^fl/fl^) and combined AKO;IGF1R mKO (*Alb*^−/−^ *Igf1r*^fl/fl^) mice. All mice received MyoAAV2A-ACTA1-iCre before denervation. For cell experiments, p-IGF1R/p-IR and p-AKT were normalised to total IGF1R and total AKT, respectively; MAFbx, MuRF1 and MyHC were normalised to beta-actin. Each point represents one independent culture experiment; imaging data are experiment-level means across analysed fields and myotubes. For (a–c, e–h), *n* = 3 independent experiments; for (d), *n* = 4 independent experiments. Data in (a, b, h) were analysed by two-tailed Welch’s *t*-test; (c, d) by one-way ANOVA followed by Tukey’s multiple-comparisons test; (e, g) by two-way ANOVA followed by Šídák’s test; and (f) by two-way ANOVA followed by Šídák’s test, with areas under the curve analysed by two-tailed Welch’s *t*-test. For animal experiments, mice were male and 6–8 weeks old at MyoAAV2A-ACTA1-iCre administration. Data are mean ±SD; each point represents one biologically independent mouse. For (i–k), *n* = 7 mice per group; for (m, n), *n* = 6 per group. Serum albumin concentration in (i) was analysed by one-way ANOVA followed by Tukey’s multiple-comparisons test. Data in (j, k) were analysed by two-way ANOVA followed by Šídák’s test, with rMSA treatment and muscle IGF1R status as factors; (m, n) were analysed similarly with albumin and muscle IGF1R status as factors. Exact *P* values, interaction *P* values and multiplicity-adjusted *P* values are shown, as applicable. Scale bars, 200 μm (a, c) and 50 μm (k, n).

**Fig. 6.**
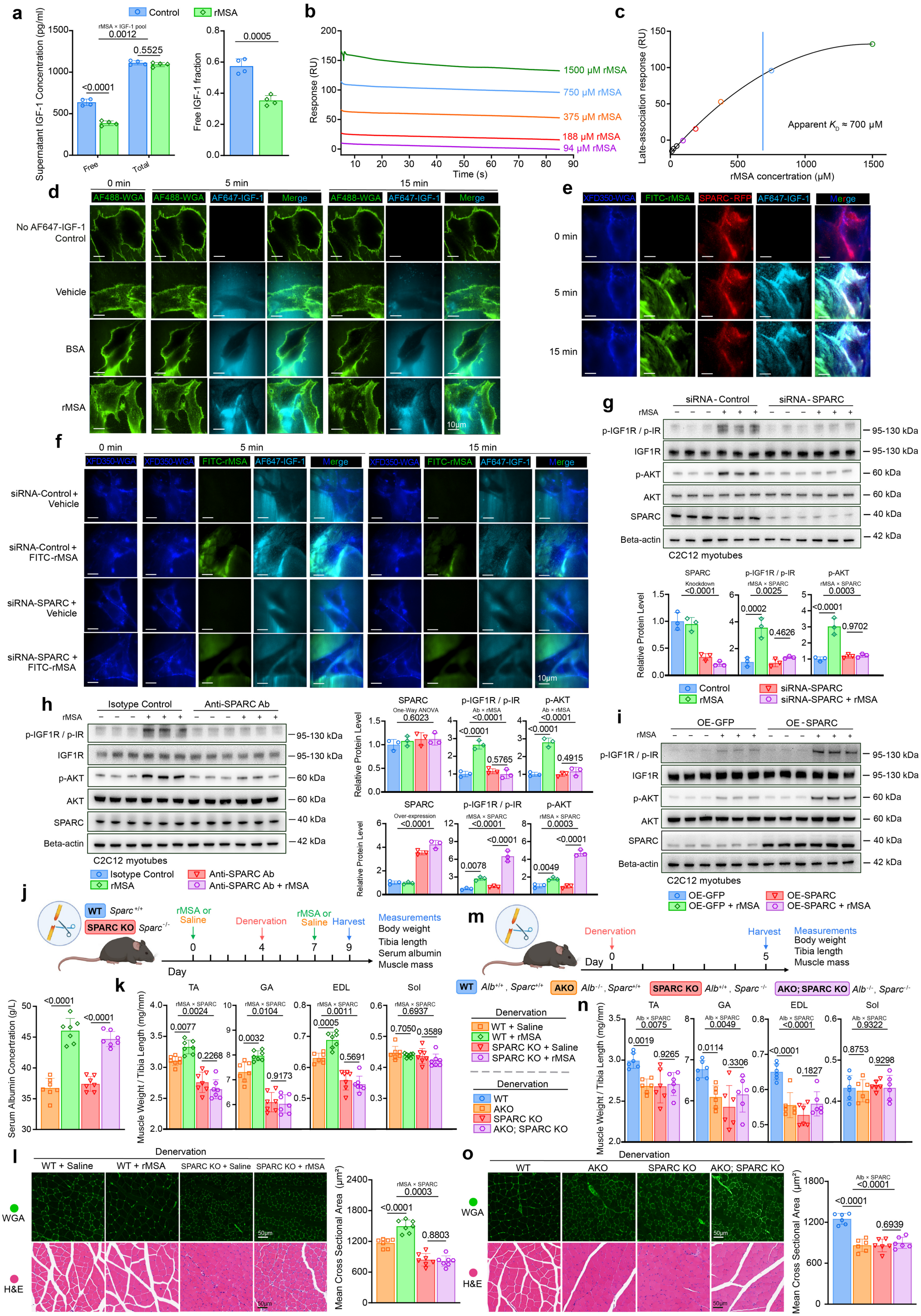
SPARC enables albumin-dependent membrane-proximal IGF-1 presentation and muscle protection. (a) Total and assay-defined free insulin-like growth factor 1 (IGF-1) concentrations and the assay-defined free-to-total IGF-1 ratio in culture supernatants from serum-starved C2C12 myotubes treated with vehicle or recombinant mouse serum albumin (rMSA). (b, c) Surface plasmon resonance (SPR) sensorgrams for the interaction between rMSA and immobilized IGF-1 at the indicated rMSA concentrations (b) and concentration-response fitting yielding an apparent *K*_D_ of approximately 700 μM (c). The blue vertical line in (c) indicates the fitted apparent *K*_D_. (d) Representative total internal reflection fluorescence (TIRF) images of Alexa Fluor 647-labelled IGF-1 (AF647–IGF-1) near the surface of undifferentiated C2C12 cells treated with vehicle, bovine serum albumin (BSA) or rMSA, with a no-AF647–IGF-1 control. Plasma membranes were labelled with AF488–WGA. (e) Representative multicolour TIRF images at 0, 5 and 15 min showing XFD350-labelled wheat germ agglutinin (WGA), FITC-labelled rMSA, exogenous SPARC–RFP and AF647–IGF-1. (f) Representative TIRF images of control small interfering RNA (siRNA)- or SPARC siRNA-transfected C2C12 cells treated with vehicle or FITC–rMSA. XFD350–WGA is shown at 0 min, with XFD350–WGA, FITC–rMSA, AF647–IGF-1 and merged images shown at 5 and 15 min. (g–i) Immunoblots and quantification of immunoreactivity for the phosphorylated forms of insulin-like growth factor 1 receptor and insulin receptor (p-IGF1R/p-IR), phosphorylated AKT (p-AKT) and secreted protein acidic and rich in cysteine (SPARC) in C2C12 myotubes after SPARC knockdown (g), extracellular SPARC blockade with anti-SPARC antibody (h) or SPARC overexpression (i), with or without rMSA. (j–l) Experimental design and endpoint serum albumin concentration (j), denervated tibialis anterior (TA), gastrocnemius (GA), extensor digitorum longus (EDL) and soleus (Sol) wet weights normalised to tibial length (k), and representative WGA- and haematoxylin and eosin (H&E)-stained GA sections and mean myofibre cross-sectional area (CSA) (l) in wild-type (WT, *Sparc*^+/+^) and global SPARC-knockout (SPARC KO, *Sparc*^−/−^) mice receiving saline or rMSA. (m–o) Experimental design (m), denervated muscle weights normalised to tibial length (n), and representative GA histology and mean myofibre CSA (o) in WT, constitutive albumin-knockout (AKO, *Alb*^−/−^ *Sparc*^+/+^), SPARC KO (*Alb*^+/+^ *Sparc*^−/−^) and combined AKO;SPARC KO (*Alb*^−/−^ *Sparc*^−/−^) mice. For immunoblot analyses, p-IGF1R/p-IR and p-AKT were normalised to total IGF1R and total AKT, respectively, and SPARC to beta-actin. Data are mean ±SD; each point represents one independent experiment or biologically independent mouse, as applicable. For (a), *n* = 4 independent experiments per condition; for (g–i), *n* = 3 independent experiments per condition; for (j–l), *n* = 7 mice per group; and for (m–o), *n* = 6 mice per group. Images in (d–f) are representative of at least three independent experiments. Assay-defined free IGF-1 and total IGF-1 concentrations in (a) were analysed by repeated-measures two-way ANOVA followed by Šídák’s multiple-comparisons test, with assay-defined free IGF-1 and total IGF-1 measurements paired within independent experiments; the assay-defined free-to-total IGF-1 ratio was analysed by two-tailed Welch’s *t*-test; SPARC abundance in (g–i) was analysed by one-way ANOVA followed by Tukey’s multiple-comparisons test; p-IGF1R/p-IR and p-AKT were analysed by ordinary two-way ANOVA followed by Šídák’s test. Endpoint serum albumin concentration in (j) was analysed by one-way ANOVA followed by Tukey’s multiple-comparisons test. Normalised muscle wet weights in (k) and mean myofibre CSA in (l) were analysed by ordinary two-way ANOVA followed by Šídák’s test, with rMSA treatment and SPARC status as factors; quantitative data in (n, o) were analysed similarly, with albumin status and SPARC status as factors. Exact *P* values, interaction *P* values and multiplicity-adjusted *P* values are shown, as applicable. Scale bars, 10 μm (d–f) and 50 μm (l, o).

When added during the final 4 h of a 24-h Dex challenge, rMSA attenuated the reduction in myotube diameter, increased p-IGF1R/p-IR, p-AKT and inhibitory FoxO1/3a phosphorylation, preserved MyHC and reduced MAFbx and MuRF1 abundance (Fig. 5c,d and Fig. S16e). Similar effects were observed in TNF-alpha-treated myotubes (Fig. S16f,g).

Given the established role of IGF-1–AKT–mTOR signalling in skeletal muscle growth and resistance to atrophy[22,23], we tested whether these rMSA responses required IGF-1. Selective IGF-1 neutralisation prevented rMSA-induced increases in p-IGF1R/p-IR, p-AKT and MyHC in C2C12 myotubes (Fig. 5e). With exogenous IGF-1, rMSA increased both phosphorylation readouts, which remained higher at later time points, and increased both areas under the curve (Fig. 5f). IGF1R inhibition with NVP-ADW742 prevented rMSA-induced increases in p-AKT and MyHC (Fig. 5g). The signalling response to rMSA persisted during PTP1B inhibition, and the tested BSA preparation at the same concentration did not reproduce it (Fig. S17a,b). In human primary skeletal myotubes, rHSA increased p-IGF1R/p-IR, p-AKT and MyHC, as well as ERK1/2, 4E-BP1 and S6K1 phosphorylation (Fig. 5h and Fig. S18a). IGF ligand neutralisation or IGF1R inhibition attenuated the measured rHSA responses (Fig. S18b,c).

To establish the in vivo relevance of these findings, we next tested whether muscle IGF1R was required for rMSA-mediated protection. rMSA increased endpoint circulating albumin in both WT and muscle-specific IGF1R-knockout (IGF1R mKO) mice. After denervation, rMSA preserved TA, GA and EDL mass and mean GA myofibre CSA in WT mice. These effects were no longer detectable in IGF1R mKO mice, with significant rMSA-by-IGF1R interactions for those endpoints (Fig. 5i–k). The accompanying immunoblot responses were also lost in IGF1R mKO muscle (Fig. S19a–d). In the Dex cohort, rMSA improved grip strength, mass across multiple hindlimb muscles and mean GA myofibre CSA in WT mice, with corresponding changes in immunoblot readouts. These effects were no longer detectable in IGF1R mKO mice (Fig. S20a–g).

Complementary genetic-interaction experiments showed a non-additive relationship between albumin deficiency and muscle IGF1R loss. Adding albumin deficiency to IGF1R mKO did not detectably worsen losses of mass across multiple hindlimb muscles or reduce mean gastrocnemius myofibre CSA further, with significant albumin-by-IGF1R interactions for these endpoints (Fig. 5l–n). The same non-additive pattern was also apparent in fibre-size distribution and in p-IGF1R/p-IR, p-AKT, MAFbx and MuRF1 (Fig. S19f,g), consistent with pathway convergence between albumin availability and muscle IGF1R function. Together, the loss of rMSA protection after muscle IGF1R deletion, reinforced by the non-additive genetic interaction, establishes muscle IGF1R as a necessary functional node for the measured albumin-dependent skeletal muscle protection.

### 3.6 SPARC enables albumin-dependent membrane-proximal IGF-1 presentation and muscle protection

To examine how albumin affects IGF-1 availability, we measured IGF-1 in conditioned medium from serum-starved C2C12 myotubes. rMSA reduced assay-defined free IGF-1 and the assay-defined free-to-total IGF-1 ratio, with no detectable change in total IGF-1 (Fig. 6a). Assay-defined free IGF-1 declined after rMSA addition (Fig. S21b). Spike-recovery, serial-dilution and independent-kit analyses confirmed that the rMSA-dependent reduction in non-dissociated IGF-1 detection was reversed by acid dissociation (Fig. S21f–j). rMSA did not increase *Igf1* mRNA, and neither albumin deficiency nor rMSA administration significantly altered circulating assay-defined free IGF-1 or total IGF-1 (Fig. S21a,c,d). Surface plasmon resonance (SPR) revealed a concentration-dependent, reversible interaction between rMSA and immobilized IGF-1, with an apparent *K*_D_ of approximately 700 μM (Fig. 6b,c and Fig. S21e). Together, these findings support reversible partitioning of IGF-1 into a low-affinity albumin-associated pool rather than increased IGF-1 synthesis or bulk abundance.

We next examined whether albumin altered IGF-1 distribution near the cell surface. Because differentiated C2C12 myotubes were unsuitable for resolving membrane-proximal events by total internal reflection fluorescence (TIRF) microscopy, undifferentiated C2C12 cells were used as an imaging-compatible myogenic model. These cells retained rMSA-responsive p-IGF1R/p-IR and p-AKT, and Alexa Fluor 647-labelled IGF-1 (AF647–IGF-1) retained receptor-activating activity comparable to unlabelled IGF-1 (Fig. S22a,c). Representative live-cell TIRF imaging showed more prominent membrane-proximal AF647–IGF-1 enrichment with rMSA than with vehicle or BSA within 5–15 min (Fig. 6d). We next sought an extracellular organizer that could link the albumin-associated IGF-1 pool to the cell surface. Among reported albumin-binding proteins surveyed in prior literature[4] and public expression resources, secreted protein acidic and rich in cysteine (SPARC) emerged as the leading candidate based on evidence of C2C12 myotube expression and its established albumin-binding matricellular identity[24–26]. FITC–rMSA retained signalling activity comparable to unlabelled rMSA (Fig. S22b). Representative multicolour TIRF imaging of C2C12 cells expressing exogenous SPARC–RFP showed overlapping membrane-proximal distributions of FITC–rMSA and AF647–IGF-1 within SPARC-enriched regions over 5–15 min (Fig. 6e). After SPARC knockdown, the coordinated membrane-proximal pattern was less apparent, with weaker apparent rMSA-associated IGF-1 enrichment (Fig. 6f). Together, these spatial observations support SPARC-dependent organization of membrane-proximal albumin–IGF-1 co-enrichment.

To further characterise this membrane-proximal enrichment, we used sequential cold acid stripping and cell lysis to distinguish acid-strippable from acid-resistant cell-associated IGF-1. In the presence of exogenous IGF-1, rMSA increased acid-strippable IGF-1 in C2C12 myoblasts (Fig. S23a), and SPARC depletion attenuated this response in both myoblasts and differentiated myotubes (Fig. S23b–d). At 15 min with exogenous IGF-1, Dyngo-4a substantially reduced acid-resistant cell-associated IGF-1 signals, whereas rMSA-associated increases in acid-strippable IGF-1 remained evident (Fig. S23e,f). In parallel cultures analysed after 4 h, rMSA-associated increases in p-IGF1R/p-IR and p-AKT remained evident in the presence of Dyngo-4a (Fig. S23g,h).

SPARC knockdown prevented rMSA-induced increases in p-IGF1R/p-IR and p-AKT (Fig. 6g), whereas direct IGF-1-induced p-IGF1R/p-IR and p-AKT responses were preserved after SPARC depletion (Fig. S24e). Extracellular SPARC blockade with an anti-SPARC antibody likewise prevented these responses without altering total SPARC abundance, indicating that the extracellularly accessible SPARC pool was required (Fig. 6h). Conversely, SPARC overexpression potentiated rMSA-induced p-IGF1R/p-IR and p-AKT (Fig. 6i). Individual depletion of ITGB1, ITGB3 or ITGAV did not abolish rMSA-induced p-IGF1R/p-IR or p-AKT, arguing against any one of these integrins as an individually required mediator (Fig. S24a–c). SPARC knockdown likewise prevented rHSA-induced increases in p-IGF1R/p-IR and p-AKT in human primary skeletal myotubes, supporting SPARC dependence of the albumin response in human primary skeletal myotubes (Fig. S24d).

We next tested whether SPARC was required for rMSA-mediated protection in vivo using global SPARC-knockout (SPARC KO; *Sparc*^−/−^) mice. In the denervation model, rMSA increased circulating albumin in both genotypes and preserved TA, GA and EDL mass and mean GA myofibre CSA in WT mice. The muscle effects were not detected in SPARC KO mice, with significant rMSA-by-SPARC interactions for these endpoints (Fig. 6j–l). Concordantly, rMSA no longer enhanced p-IGF1R/p-IR and p-AKT or reduced MAFbx and MuRF1 in SPARC KO muscle, while sham-side muscle mass and body-size measures showed no explanatory differences (Fig. S25a–d). The requirement for SPARC extended to Dex-induced wasting, in which rMSA increased circulating albumin in both genotypes but preserved grip strength, mass across multiple hindlimb muscles, myofibre CSA and the same signalling–proteostasis outputs only in WT mice (Fig. S26a–g).

Complementary genetic-interaction experiments showed a non-additive relationship between albumin deficiency and SPARC loss. In SPARC-intact mice, albumin deficiency exacerbated denervation-induced loss of TA, GA and EDL mass and gastrocnemius myofibre CSA, whereas combined albumin and SPARC loss did not detectably worsen these outcomes relative to SPARC loss alone, with significant albumin-by-SPARC interactions across these endpoints (Fig. 6m–o). The same non-additive pattern was evident in p-IGF1R/p-IR, p-AKT, MAFbx and MuRF1, while sham-side muscle mass and body-size measures showed no explanatory differences (Fig. S25e–h), supporting pathway convergence between albumin availability and SPARC-dependent signalling. Together, the loss of rMSA protection in global SPARC-knockout mice and the non-additive genetic interaction support a requirement for SPARC in the measured albumin-dependent muscle protection.

### 3.7 Albumin supplementation preserves skeletal muscle across chronic disease and accelerated ageing

We next tested whether elevating circulating albumin could preserve skeletal muscle across chronic disease states with distinct primary pathologies. In mice with carbon tetrachloride (CCl_4_)-induced chronic liver injury[27], CCl_4_ reduced circulating albumin, whereas rMSA increased circulating albumin and attenuated reductions in grip strength and TA, GA, Quad and EDL mass and preserved gastrocnemius myofibre CSA, accompanied by higher p-IGF1R/p-IR and p-AKT (Fig. 7a–e). These muscle benefits occurred without restoration of body weight or a detectable reduction in hepatic fibrosis (Fig. S27b,c).

**Fig. 7.**
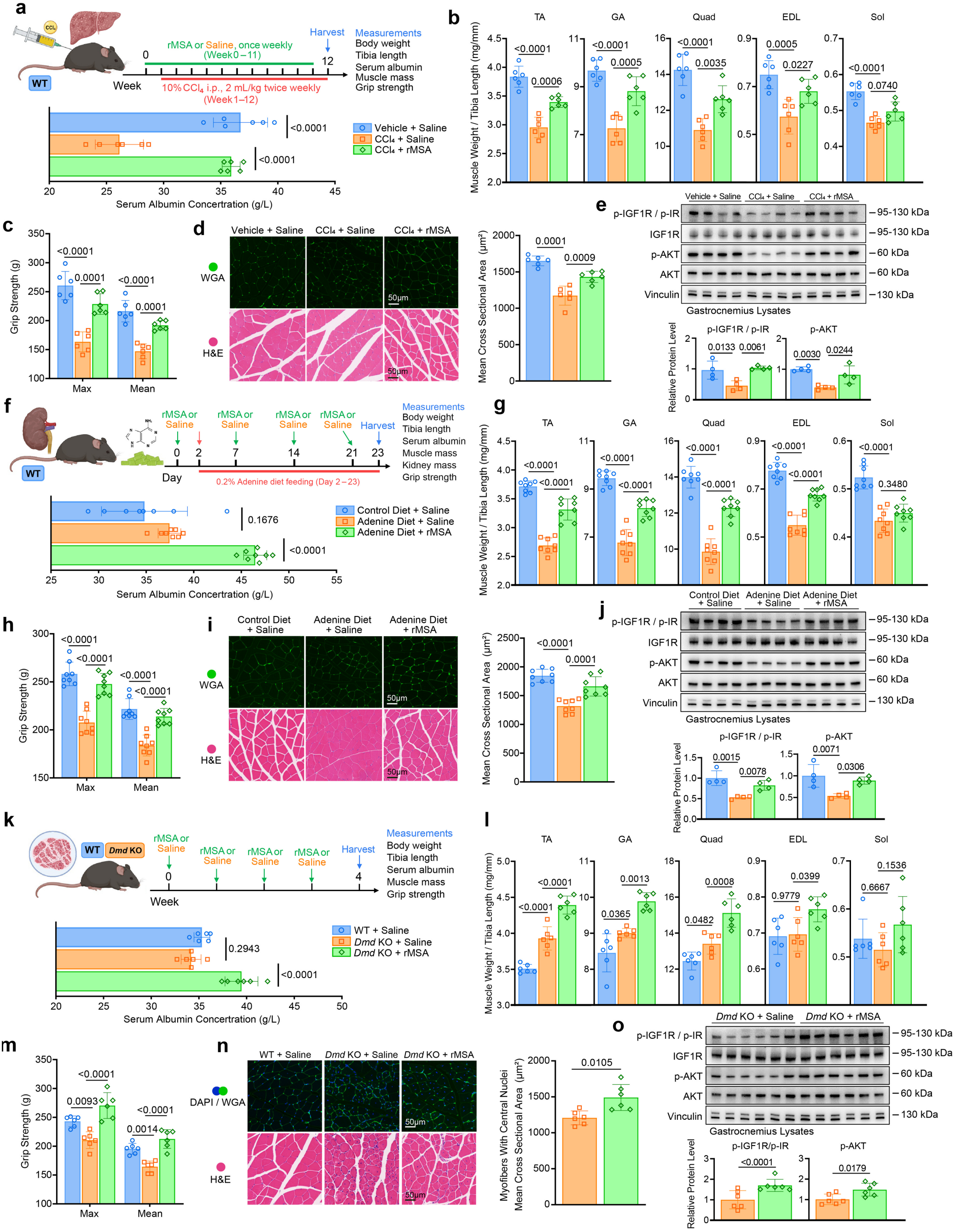
Albumin supplementation attenuates skeletal muscle dysfunction across multiple chronic disease models. (a) Experimental design and endpoint serum albumin concentration in male wild-type (WT; *Alb*^+/+^) mice subjected to chronic carbon tetrachloride (CCl_4_)-induced liver injury while receiving intravenous saline or recombinant mouse serum albumin (rMSA); vehicle-treated controls received saline. (b) Tibialis anterior (TA), gastrocnemius (GA), quadriceps (Quad), extensor digitorum longus (EDL) and soleus (Sol) weights normalised to tibial length. (c) Absolute maximum and mean four-limb grip strength. (d) Representative wheat germ agglutinin (WGA)- and haematoxylin and eosin (H&E)-stained GA cross-sections and mean myofibre cross-sectional area (CSA). (e) Representative immunoblots and quantification of immunoreactivity for the phosphorylated forms of insulin-like growth factor 1 receptor and insulin receptor (p-IGF1R/p-IR) and phosphorylated AKT (p-AKT) in GA lysates. (f–j) Corresponding experimental design and serum albumin concentration (f), normalised muscle weights (g), grip strength (h), GA histology and mean myofibre CSA (i), and representative immunoblots and quantification of p-IGF1R/p-IR and p-AKT in GA lysates (j) in control-diet mice receiving saline and mice with adenine-induced chronic kidney injury receiving saline or rMSA. (k) Experimental design and endpoint serum albumin concentration in age-matched WT mice receiving saline and *Dmd* KO mice receiving saline or rMSA. (l) TA, GA, Quad, EDL and Sol weights normalised to tibial length. (m) Absolute maximum and mean four-limb grip strength. (n) Representative 4′,6-diamidino-2-phenylindole (DAPI)/WGA-stained and H&E-stained GA cross-sections from all three groups, with mean CSA of centrally nucleated myofibres quantified in the two *Dmd* KO groups. (o) Representative immunoblots and quantification of p-IGF1R/p-IR and p-AKT in GA lysates from the two *Dmd* KO treatment groups. For immunoblot analyses, p-IGF1R/p-IR and p-AKT were normalised to total IGF1R and total AKT, respectively. CCl_4_ and adenine studies used 9–13-week-old male WT mice at study initiation; the *Dmd* KO study began at 4 weeks of age. Data are mean ±SD; each point represents one biologically independent mouse. For (a–d), *n* = 6 mice per group; for (e), *n* = 4 mice per group; for (f–i), *n* = 8 mice per group; for (j), *n* = 4 mice per group; and for (k–o), *n* = 6 mice per group. All analysed samples are shown in the immunoblots in (e, j, o). Data in (a–m) were analysed by one-way ANOVA followed by Tukey’s multiple-comparisons test; centrally nucleated myofibre CSA in (n) and immunoblot quantifications in (o) were analysed by two-tailed Welch’s *t*-test. Exact *P* values and multiplicity-adjusted *P* values are shown in the graphs, as applicable. Scale bars, 50 μm (d, i, n).

Unlike the CCl_4_ model, adenine-induced chronic kidney injury[13,28] did not significantly lower circulating albumin, yet rMSA further increased albumin concentrations (Fig. 7f). rMSA attenuated reductions in grip strength and TA, GA, Quad and EDL mass and preserved gastrocnemius myofibre CSA, accompanied by higher p-IGF1R/p-IR and p-AKT (Fig. 7g–j). rMSA increased kidney weight normalised to tibial length, with no detectable recovery of body weight or reduction in renal fibrosis or PAS-defined tubular injury (Fig. S27e,f).

We next examined dystrophin-deficient *Dmd* KO mice as a model of primary muscle disease[29]. Circulating albumin was not significantly reduced in *Dmd* KO mice but was increased by rMSA (Fig. 7k). rMSA increased normalised TA, GA, Quad and EDL mass, improved grip strength and increased the mean CSA of centrally nucleated myofibres, accompanied by higher p-IGF1R/p-IR and p-AKT (Fig. 7l–o and Fig. S27g,h). Gastrocnemius fibrosis was not detectably reduced (Fig. S27i).

rMSA also attenuated skeletal muscle dysfunction after transverse aortic constriction (TAC)[11]. Although TAC did not significantly lower circulating albumin, rMSA increased it and preserved grip strength, TA, GA, Quad and EDL mass and gastrocnemius myofibre CSA, accompanied by higher p-IGF1R/p-IR and p-AKT (Fig. S28a–d,g). rMSA also modestly attenuated cardiac hypertrophy and fibrosis (Fig. S28f), and these cardiac changes could have contributed to the skeletal muscle benefits.

Finally, in senescence-accelerated mouse prone 8 (SAMP8) mice[30], long-term rMSA administration increased circulating albumin in both SAMP8 and SAMR1 mice (Fig. S29a) and preferentially preserved grip strength, TA, GA, Quad and EDL mass and gastrocnemius myofibre CSA in SAMP8 mice, with significant strain-by-treatment interactions (Fig. S29b– d). This preferential protection was accompanied by higher p-IGF1R/p-IR and p-AKT in SAMP8 muscle, with significant strain-by-treatment interactions for both signalling readouts (Fig. S29e). Collectively, systemic albumin supplementation preserved skeletal muscle function and structure across diverse chronic disease and accelerated-ageing models.

### 3.8 Albumin availability governs skeletal muscle adaptation to resistance training

A previous clinical intervention study reported that lower pre-training serum albumin was associated with smaller training-associated gains in muscle thickness in older adults, raising the possibility that albumin availability influences skeletal muscle adaptation to mechanical loading[9]. We therefore subjected WT and AKO mice to an 8-week progressive weighted ladder-climbing programme[31,32] (Fig. 8a). Under sedentary conditions, the two genotypes showed comparable grip strength, gastrocnemius myofibre CSA and muscle-to-body-weight ratios. Among trained mice, AKO mice had lower grip strength, gastrocnemius myofibre CSA and muscle-to-body-weight ratios in the TA, GA, Quad, EDL, biceps and triceps than WT mice, with significant genotype-by-training interactions for these endpoints (Fig. 8b–d and Fig. S30a–c). Given prior evidence linking resistance exercise to anabolic signalling[33], we examined acute signalling responses in an independent cohort 4 h after a single bout of weighted ladder climbing. After exercise, p-IGF1R/p-IR, p-AKT, p-4EBP1 and p-S6K1 were lower in AKO than in WT muscle, with significant genotype-by-exercise interactions (Fig. 8e).

**Fig. 8.**
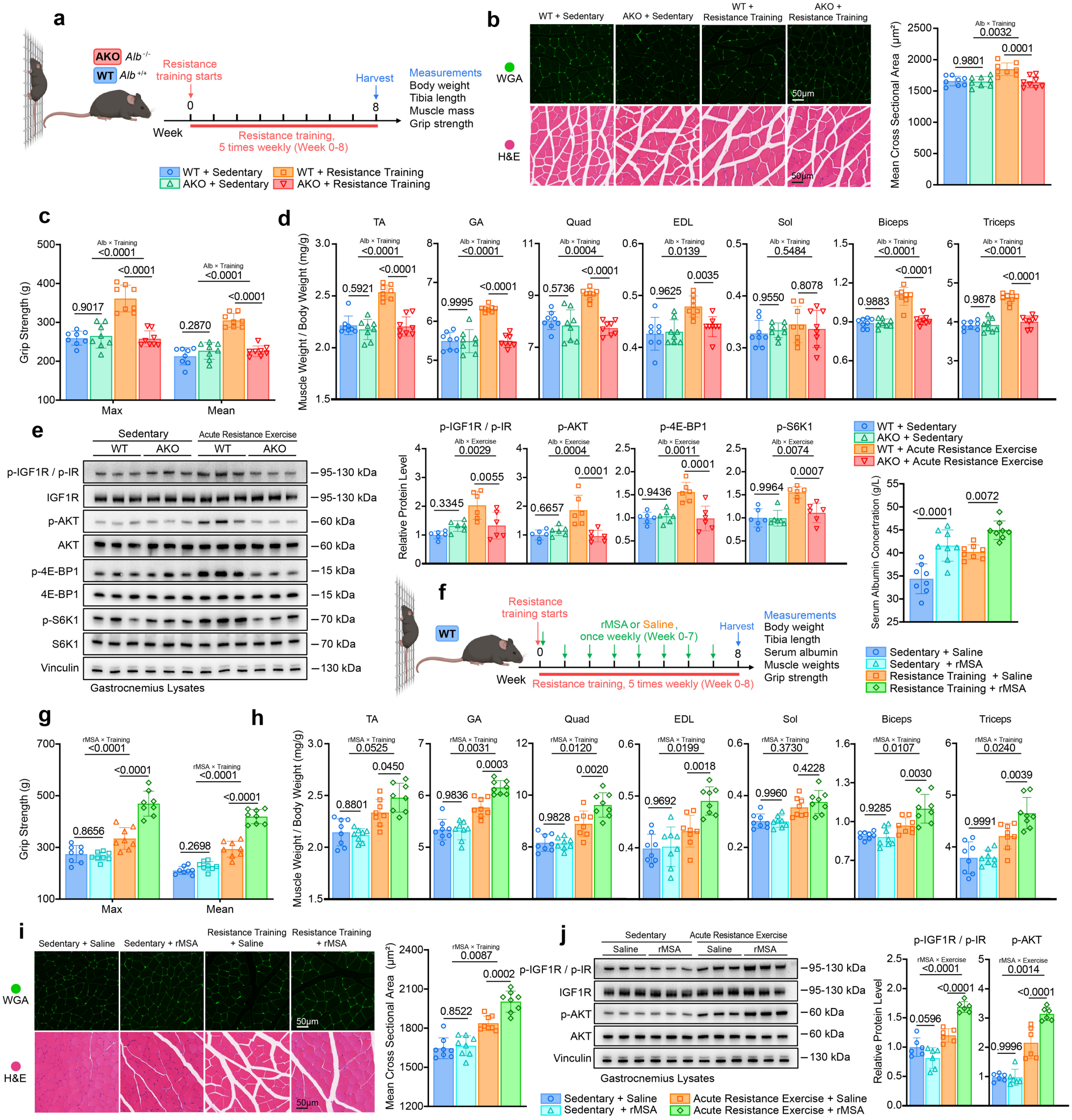
Albumin availability governs skeletal muscle adaptation to resistance training. (a) Experimental design for an 8-week progressive weighted ladder-climbing programme performed five times weekly in 9–13-week-old male wild-type (WT; *Alb*^+/+^) and constitutive albumin-knockout (AKO; *Alb*^−/−^) mice. (b) Representative wheat germ agglutinin (WGA)- and haematoxylin and eosin (H&E)-stained gastrocnemius (GA) cross-sections and mean myofibre cross-sectional area (CSA). (c) Absolute maximum and mean four-limb grip strength. (d) Tibialis anterior (TA), GA, quadriceps (Quad), extensor digitorum longus (EDL), soleus (Sol), biceps and triceps weights normalised to body weight. (e) Representative immunoblots and quantification of immunoreactivity for the phosphorylated forms of insulin-like growth factor 1 receptor and insulin receptor (p-IGF1R/p-IR), phosphorylated AKT (p-AKT), phosphorylated eukaryotic translation initiation factor 4E-binding protein 1 (p-4EBP1) and phosphorylated ribosomal protein S6 kinase 1 (p-S6K1) in GA from an independent cohort of WT and AKO mice that were either sedentary or sampled 4 h after a single bout of weighted ladder climbing. (f) Experimental design and endpoint serum albumin concentration in sedentary and resistance-trained male WT mice receiving intravenous saline or recombinant mouse serum albumin (rMSA) once weekly during weeks 0–7. (g) Absolute maximum and mean four-limb grip strength. (h) TA, GA, Quad, EDL, Sol, biceps and triceps weights normalised to body weight. (i) Representative GA histology and mean myofibre CSA. (j) Representative immunoblots and quantification of p-IGF1R/p-IR and p-AKT in GA lysates from an independent cohort of sedentary WT mice and WT mice sampled 4 h after a single bout of weighted ladder climbing, with each activity condition receiving a single intravenous injection of saline or rMSA (1 g kg^−1^) 2 days before the exercise bout or the corresponding time point in sedentary controls. Phosphorylated proteins were normalised to their corresponding total proteins; Vinculin is shown as a loading control. Data are mean ±SD; each point represents one biologically independent mouse. For (b–d, f–i), *n* = 8 mice per group; for (e, j), *n* = 6 mice per group, with three representative samples per group shown. Data in (b–d, e) were analysed by two-way ANOVA followed by Šídák’s multiple-comparisons test, with albumin status and training or acute-exercise condition, respectively, as factors. Serum albumin concentration in (f) was analysed by one-way ANOVA followed by Tukey’s multiple-comparisons test. Data in (g–i) were analysed by two-way ANOVA followed by Šídák’s multiple-comparisons test, with rMSA treatment and training as factors; data in (j) were analysed similarly, with rMSA treatment and acute-exercise condition as factors. Exact omnibus or interaction *P* values and multiplicity-adjusted *P* values are shown in the graphs, as applicable. Scale bars, 50 μm (b, i).

We next tested whether raising circulating albumin could amplify resistance-training adaptation in albumin-replete WT mice. rMSA increased circulating albumin in both sedentary and trained mice but had little effect on grip strength, muscle-to-body-weight ratios or gastrocnemius myofibre CSA under sedentary conditions. In trained mice, rMSA increased maximum and mean grip strength, gastrocnemius myofibre CSA and several muscle-to-body-weight ratios, with significant rMSA-by-training interactions for both grip measures, mean CSA and five of the muscle weights (Fig. 8f–i). Within each training condition, body weight did not differ detectably with rMSA, and several muscles remained heavier with rMSA in trained mice after normalisation to tibial length (Fig. S30e,f). In an independent cohort collected 4 h after a single bout of weighted ladder climbing, rMSA amplified exercise-induced p-IGF1R/p-IR and p-AKT, p-4EBP1 and p-S6K1, with significant rMSA-by-exercise interactions (Fig. 8j and Fig. S30d).

Finally, we asked whether albumin repletion could restore the impaired training adaptation of AKO mice. In trained AKO mice, serum albumin was detectable by immunoblot after rMSA repletion, and grip strength, gastrocnemius myofibre CSA and normalised weights of several muscles were higher than in saline-treated AKO mice (Fig. S31a–f). In an independent cohort collected 4 h after a single bout of weighted ladder climbing, rMSA repletion increased p-IGF1R/p-IR, p-AKT, p-4EBP1 and p-S6K1 in AKO muscle (Fig. S31g). Together, the deficiency, supplementation and repletion experiments establish albumin availability as a determinant of skeletal muscle adaptation to mechanical loading, with albumin supplementation amplifying rather than substituting for the training stimulus.

## 4. Discussion

Here we establish circulating albumin availability as an active determinant of skeletal muscle resilience and adaptive capacity rather than simply a correlate of systemic health. Constitutive and adult-onset albumin deficiency increased susceptibility to muscle wasting, while constitutive deficiency also impaired resistance-training adaptation. Albumin repletion rescued deficiency-associated phenotypes, and supplementation enhanced muscle protection and training responses across diverse physiological and pathological contexts. Mechanistically, multi-model analyses converged on IGF-related signalling and proteostasis, and genetic loss of muscle IGF1R markedly diminished albumin-dependent protection. Our data support a model in which albumin reversibly associates with IGF-1 and promotes its SPARC-dependent enrichment near the muscle-cell surface, potentially enhancing local IGF-1 signalling.

Albumin has classically been viewed as a regulator of colloid osmotic pressure and a high-capacity carrier, yet emerging studies indicate broader biological functions, including modulation of immune signalling and the activity of albumin-bound ligands[34,35]. These functions are not mutually exclusive: albumin may influence muscle physiology through its carrier and nutrient-related functions as well as through the modulation of extracellular growth-factor availability and signalling. Our previous work likewise linked albumin biology to its molecular state, metabolic signalling and intracellular homeostasis[36,37]. An important consideration in this context is the molecular quality of albumin. In previous studies, we introduced the concept of “young and undamaged” recombinant albumin to describe albumin with preserved free thiol content and limited oxidative and other chemical modifications[12,36]. At matched concentrations, rMSA elicited greater increases in p-IGF1R/p-IR and p-AKT in C2C12 myotubes than did plasma-derived mouse serum albumin (Fig. S17c), raising the possibility that the molecular properties of albumin influence its capacity to modulate growth-factor signalling. Whether specific molecular modifications account for these differences remains to be established. A recent phase 3 multicentre trial reported improvements in cirrhotic ascites following recombinant HSA treatment. The recombinant formulation showed high purity, a predominantly monomeric profile and less glycation than the plasma-derived comparator[38]. The present study addresses a distinct question: whether albumin availability itself is consequential for skeletal muscle. Across genetic and acquired depletion, repletion and supplementation, muscle resilience and adaptive responses tracked albumin availability, with concentration-dependent effects also observed in myotubes. Previous work reported improved grip strength after chronic rMSA treatment in middle-aged mice under a distinct regimen[12]. Thus, while molecular modification may modulate albumin bioactivity, our findings identify circulating albumin availability as a determinant of skeletal muscle homeostasis and adaptation.

IGF-1–IGF1R–AKT signalling is a central regulator of skeletal muscle growth and proteostasis, coupling growth-factor input to mTOR-associated anabolic programmes while restraining FoxO-dependent proteolysis[18,19,22,23]; experimental augmentation of local IGF-1 availability can preserve muscle mass, function and regenerative capacity[29,39,40]. In our study, recurrent perturbation of IGF/insulin-related signalling and proteostasis across albumin-deficient models first implicated this axis, while concordant changes in receptor-associated AKT signalling, MAFbx and MuRF1 linked albumin availability to anabolic–catabolic balance. Functional experiments then substantially narrowed this relationship: IGF-1 neutralization prevented the albumin response, albumin amplified and prolonged exogenous IGF-1 signalling, and pharmacological or muscle-specific genetic disruption of IGF1R markedly diminished albumin-dependent effects. The non-additive phenotype of combined albumin deficiency and muscle IGF1R loss further supports pathway convergence. Together, these findings establish the IGF-1–IGF1R axis as a necessary functional node of albumin-dependent muscle protection and raise the question of how albumin increases the effectiveness of available IGF-1.

A notable feature of the mechanism is that albumin enhanced IGF-1 signalling despite reducing assay-defined free IGF-1, suggesting that bulk ligand abundance alone does not determine signalling efficacy. Albumin associated reversibly and with low affinity with IGF-1, consistent with formation of a dynamic ligand pool rather than sequestration in a stable complex. Extracellular matrices and matricellular proteins are increasingly recognized as regulators of growth-factor distribution and presentation[41,42], and SPARC provides a plausible organizing element because it is a matricellular protein with established albumin-binding activity[24–26]. Our spatial and functional data support a model in which SPARC organizes albumin-dependent IGF-1 enrichment near the muscle-cell surface, thereby increasing effective ligand presentation to IGF1R. Bidirectional SPARC perturbation in cells, loss of rMSA protection in global SPARC-knockout mice and the non-additive genetic interaction between albumin deficiency and SPARC loss support a functional requirement for this extracellular organization. This model does not establish a stable SPARC–albumin–IGF-1 complex or direct ligand transfer to IGF1R. Canonical IGF-binding proteins are established regulators of IGF-1 partitioning and receptor access[43,44] and may operate upstream of or in parallel with the albumin–SPARC mechanism, whereas our findings identify an additional spatial layer controlling membrane-proximal ligand availability.

Albumin-associated muscle protection was observed across models of chronic liver and kidney injury, muscular dystrophy, cardiac pressure overload and accelerated ageing, despite differences in primary pathology. A conceptually related study showed that myonectin protects skeletal muscle across ageing, denervation, glucocorticoid stress, SAMP8 and *mdx* models through AMPK–PGC1α signalling[45]. In the liver- and kidney-injury models, muscle protection occurred without comparable correction of the primary-organ lesions, supporting a skeletal muscle effect that cannot be explained solely by reversal of the underlying disease. The training studies tested constitutive albumin deficiency, supplementation and repletion. Genetic tests of muscle IGF1R and global SPARC loss were performed in muscle-wasting models. Acute resistance-exercise signalling has long been linked to subsequent muscle adaptation[46], and albumin deficiency blunted both acute anabolic signalling and long-term training adaptation, whereas albumin supplementation enhanced acute exercise signalling and improved long-term training outcomes, with comparatively little effect under sedentary conditions. Together, these observations suggest that albumin regulates the gain of skeletal muscle responses to physiological and pathological stimuli rather than simply determining basal muscle mass. Albumin availability may therefore constitute a permissive component of muscle resilience and adaptive capacity, influencing how effectively muscle engages growth-factor and proteostatic programmes when challenged.

Several points define the current experimental boundary. The membrane-proximal presentation model is supported primarily by qualitative TIRF imaging in an imaging-compatible myogenic system rather than direct visualization of these spatial dynamics in intact skeletal muscle in vivo. The molecular architecture of the albumin–IGF-1 interaction also remains unresolved; its low-affinity and reversible nature may complicate stable structural capture, and defining the interaction surface would refine rather than determine the functional model established here. In addition, systemic albumin administration may engage tissue-extrinsic pathways in some disease settings. Finally, clinical observations provided the premise for this study, and human primary skeletal myotubes reproduced key IGF1R- and SPARC-dependent albumin responses; whether this mechanism operates in human muscle in vivo and whether albumin supplementation can safely and effectively modulate muscle outcomes will require dedicated translational studies.

In summary, our findings establish circulating albumin availability as a context-dependent determinant of skeletal muscle resilience and adaptation and support a model of SPARC-dependent membrane-proximal IGF-1 presentation linking a circulating protein to local growth-factor signalling (Fig. S32). More broadly, they support an emerging view of albumin as an active regulator of tissue physiology rather than solely an oncotic or carrier protein. Whether analogous albumin-dependent ligand-presentation mechanisms operate in other tissues warrants further investigation.

## Acknowledgements

We thank colleagues and technical staff who contributed to this study. We also thank Shenzhen Protgen, Ltd. for providing recombinant mouse serum albumin and recombinant human serum albumin. This research was supported by the Science and Technology Major Project (No. 20181821569), Self-Topic Fund of Tsinghua University (No. 20211080002), and Shenzhen Protgen, Ltd. (20182000354).

## Author contributions

Conceptualization: Enkai Li, Yongzhang Luo; methodology: Enkai Li, Yuhang Gao, Yongzhang Luo; investigation: Enkai Li, Yuhang Gao, Zhenghang Ni, Xuan Dong, Jingyi Zhu, Zhangrao Huang, Yongzhang Luo; software: Enkai Li, Zhenghang Ni; writing – original draft: Enkai Li; writing – review & editing: Enkai Li, Yongzhang Luo; supervision: Yongzhang Luo. All authors have read and approved the article.

## Additional information

Supplementary material accompanies this manuscript.

