## Supplementary Material (Figures S1-S32) for "Young and undamaged recombinant albumin regulates skeletal muscle homeostasis and adaptation: a role for SPARC-dependent IGF-1 presentation"

***Correspondence: yluo@mail.tsinghua.edu.cn**


### This document includes:

Supplementary Figures S1–S32

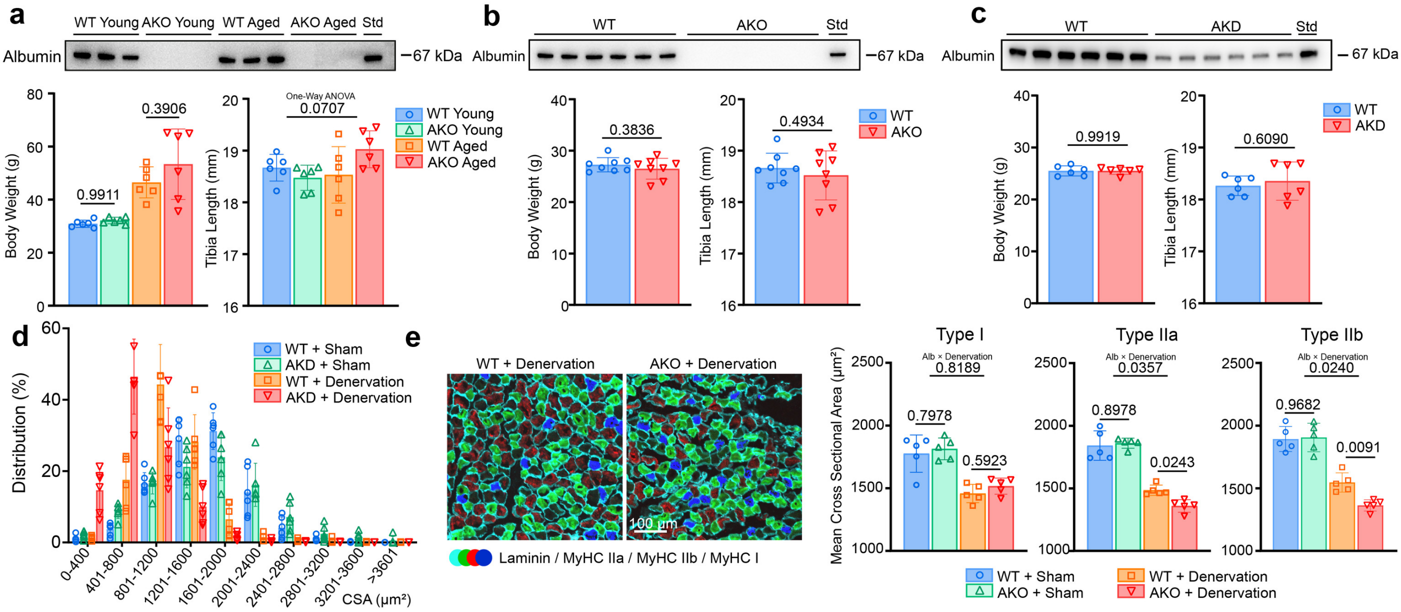


**Fig. S1.** Albumin deficiency in ageing and denervation models. (a) Representative serum albumin immunoblot, body weight and tibial length in young (16-week-old) and aged (80-week-old) male wild-type (WT; $Alb^{+/+}$) and constitutive albumin-knockout (AKO; $Alb^{-/-}$) mice. (b) Representative serum albumin immunoblot, body weight and tibial length in male WT and AKO mice used for denervation. (c) Serum albumin immunoblot, body weight and tibial length in male WT ($Alb^{\mathrm{wt/wt}}$) and adult-onset albumin knockdown (AKD; $Alb^{\mathrm{fl/fl}}$) mice from the denervation cohort. Both groups in (c) received AAV2/8-iCre. (d) Gastrocnemius (GA) myofibre cross-sectional area (CSA) distributions in WT and AKD mice after sham operation or denervation. (e) Representative immunofluorescence images of laminin and myosin heavy chain (MyHC) I, IIa and IIb staining, and mean CSA of type I, type IIa and type IIb GA myofibres in WT and AKO mice after sham operation or denervation. Data are mean ± SD; each point represents one biologically independent mouse. For (a, c, d), $n = 6$ mice per group; for (b), $n = 8$ mice per genotype; for (e), $n = 5$ mice per group. Data in (a) were analysed by one-way ANOVA followed by Tukey’s multiple-comparisons test; data in (b, c) by two-tailed Welch’s *t*-test; and data in (e) by ordinary two-way ANOVA followed by Šídák’s multiple-comparisons test. CSA distributions show mouse-level percentages within each interval. Exact *P* values, interaction *P* values and multiplicity-adjusted *P* values are shown, as applicable. Scale bar, 100 μm (e). The standard (Std) lane contains a 30 mg $ml^{-1}$ recombinant mouse serum albumin standard.

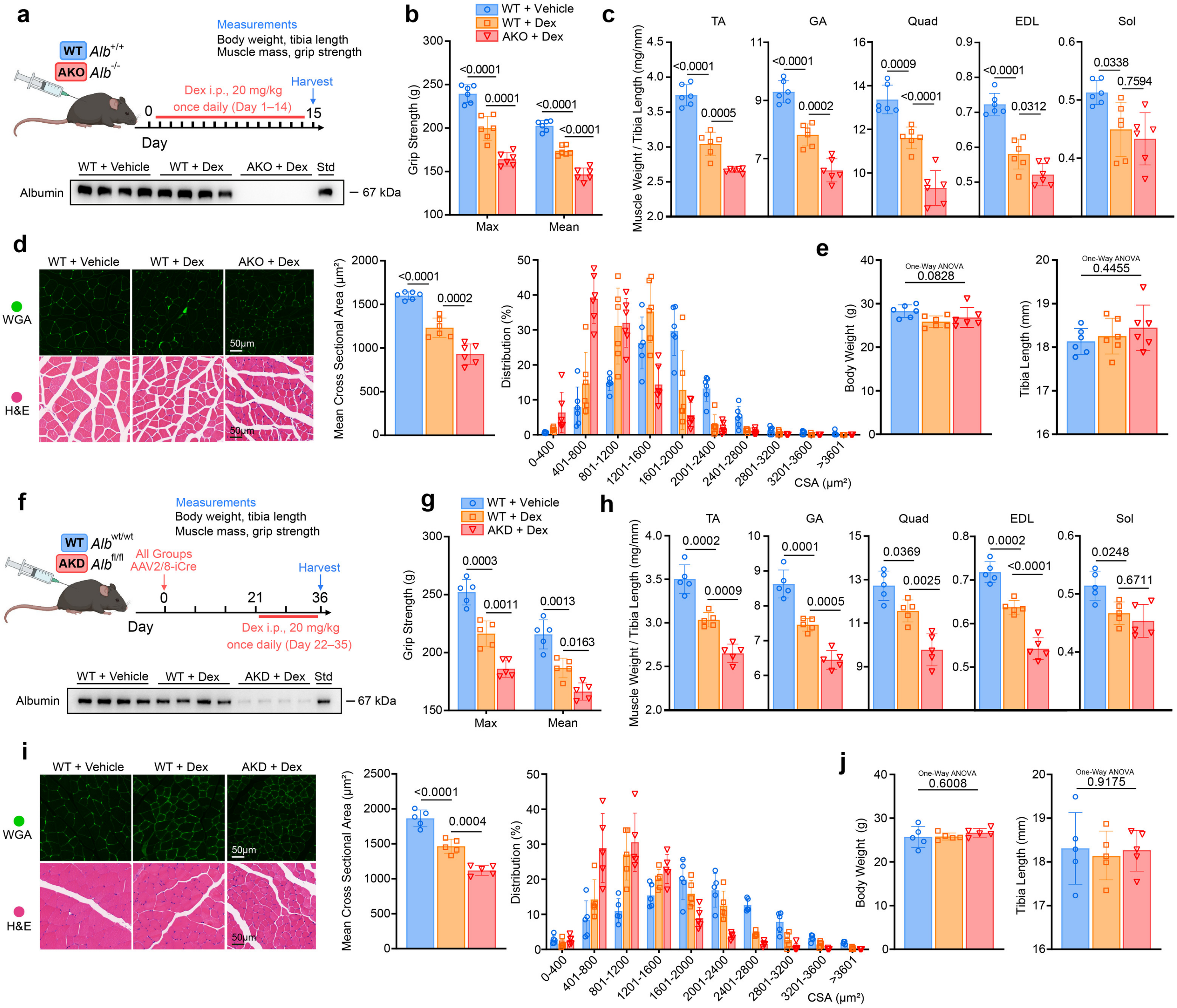


**Fig. S2.** Albumin deficiency exacerbates dexamethasone-induced skeletal muscle wasting. (a–e) Experimental design and representative serum albumin immunoblot (a), absolute maximum and mean four-limb grip strength (b), tibialis anterior (TA), gastrocnemius (GA), quadriceps (Quad), extensor digitorum longus (EDL) and soleus (Sol) weights normalised to tibial length (c), representative wheat germ agglutinin (WGA)- and haematoxylin and eosin (H&E)-stained GA sections, mean myofibre cross-sectional area (CSA) and CSA distribution (d), and body weight and tibial length (e) in male wild-type (WT; $Alb^{+/+}$) mice given vehicle or dexamethasone (Dex) and constitutive albumin-knockout (AKO; $Alb^{-/-}$)

mice given Dex. Dex was administered intraperitoneally at 20 mg $kg^{-1}$ once daily on days 1–14. (f–j) Experimental design and representative serum albumin immunoblot (f), absolute maximum and mean four-limb grip strength (g), TA, GA, Quad, EDL and Sol weights normalised to tibial length (h), WGA- and H&E-stained GA sections, mean myofibre CSA and CSA distribution (i), and body weight and tibial length (j) in male WT ($Alb^{\mathrm{wt/wt}}$) mice given vehicle or Dex and adult-onset albumin knockdown (AKD; $Alb^{\mathrm{fl/fl}}$) mice given Dex (20 mg $kg^{-1}$, intraperitoneally, once daily on days 22–35). All three groups in (f–j) received AAV2/8-iCre. Data are mean ± SD; each point represents one biologically independent mouse. For (a–e), $n = 6$ mice per group; for (f–j), $n = 5$ mice per group. Quantitative data in (b–e, g–j), except CSA distributions, were analysed by one-way ANOVA followed by Tukey’s multiple-comparisons test. CSA distributions show mouse-level percentages within each interval. Exact *P* values, interaction *P* values and multiplicity-adjusted *P* values are shown, as applicable. Scale bars, 50 μm (d, i). The standard (Std) lane contains a 30 mg $ml^{-1}$ recombinant mouse serum albumin standard.

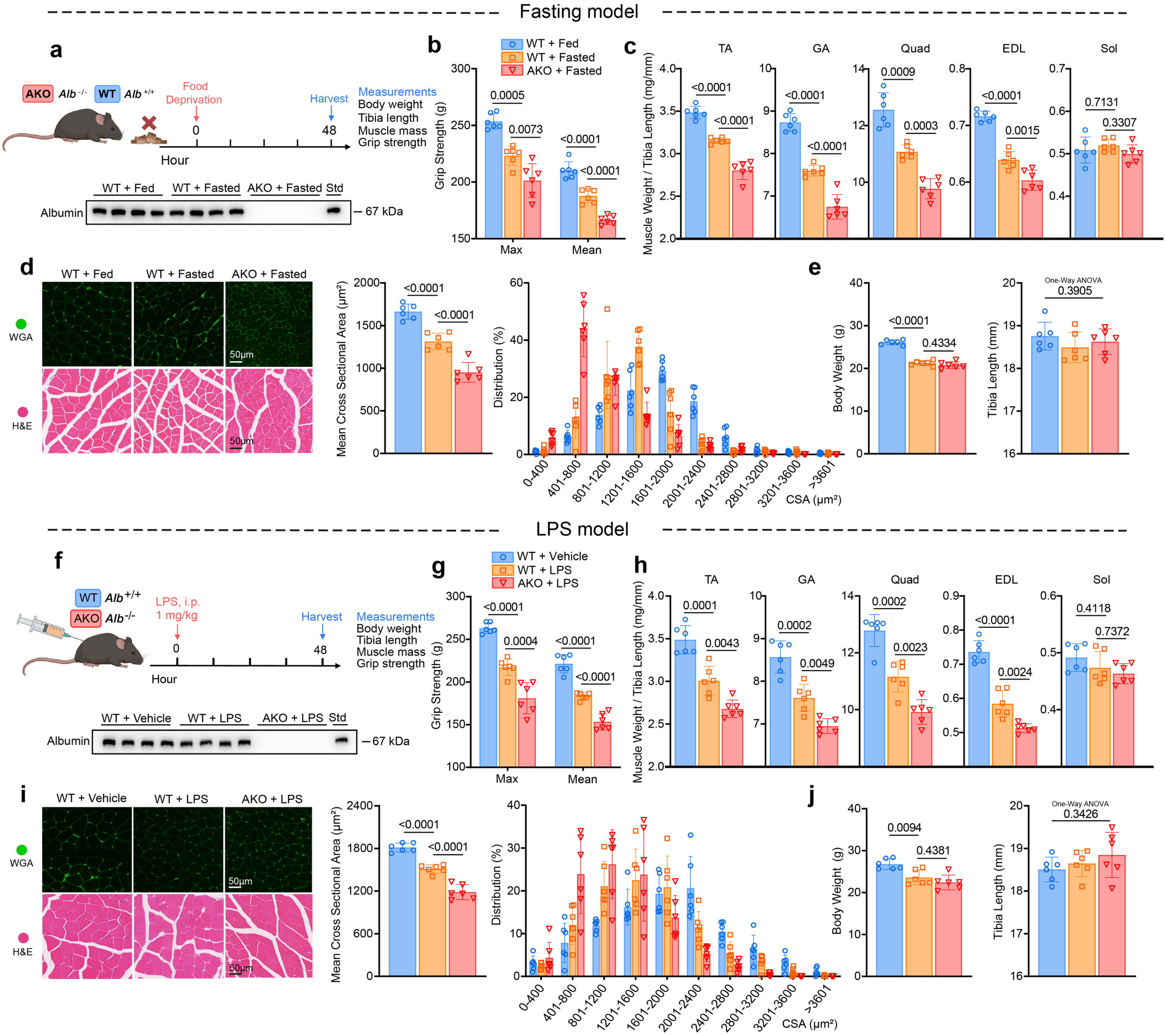


**Fig. S3.** Albumin deficiency exacerbates skeletal muscle wasting induced by fasting and lipopolysaccharide. (a–e) Experimental design and representative serum albumin immunoblot (a), absolute maximum and mean four-limb grip strength (b), tibialis anterior (TA), gastrocnemius (GA), quadriceps (Quad), extensor digitorum longus (EDL) and soleus (Sol) weights normalised to tibial length (c), wheat germ agglutinin (WGA)- and haematoxylin and eosin (H&E)-stained GA sections, mean myofibre cross-sectional area (CSA) and CSA distribution (d), and body weight and tibial length (e) in fed wild-type (WT;

$Alb^{+/+}$) mice, fasted WT mice and fasted constitutive albumin-knockout (AKO; $Alb^{-/-}$) mice after 48 h of food deprivation. (f–j) Experimental design and representative serum albumin immunoblot (f), absolute maximum and mean four-limb grip strength (g), normalised muscle weights (h), WGA- and H&E-stained GA sections, mean myofibre CSA and CSA distribution (i), and body weight and tibial length (j) in vehicle-treated WT mice, lipopolysaccharide-treated WT mice and lipopolysaccharide-treated AKO mice 48 h after treatment (LPS; 1 mg kg−1, intraperitoneally). All mice were male and 9–13 weeks old. Data are mean ± SD; each point represents one biologically independent mouse. For (a–j), $n = 6$ mice per group. Grip strength, normalised muscle weights, mean CSA, body weight and tibial length were analysed by one-way ANOVA followed by Tukey’s multiple-comparisons test. CSA distributions show mouse-level percentages within each interval. Exact omnibus or multiplicity-adjusted $P$ values are shown, as applicable. Scale bars, 50 μm. The standard (Std) lane contains a 30 mg ml−1 recombinant mouse serum albumin standard.

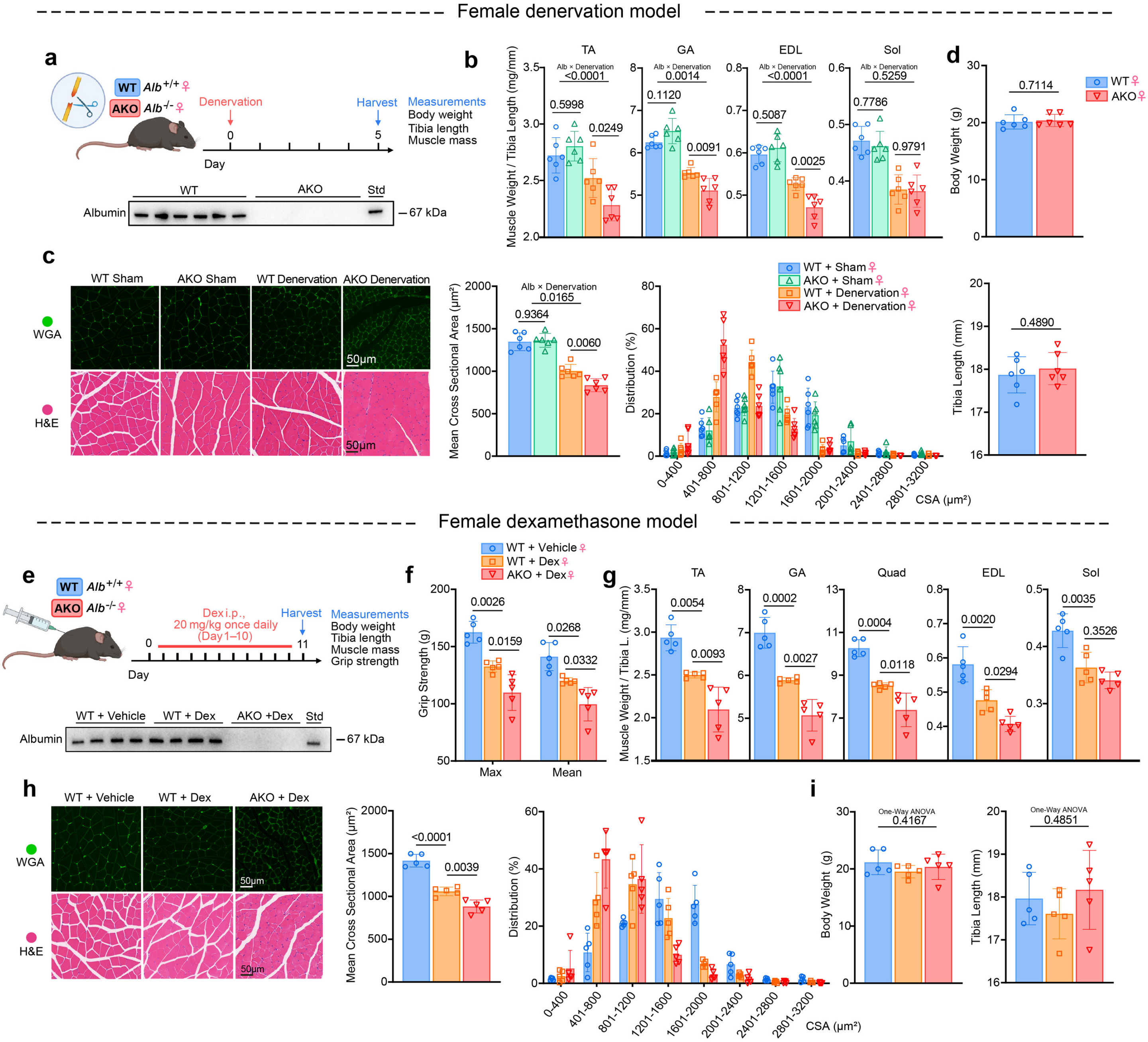


**Fig. S4.** Albumin deficiency exacerbates denervation- and dexamethasone-induced skeletal muscle wasting in female mice. (a–d) Experimental design and serum albumin immunoblot (a), tibialis anterior (TA), gastrocnemius (GA), extensor digitorum longus (EDL) and soleus (Sol) weights normalised to tibial length (b), representative wheat germ agglutinin (WGA)- and haematoxylin and eosin (H&E)-stained GA sections, mean myofibre cross-sectional area (CSA) and CSA distribution (c), and body weight and tibial length (d) in sham-operated and denervated female wild-type (WT; $Alb^{+/+}$) and constitutive albumin-knockout (AKO; $Alb^{-/-}$)

mice. (e–i) Experimental design and representative serum albumin immunoblot (e), absolute maximum and mean four-limb grip strength (f), TA, GA, quadriceps (Quad), EDL and Sol weights normalised to tibial length (g), representative WGA- and H&E-stained GA sections, mean myofibre CSA and CSA distribution (h), and body weight and tibial length (i) in vehicle-treated WT mice, dexamethasone (Dex)-treated WT mice and Dex-treated AKO mice. Tissues were collected 5 days after unilateral sciatic denervation (a–d) or after 10 days of Dex administration (20 mg kg−1, intraperitoneally, once daily) in (e–i). Mice were female and 11–14 weeks old. Data are mean ± SD; each point represents one biologically independent mouse. For (a–d), $n = 6$ mice per group; for (e–i), $n = 5$ mice per group. Two-way repeated-measures ANOVA followed by Šídák’s multiple-comparisons test was used for (b), with limbs paired within mice; ordinary two-way ANOVA followed by Šídák’s multiple-comparisons test was used for mean CSA in (c); body weight and tibial length in (d) were analysed by two-tailed Welch’s $t$-test; and one-way ANOVA followed by Tukey’s multiple-comparisons test was used for (f, g, i) and mean CSA in (h). CSA distributions show mouse-level percentages within each interval. Exact unadjusted, omnibus, interaction and multiplicity-adjusted $P$ values are shown, as applicable. Scale bars, 50 μm. The standard (Std) lane contains a 30 mg ml−1 recombinant mouse serum albumin standard.

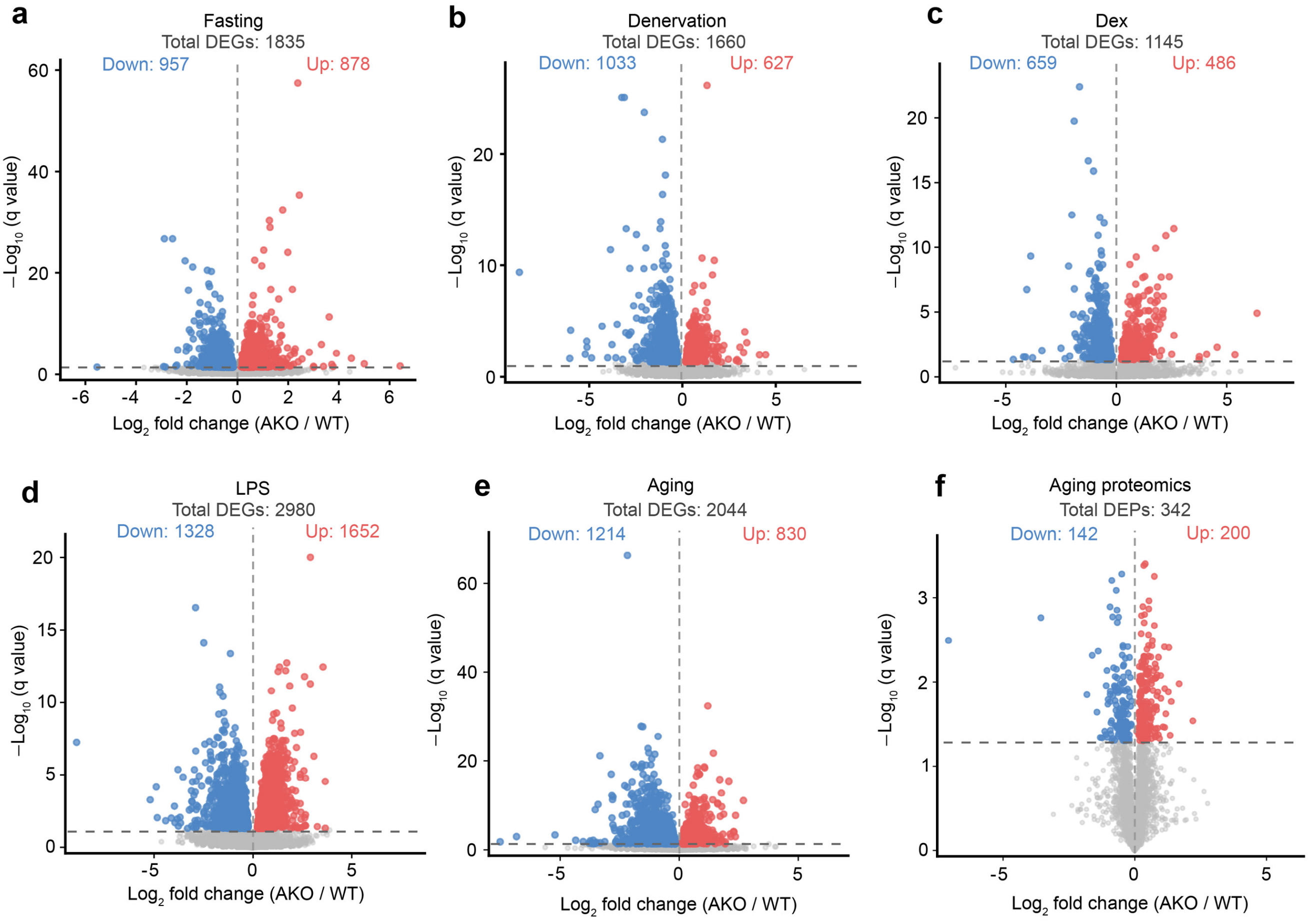


**Fig. S5.** Transcriptomic and proteomic alterations in albumin-deficient muscle. (a–e) RNA-sequencing volcano plots for gastrocnemius (GA) muscle from wild-type (WT; $Alb^{+/+}$) and constitutive albumin-knockout (AKO; $Alb^{-/-}$) mice after fasting (a), denervation (b), dexamethasone (Dex) treatment (c), lipopolysaccharide (LPS) treatment (d) or ageing (e). Red and blue indicate upregulated and downregulated differentially expressed genes (DEGs), respectively, at $q < 0.05$ without a fold-change threshold. (f) Proteomic volcano plot for aged AKO versus WT GA muscle. Differentially expressed proteins (DEPs) were defined at $q < 0.05$ without a fold-change threshold. Red and blue indicate upregulated and downregulated DEPs, respectively. Horizontal dashed lines indicate $q = 0.05$; vertical dashed lines are visual guides only. For RNA sequencing, $n = 6$ per group for fasting, $n = 4$ per group for denervation, Dex and LPS, and $n = 6$ WT and $n = 4$ AKO for ageing. For proteomics, $n = 6$ WT and $n = 4$ AKO.

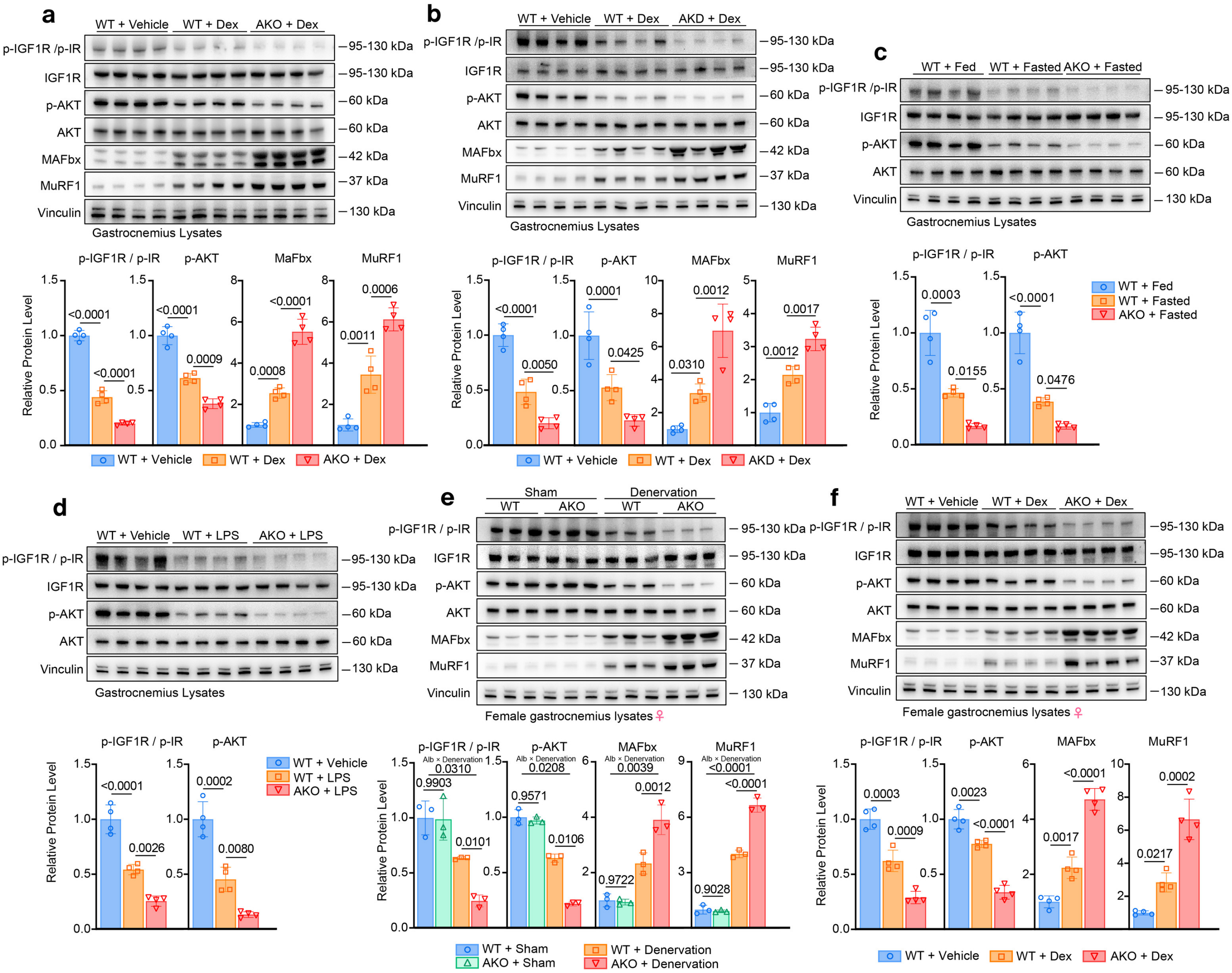


**Fig. S6.** IGF/insulin receptor-associated signalling and atrophy-related proteins in albumin-deficient muscle. (a) Immunoblots and quantification of immunoreactivity for the phosphorylated forms of insulin-like growth factor 1 receptor and insulin receptor (p-IGF1R/p-IR), phosphorylated AKT (p-AKT), muscle atrophy F-box protein (MAFbx) and muscle RING-finger protein 1 (MuRF1) in gastrocnemius (GA) lysates from male wild-type (WT; $Alb^{+/+}$) mice given vehicle or dexamethasone (Dex) and constitutive albumin-knockout (AKO; $Alb^{-/-}$) mice given Dex. (b) Corresponding analyses in male WT ($Alb^{wt/wt}$) mice given vehicle or Dex and adult-onset albumin knockdown (AKD; $Alb^{fl/fl}$) mice given Dex. (c) Immunoblots and quantification of p-IGF1R/p-IR and p-AKT in fed WT, fasted WT and fasted AKO mice. (d) Immunoblots and quantification of p-IGF1R/p-IR and p-AKT in WT mice given vehicle or lipopolysaccharide (LPS) and AKO mice given LPS. (e, f) Corresponding signalling and atrophy-protein analyses in female WT ($Alb^{+/+}$) and AKO mice from the sham and denervation cohort (e) and the Dex cohort (f). p-IGF1R/p-IR and p-AKT were normalised to total IGF1R and total AKT, respectively; MAFbx and MuRF1 were normalised to Vinculin. Data are mean ± SD; each point represents one mouse-derived GA sample. For (a–d, f), $n = 4$ samples per group; for (e), $n = 3$ per group. All analysed samples are shown. Data in (a–d, f) were analysed by one-way ANOVA followed by Tukey’s multiple-comparisons test; data in (e) by two-way ANOVA followed by Šídák’s multiple-comparisons test. Exact $P$ values, interaction $P$ values and multiplicity-adjusted $P$ values are shown, as applicable.

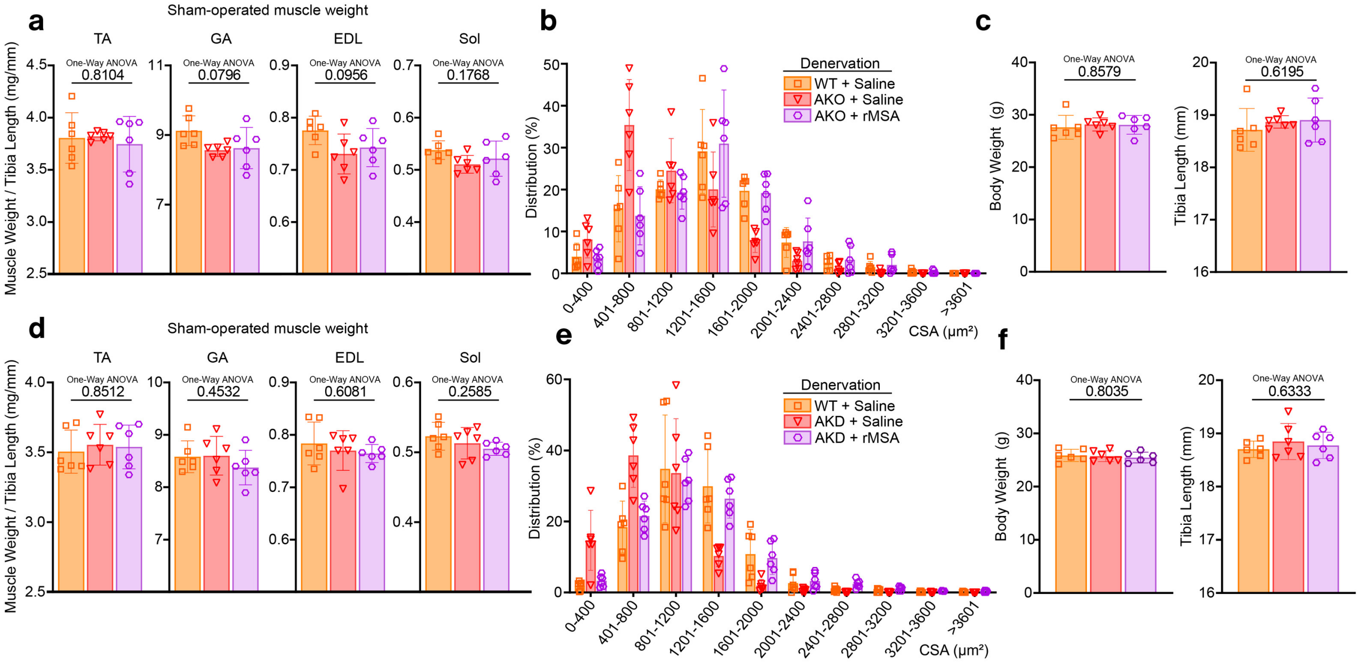


**Fig. S7.** Albumin repletion in denervated albumin-deficient mice. (a–c) Sham-operated tibialis anterior (TA), gastrocnemius (GA), extensor digitorum longus (EDL) and soleus (Sol) wet weights normalised to tibial length (a), denervated GA myofibre cross-sectional area (CSA) distribution (b), and body weight and tibial length (c) in wild-type (WT; $Alb^{+/+}$) and constitutive albumin-knockout (AKO; $Alb^{-/-}$) mice receiving saline and AKO mice receiving recombinant mouse serum albumin (rMSA), corresponding to Fig. 3a–d. (d–f) Corresponding measurements in WT ($Alb^{wt/wt}$) and adult-onset albumin knockdown (AKD; $Alb^{fl/fl}$) mice receiving saline and AKD mice receiving rMSA, from Fig. 3e–h. rMSA was administered intravenously at 1.5 g $kg^{-1}$ per injection. Mice were male and 9–13 weeks old. Data are mean ± SD; each point represents one biologically independent mouse. For (a–f), $n = 6$ mice per group. Quantitative data, except CSA distributions, were analysed by one-way ANOVA followed by Tukey’s multiple-comparisons test. CSA distributions show mouse-level percentages within each interval. Exact omnibus and multiplicity-adjusted $P$ values are shown, as applicable.

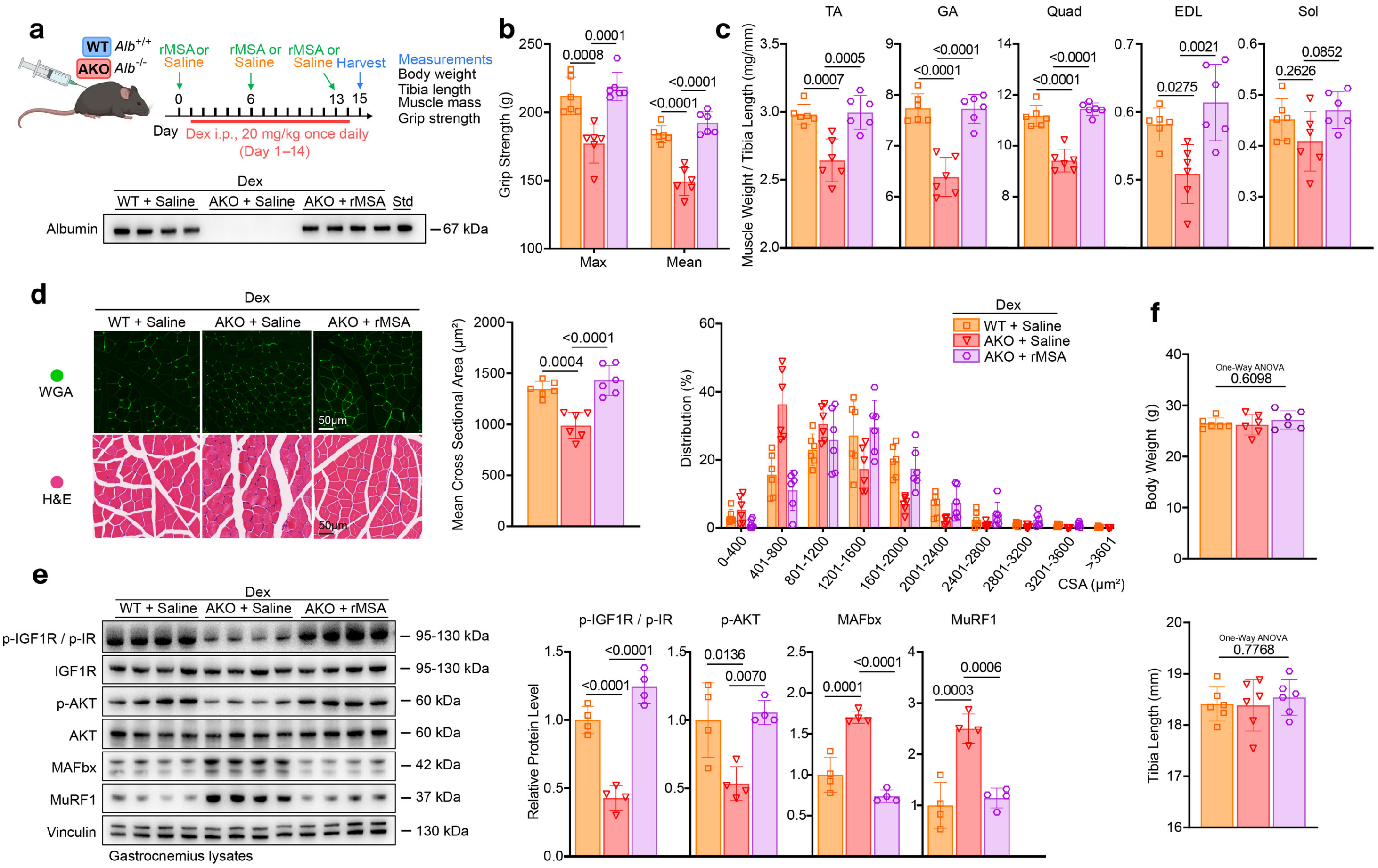


**Fig. S8.** Albumin repletion rescues dexamethasone-induced muscle wasting in albumin-deficient mice. (a–f) Experimental design and serum albumin immunoblot (a), four-limb grip strength (b), tibialis anterior (TA), gastrocnemius (GA), quadriceps (Quad), extensor digitorum longus (EDL) and soleus (Sol) wet weights normalised to tibial length (c), representative wheat germ agglutinin (WGA)- and haematoxylin and eosin (H&E)-stained GA sections, mean myofibre cross-sectional area (CSA) and CSA distribution (d), immunoblots and quantification of immunoreactivity for the phosphorylated forms of insulin-like growth factor 1 receptor and insulin receptor (p-IGF1R/p-IR), phosphorylated AKT (p-AKT), muscle atrophy F-box protein (MAFbx) and muscle RING-finger protein 1 (MuRF1) (e), and body weight and tibial length (f) in dexamethasone (Dex)-treated wild-type (WT; $Alb^{+/+}$) and constitutive albumin-knockout (AKO; $Alb^{-/-}$) mice receiving saline and in Dex-treated AKO mice receiving recombinant mouse serum albumin (rMSA). Dex was administered at 20 mg $kg^{-1}$ once daily for 14 days. rMSA was administered intravenously at 1.5 g $kg^{-1}$ per injection. p-IGF1R/p-IR and p-AKT were normalised to total IGF1R and total AKT, respectively; MAFbx and MuRF1 were normalised to Vinculin. Mice were male and 9–13 weeks old. Data are mean ± SD; each point represents one biologically independent mouse. For (a–d, f), $n = 6$ mice per group; for (e), $n = 4$ mice per group. Four representative serum samples per group are shown in (a); all analysed samples are shown in (e). Quantitative data, except CSA distributions, were analysed by one-way ANOVA followed by Tukey’s multiple-comparisons test. CSA distributions show mouse-level percentages within each interval. Exact omnibus and multiplicity-adjusted $P$ values are shown, as applicable. Scale bars, 50 μm (d). The standard (Std) lane contains a 30 mg $ml^{-1}$ recombinant mouse serum albumin standard.

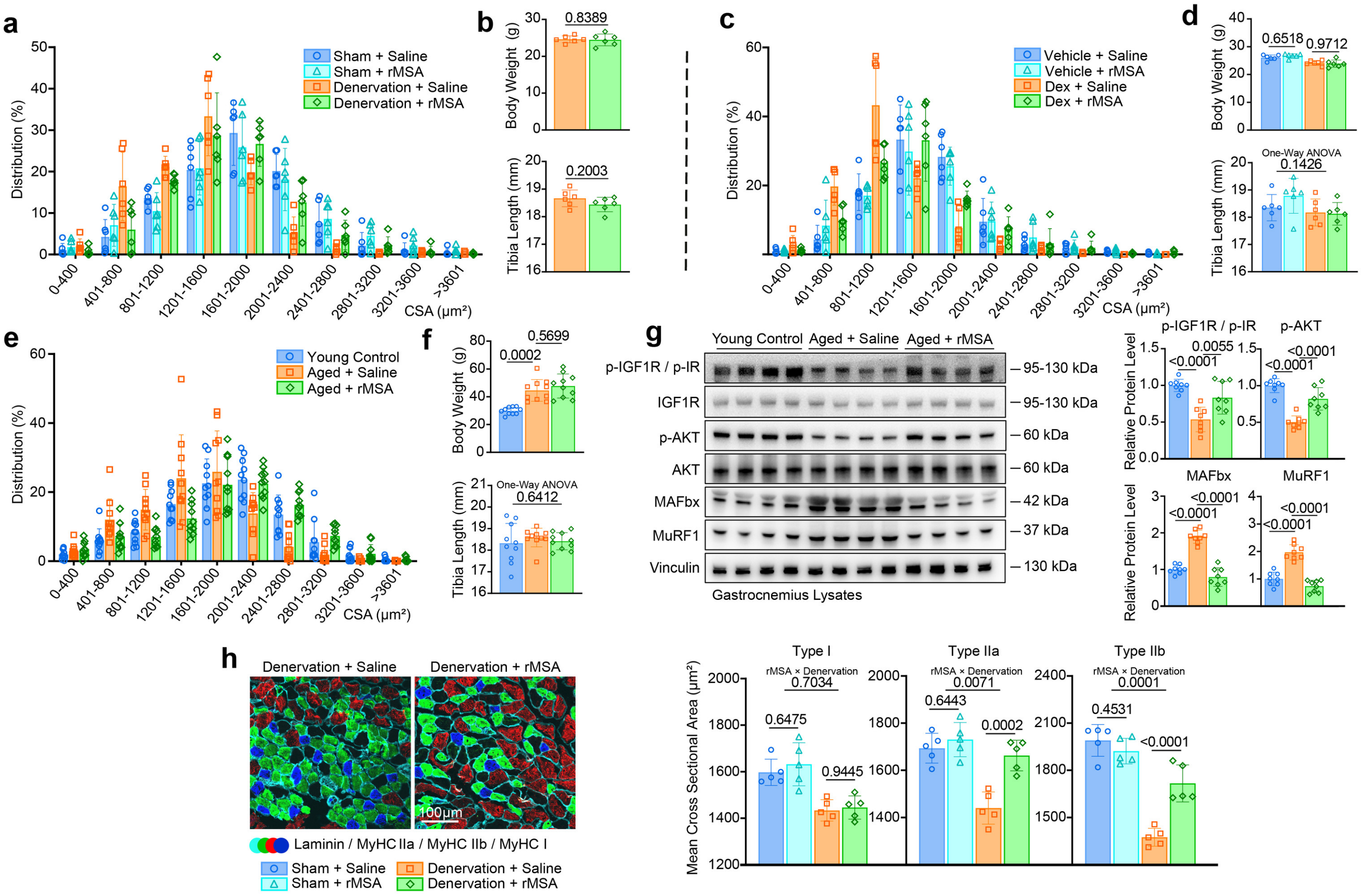


**Fig. S9.** Systemic albumin supplementation during ageing and catabolic stress. (a, b) Gastrocnemius (GA) myofibre cross-sectional area (CSA) distribution (a) and body weight and tibial length (b) in wild-type (WT; $Alb^{+/+}$) mice receiving intravenous recombinant mouse serum albumin (rMSA) or saline and subjected to sham operation or unilateral sciatic denervation, corresponding to Fig. 4a–d. (c, d) GA myofibre CSA distribution (c) and body weight and tibial length (d) in WT mice treated with vehicle or dexamethasone (Dex) and receiving intravenous rMSA or saline, corresponding to Fig. 4e–i. (e–g) GA myofibre CSA distribution (e), body weight and tibial length (f), and representative immunoblots and quantification of immunoreactivity for the phosphorylated forms of insulin-like growth factor 1 receptor and insulin receptor (p-IGF1R/p-IR), phosphorylated AKT (p-AKT), muscle atrophy F-box protein (MAFbx) and muscle RING-finger protein 1 (MuRF1) in GA lysates (g) from untreated young controls and aged mice receiving intravenous rMSA or saline, corresponding to Fig. 4j–m. (h) Representative immunofluorescence staining for laminin and myosin heavy chain (MyHC) isoforms in denervated WT mice receiving saline or rMSA, and quantification of mean CSA for type I, type IIa and type IIb myofibres in sham-operated and denervated WT mice receiving saline or rMSA. p-IGF1R/p-IR and p-AKT were normalised to total IGF1R and total AKT, respectively; MAFbx and MuRF1 were normalised to Vinculin. Male mice were 9–13 weeks of age, except untreated young controls, which were 16 weeks of age, and aged mice, which were analysed at 80 weeks of age. Data are mean ± SD; each point represents one biologically independent mouse. For (a–d), $n = 6$ mice per group; for (e, f), $n = 10$ mice per group; for (g), $n = 8$ mice per group, with four representative samples per group shown; and for (h), $n = 5$ mice per group. Body weight and tibial length in (b) were analysed by two-tailed Welch’s *t*-test. Data in (d, f, g) were analysed by one-way ANOVA followed by Tukey’s multiple-comparisons test. Fibre-type CSA in (h) was analysed by ordinary two-way ANOVA followed by Šídák’s multiple-comparisons test. Myofibre CSA distributions in (a, c, e) show the percentage of fibres within each CSA interval calculated for each mouse. Exact *P* values, interaction *P* values and multiplicity-adjusted *P* values are shown, as applicable. Scale bar, 100 μm (h).

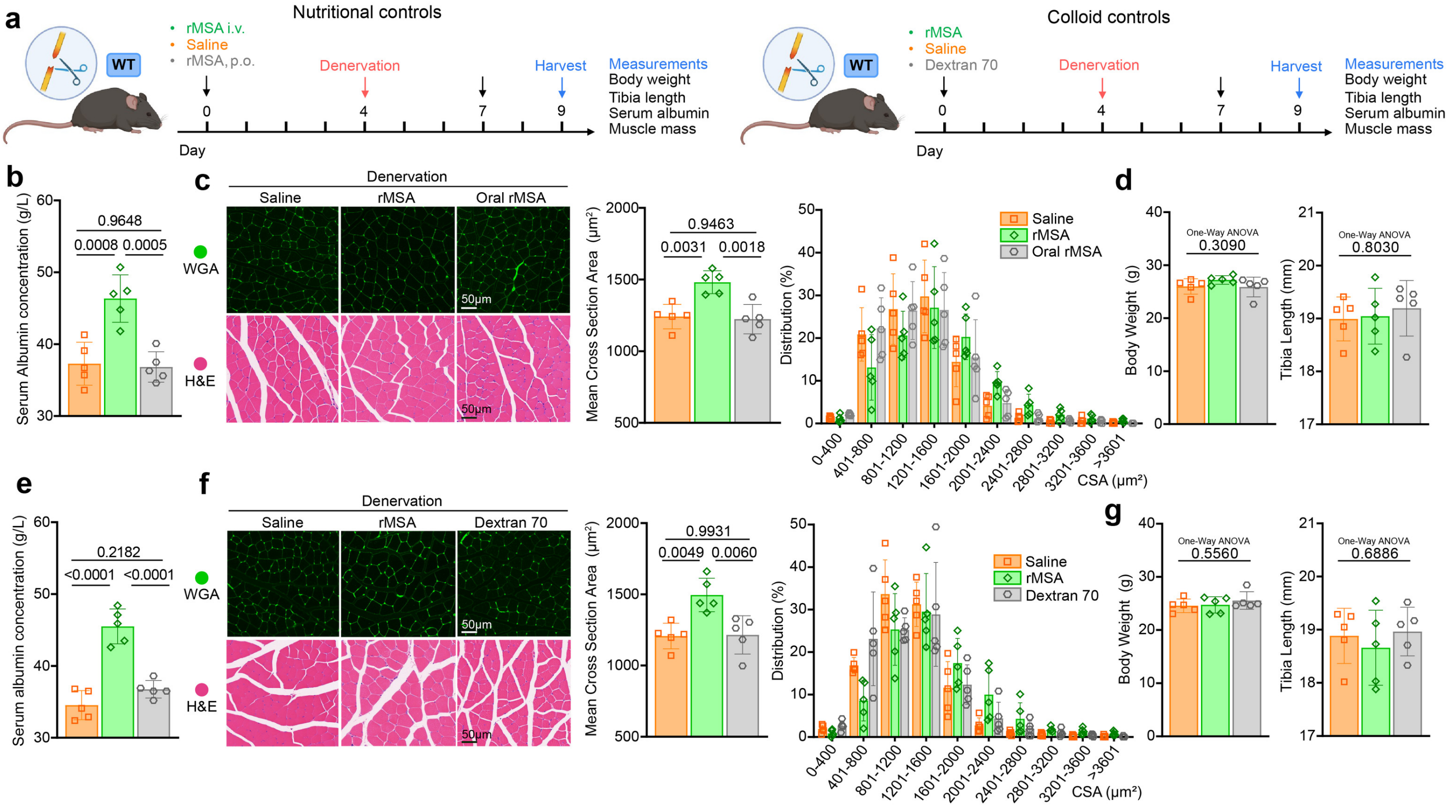


**Fig. S10.** Nutritional and colloid controls for albumin supplementation after denervation. (a) Experimental designs for nutritional and colloid controls in wild-type (WT; C57BL/6J) mice. For both experiments, treatments were administered on days 0 and 7, unilateral sciatic denervation was performed on day 4, and tissues were collected on day 9. The nutritional-control experiment compared saline, intravenous (i.v.) recombinant mouse serum albumin (rMSA) and oral rMSA (p.o.), whereas the colloid-control experiment compared intravenous saline, rMSA and Dextran 70. (b–d) Endpoint serum albumin concentration (b), representative wheat germ agglutinin (WGA)- and haematoxylin and eosin (H&E)-stained sections of denervated gastrocnemius (GA) muscle, mean myofibre cross-sectional area (CSA) and GA myofibre CSA distribution (c), and body weight and tibial length (d) in the nutritional-control experiment. (e–g) Corresponding analyses in the colloid-control experiment: endpoint serum albumin concentration (e), representative WGA- and H&E-stained sections of denervated GA muscle, mean myofibre CSA and GA myofibre CSA distribution (f), and body weight and tibial length (g). Male mice were 9–13 weeks of age.

Data are mean ± SD; each point represents one biologically independent mouse. For (b–g), $n = 5$ mice per group. Serum albumin concentration in (b, e), mean myofibre CSA in (c, f), and body weight and tibial length in (d, g) were analysed by one-way ANOVA followed by Tukey’s multiple-comparisons test. Myofibre CSA distributions in (c, f) show the percentage of fibres within each CSA interval calculated for each mouse. Exact $P$ values, interaction $P$ values and multiplicity-adjusted $P$ values are shown, as applicable. Scale bars, 50 μm (c, f).

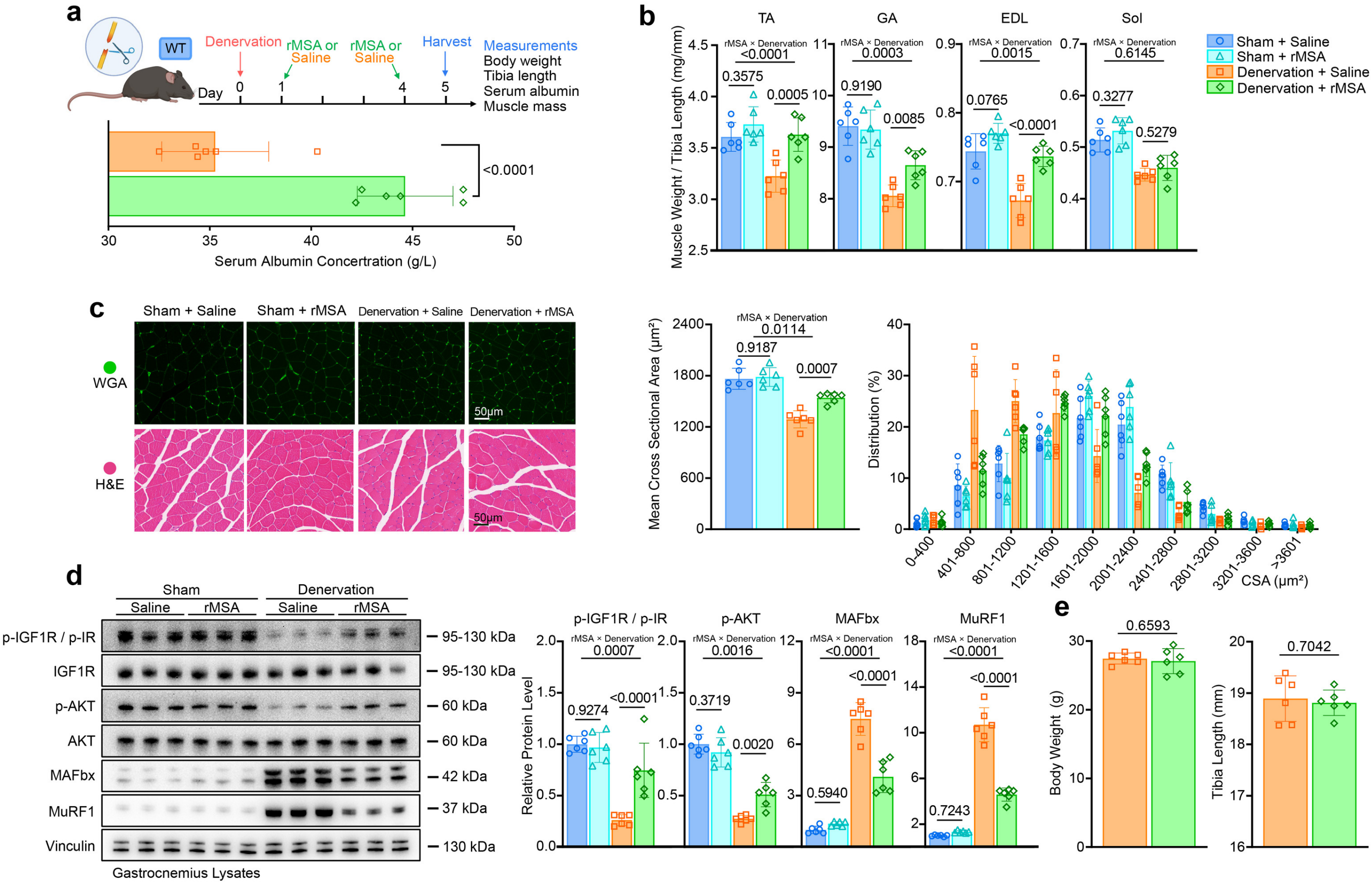


**Fig. S11.** Albumin supplementation initiated after denervation attenuates skeletal muscle wasting in male mice. (a–e) Experimental design and endpoint serum albumin concentration (a), sham-operated and denervated tibialis anterior (TA), gastrocnemius (GA), extensor digitorum longus (EDL) and soleus (Sol) wet weights normalised to tibial length (b), representative wheat germ agglutinin (WGA)- and haematoxylin and eosin (H&E)-stained GA sections, mean myofibre cross-sectional area (CSA) and CSA distribution (c), immunoblots and quantification of immunoreactivity for the phosphorylated forms of insulin-like growth factor 1 receptor and insulin receptor (p-IGF1R/p-IR), phosphorylated AKT (p-AKT), muscle atrophy F-box protein (MAFbx; also known as Atrogin-1) and muscle RING-finger protein 1 (MuRF1) (d), and body weight and tibial length (e) in wild-type (WT; C57BL/6J) mice receiving saline or recombinant mouse serum albumin (rMSA). Saline or rMSA was administered intravenously on days 1 and 4 after unilateral sciatic denervation, and tissues were collected on day 5. p-IGF1R/p-IR and p-AKT were normalised to total IGF1R and total AKT, respectively; MAFbx and MuRF1 were normalised to Vinculin. Mice were male and 9–13 weeks old. Data are mean ± SD; each point represents one biologically independent mouse. For (a–e), $n = 6$ mice per group; three representative samples per group are shown in (d). Serum albumin concentration in (a) and body weight and tibial length in (e) were analysed by two-tailed Welch’s *t*-test. Muscle wet weights in (b) were analysed by repeated-measures two-way ANOVA followed by Šídák’s multiple-comparisons test, with limbs paired within mice; mean CSA in (c) and immunoblot quantifications in (d) were analysed by ordinary two-way ANOVA followed by Šídák’s multiple-comparisons test, with denervation and rMSA treatment as factors. CSA distributions show mouse-level percentages within each interval and were not subjected to an additional omnibus statistical test. Exact *P* values, interaction *P* values and multiplicity-adjusted *P* values are shown, as applicable. Scale bars, 50 μm.

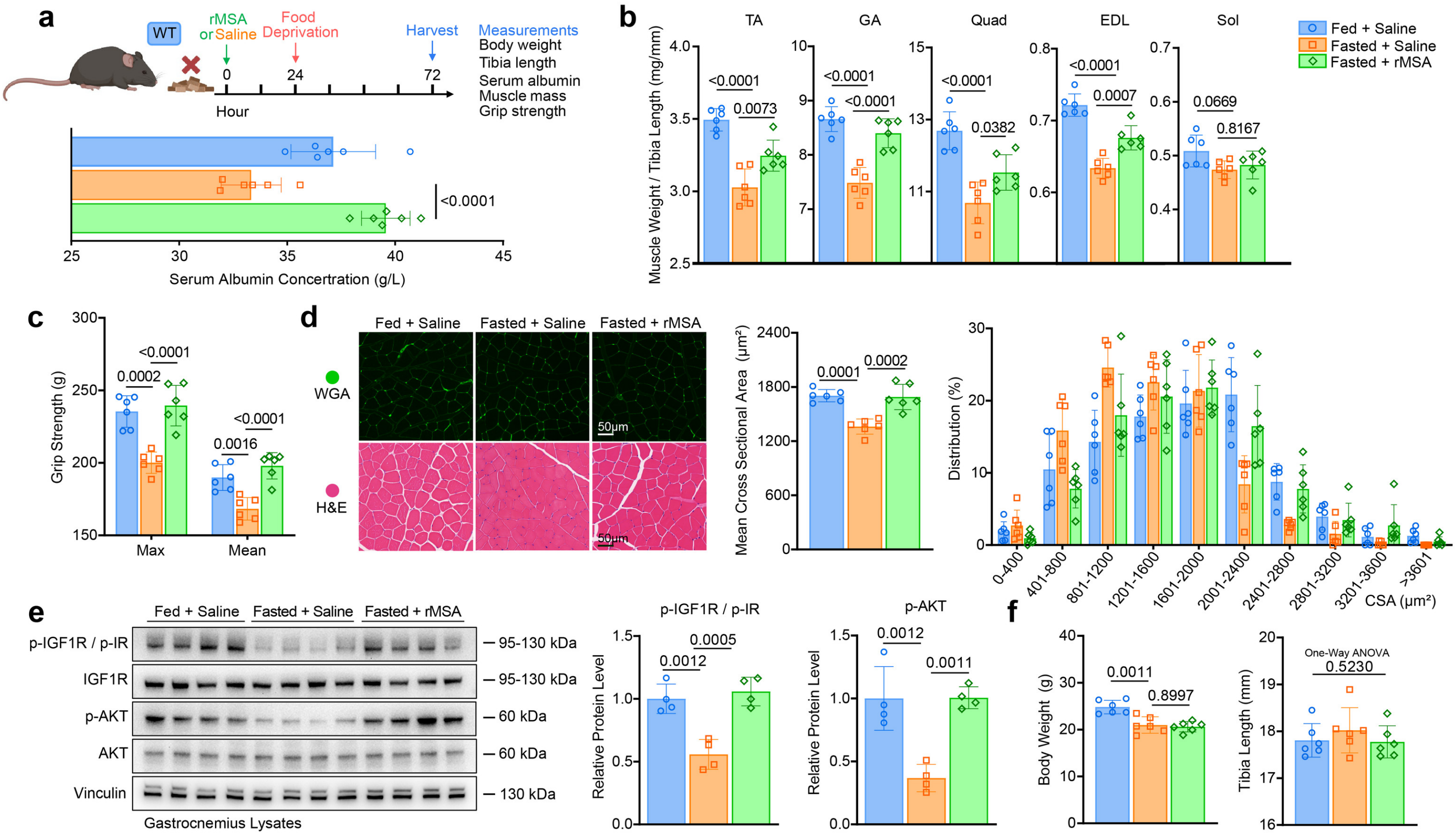


**Fig. S12.** Systemic albumin supplementation protects against fasting-induced skeletal muscle wasting. (a–f) Experimental design and endpoint serum albumin concentration (a), tibialis anterior (TA), gastrocnemius (GA), quadriceps (Quad), extensor digitorum longus (EDL) and soleus (Sol) weights normalised to tibial length (b), absolute maximum and mean four-limb grip strength (c), representative wheat germ agglutinin (WGA)- and haematoxylin and eosin (H&E)-stained GA sections, mean myofibre cross-sectional area (CSA) and CSA distribution (d), immunoblots and quantification of immunoreactivity for the phosphorylated forms of insulin-like growth factor 1 receptor and insulin receptor (p-IGF1R/p-IR) and phosphorylated AKT (p-AKT) (e), and body weight and tibial length (f) in fed wild-type (WT; C57BL/6J) mice receiving saline, fasted WT mice receiving saline and fasted WT mice receiving recombinant mouse serum albumin (rMSA). Tissues were collected after 48 h of food deprivation in the fasted groups, with fed controls collected at the corresponding time point. p-IGF1R/p-IR and p-AKT were normalised to total IGF1R and total AKT, respectively. Mice were male and 9–13 weeks old. Data are mean ± SD; each point represents one biologically independent mouse. For (a–d, f), $n = 6$ mice per group; for (e), $n = 4$ samples per group, with all analysed samples shown in the immunoblot. Quantitative data, except CSA distributions, were analysed by one-way ANOVA followed by Tukey’s multiple-comparisons test. CSA distributions show mouse-level percentages within each interval. Exact omnibus and multiplicity-adjusted $P$ values are shown. Scale bars, 50 μm (d).

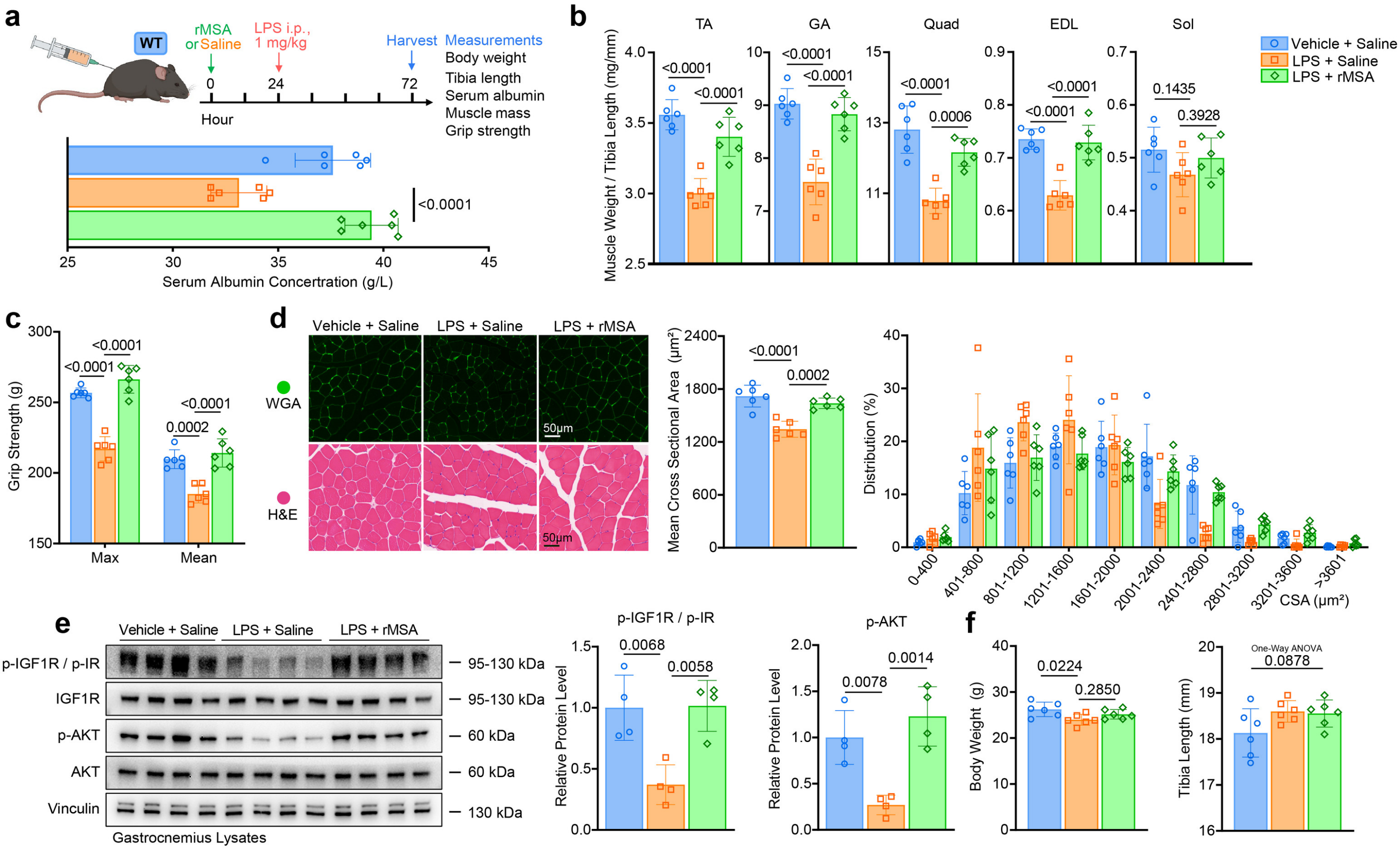


**Fig. S13.** Systemic albumin supplementation protects against lipopolysaccharide-induced skeletal muscle wasting. (a–f) Experimental design and endpoint serum albumin concentration (a), tibialis anterior (TA), gastrocnemius (GA), quadriceps (Quad), extensor digitorum longus (EDL) and soleus (Sol) weights normalised to tibial length (b), absolute maximum and mean four-limb grip strength (c), representative wheat germ agglutinin (WGA)- and haematoxylin and eosin (H&E)-stained GA sections, mean myofibre cross-sectional area (CSA) and CSA distribution (d), immunoblots and quantification of immunoreactivity for the phosphorylated forms of insulin-like growth factor 1 receptor and insulin receptor (p-IGF1R/p-IR) and phosphorylated AKT (p-AKT) (e), and body weight and tibial length (f) in vehicle-treated wild-type (WT; C57BL/6J) mice receiving saline, lipopolysaccharide (LPS)-treated WT mice receiving saline and LPS-treated WT mice receiving recombinant mouse serum albumin (rMSA). Tissues were collected 48 h after challenge with LPS (1 mg $kg^{-1}$, intraperitoneally) or vehicle. p-IGF1R/p-IR and p-AKT were normalised to total IGF1R and total AKT, respectively. Mice were male and 9–13 weeks old. Data are mean ± SD; each point represents one biologically independent mouse. For (a–d, f), $n = 6$ mice per group; for (e), $n = 4$ samples per group, with all analysed samples shown in the immunoblot. Quantitative data, except CSA distributions, were analysed by one-way ANOVA followed by Tukey’s multiple-comparisons test. CSA distributions show mouse-level percentages within each interval. Exact omnibus and multiplicity-adjusted $P$ values are shown. Scale bars, 50 μm (d).

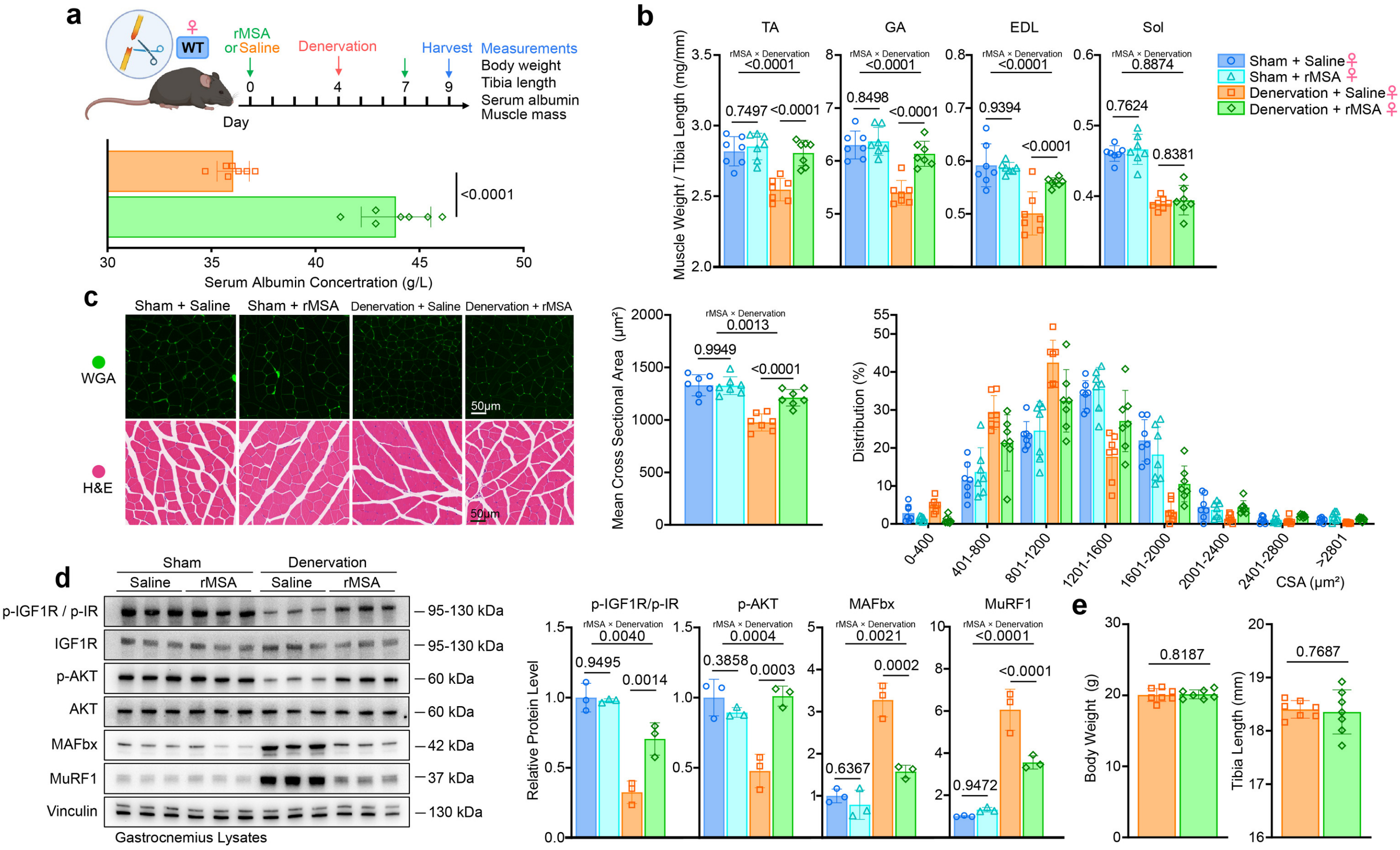


**Fig. S14.** Systemic albumin supplementation protects against denervation-induced skeletal muscle wasting in female mice. (a–e) Experimental design and endpoint serum albumin concentration (a), sham-operated and denervated tibialis anterior (TA), gastrocnemius (GA), extensor digitorum longus (EDL) and soleus (Sol) wet weights normalised to tibial length (b), representative wheat germ agglutinin (WGA)- and haematoxylin and eosin (H&E)-stained GA sections, mean myofibre cross-sectional area (CSA) and CSA distribution (c), immunoblots and quantification of immunoreactivity for the phosphorylated forms of insulin-like growth factor 1 receptor and insulin receptor (p-IGF1R/p-IR), phosphorylated AKT (p-AKT), muscle atrophy F-box protein (MAFbx) and muscle RING-finger protein 1 (MuRF1) (d), and body weight and tibial length (e) in female wild-type (WT) mice receiving saline or recombinant mouse serum albumin (rMSA). Saline or rMSA was administered intravenously on days 0 and 7, with unilateral sciatic denervation performed on day 4. Tissues were collected 5 days after denervation. p-IGF1R/p-IR and p-AKT were normalised to total IGF1R and total AKT, respectively; MAFbx and MuRF1 were normalised to Vinculin. Mice were female and 11–14 weeks old. Data are mean ± SD; each point represents one biologically independent mouse. For (a–c, e), $n = 7$ mice per group; for (d), $n = 3$ samples per group, with all analysed samples shown. Serum albumin concentration in (a) and body weight and tibial length in (e) were analysed by two-tailed Welch’s *t*-test. Muscle wet weights in (b) were analysed by repeated-measures two-way ANOVA followed by Šídák’s multiple-comparisons test, with limbs paired within mice. Mean CSA in (c) and immunoblot quantifications in (d) were analysed by ordinary two-way ANOVA followed by Šídák’s multiple-comparisons test. CSA distributions show mouse-level percentages within each interval. Exact *P* values, interaction *P* values and multiplicity-adjusted *P* values are shown, as applicable. Scale bars, 50 μm (c).

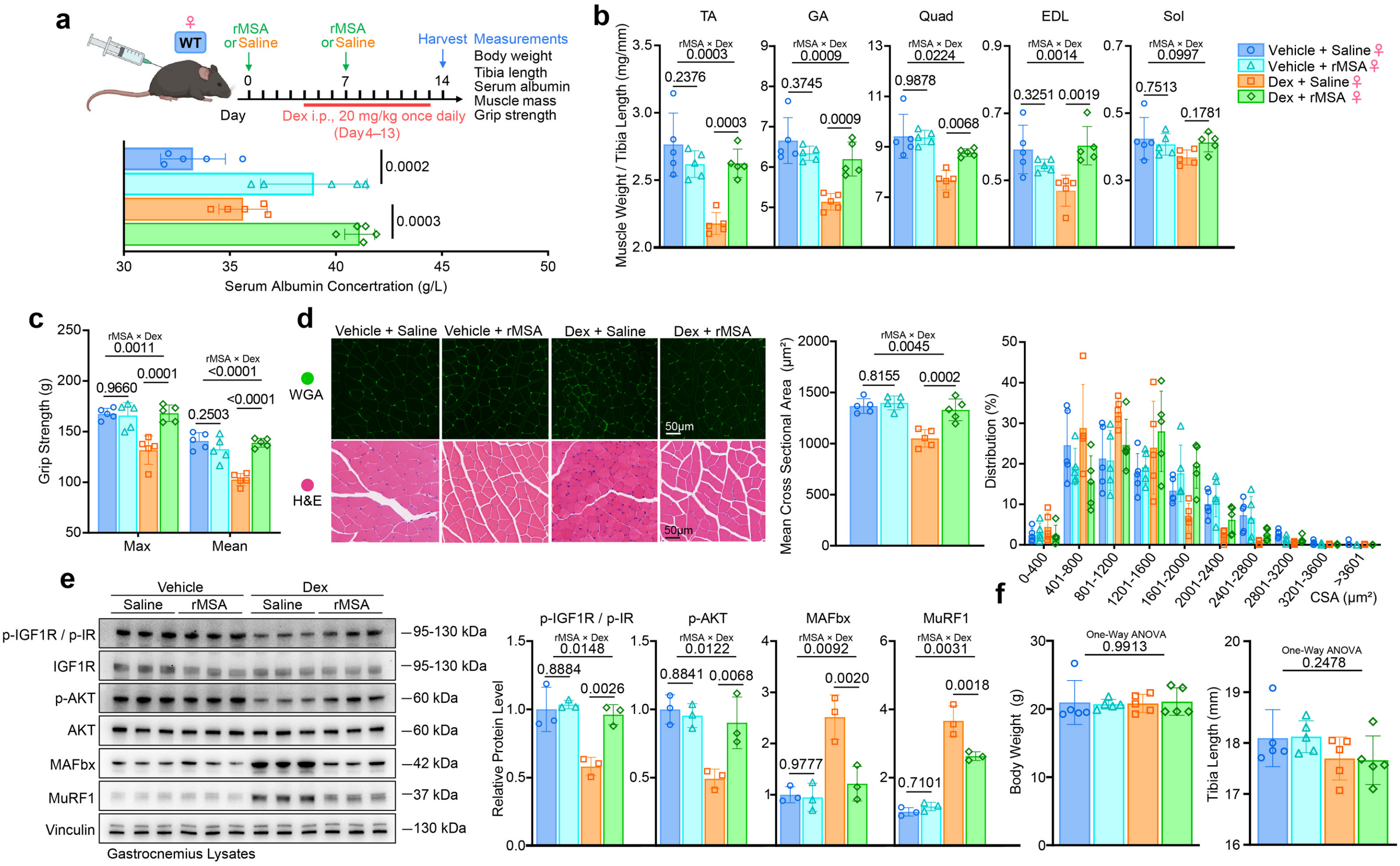


**Fig. S15.** Systemic albumin supplementation protects against dexamethasone-induced skeletal muscle wasting in female mice. (a–f) Experimental design and endpoint serum albumin concentration (a), tibialis anterior (TA), gastrocnemius (GA), quadriceps (Quad), extensor digitorum longus (EDL) and soleus (Sol) weights normalised to tibial length (b), absolute maximum and mean four-limb grip strength (c), representative wheat germ agglutinin (WGA)- and haematoxylin and eosin (H&E)-stained GA sections, mean myofibre cross-sectional area (CSA) and CSA distribution (d), immunoblots and quantification of immunoreactivity for the phosphorylated forms of insulin-like growth factor 1 receptor and insulin receptor (p-IGF1R/p-IR), phosphorylated AKT (p-AKT), muscle atrophy F-box protein (MAFbx) and muscle RING-finger protein 1 (MuRF1) (e), and body weight and tibial length (f) in vehicle- or dexamethasone (Dex)-treated female wild-type (WT) mice receiving saline or recombinant mouse serum albumin (rMSA). Tissues were collected after 10 days of Dex administration (20 mg $kg^{-1}$, intraperitoneally, once daily). p-IGF1R/p-IR and p-AKT were normalised to total IGF1R and total AKT, respectively; MAFbx and MuRF1 were normalised to Vinculin. Mice were female and 11–14 weeks old. Data are mean ± SD; each point represents one biologically independent mouse. For (a–d, f), $n = 5$ mice per group; for (e), $n = 3$ samples per group, with all analysed samples shown. Serum albumin concentration in (a) was analysed by one-way ANOVA followed by Tukey’s multiple-comparisons test. Mean CSA in (d) and quantitative data in (b, c, e) were analysed by ordinary two-way ANOVA followed by Šídák’s multiple-comparisons test. Body weight and tibial length in (f) were analysed by one-way ANOVA. CSA distributions show mouse-level percentages within each interval. Exact $P$ values, interaction $P$ values and multiplicity-adjusted $P$ values are shown, as applicable. Scale bars, 50 μm (d).

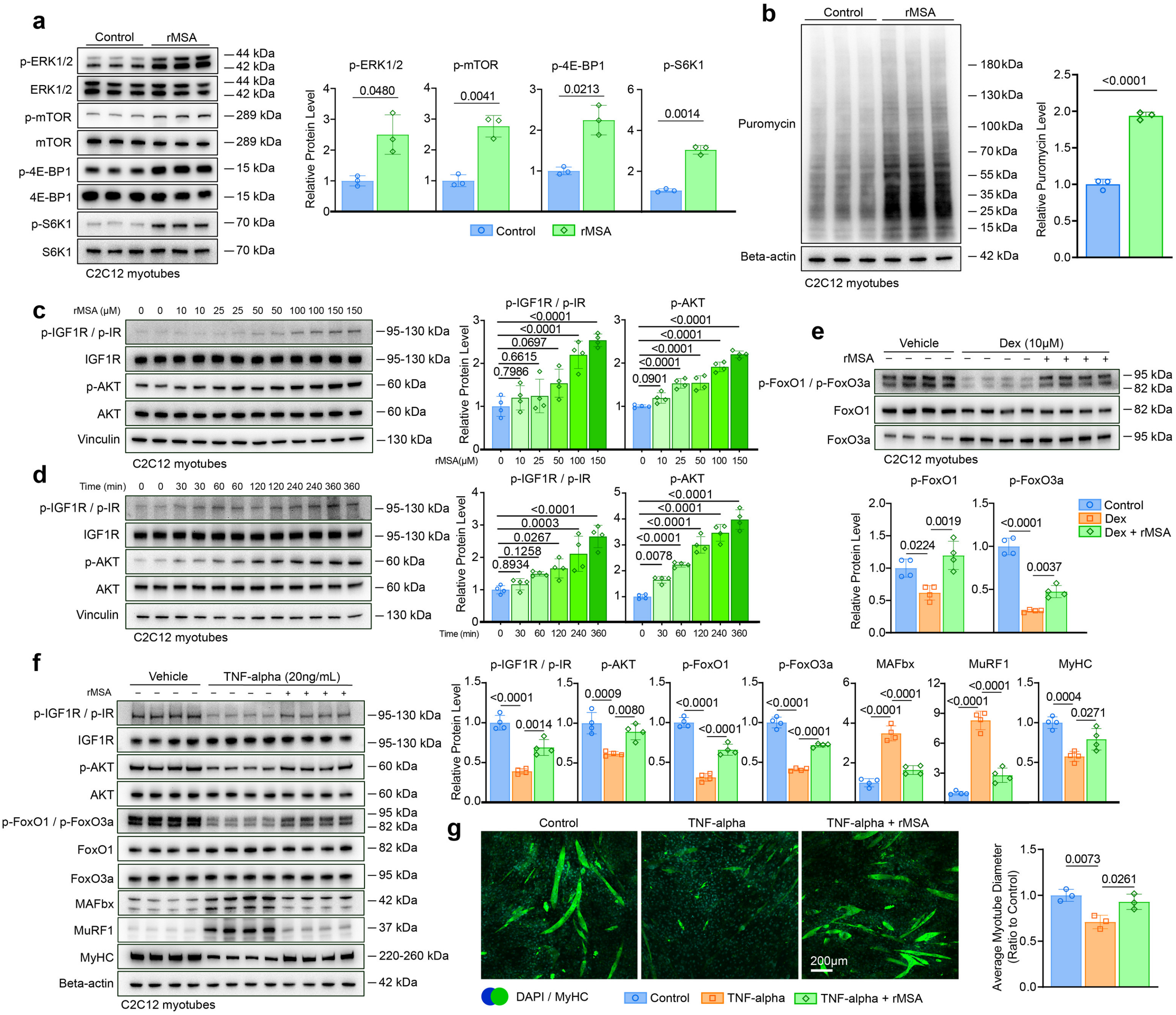


**Fig. S16.** Albumin enhances anabolic signalling and opposes atrophy in C2C12 myotubes. (a) Immunoblots and quantification of phosphorylated extracellular signal-regulated kinase 1/2 (p-ERK1/2), phosphorylated mechanistic target of rapamycin (p-mTOR), phosphorylated eukaryotic translation initiation factor 4E-binding protein 1 (p-4EBP1) and phosphorylated ribosomal protein S6 kinase 1 (p-S6K1) in control and recombinant mouse serum albumin (rMSA)-treated C2C12 myotubes. (b) Anti-puromycin immunoblot and quantification of puromycin incorporation in C2C12 myotubes treated with vehicle or rMSA. (c, d)

Immunoblots and quantification of immunoreactivity for the phosphorylated forms of insulin-like growth factor 1 receptor and insulin receptor (p-IGF1R/p-IR) and phosphorylated AKT (p-AKT) after increasing rMSA concentrations (c) or rMSA treatment for the indicated times (d). (e) Phosphorylated forkhead box O1 (p-FoxO1) and phosphorylated forkhead box O3a (p-FoxO3a) in control, dexamethasone (Dex) and Dex plus rMSA conditions. (f, g) Signalling and atrophy-related immunoblots (f), and representative myosin heavy chain (MyHC)/4′,6-diamidino-2-phenylindole (DAPI) staining and mean myotube diameter (g) in control, tumour necrosis factor-α (TNF-α; 20 ng $ml^{-1}$) and TNF-α plus rMSA conditions. TNF-α was applied for 24 h, with rMSA added during the final 4 h where indicated. Phosphorylated proteins were normalised to their corresponding total proteins; p-IGF1R/p-IR was normalised to total IGF1R, and muscle atrophy F-box protein (MAFbx) and muscle RING-finger protein 1 (MuRF1) and MyHC were normalised to beta-actin. Puromycin was normalised to beta-actin in (b). Data are mean ± SD; each point represents one independent culture experiment; imaging data are experiment-level means across analysed fields and myotubes. For (a, g), $n = 3$ independent experiments; for (b), $n = 3$ independent experiments per condition; for (c–f), $n = 4$ independent experiments. Two representative samples per condition are shown in the immunoblots in (c, d); all analysed samples are shown in the other immunoblots in (a, e, f). Data in (a, b) were analysed by two-tailed Welch’s *t*-test. Data in (c, d) were analysed by one-way ANOVA followed by Dunnett’s multiple-comparisons test, with each concentration or time point compared with the corresponding 0 μM or 0 min control, respectively. Data in (e–g) were analysed by one-way ANOVA followed by Tukey’s multiple-comparisons test. Exact *P* values, interaction *P* values and multiplicity-adjusted *P* values are shown, as applicable. Scale bar, 200 μm (g).

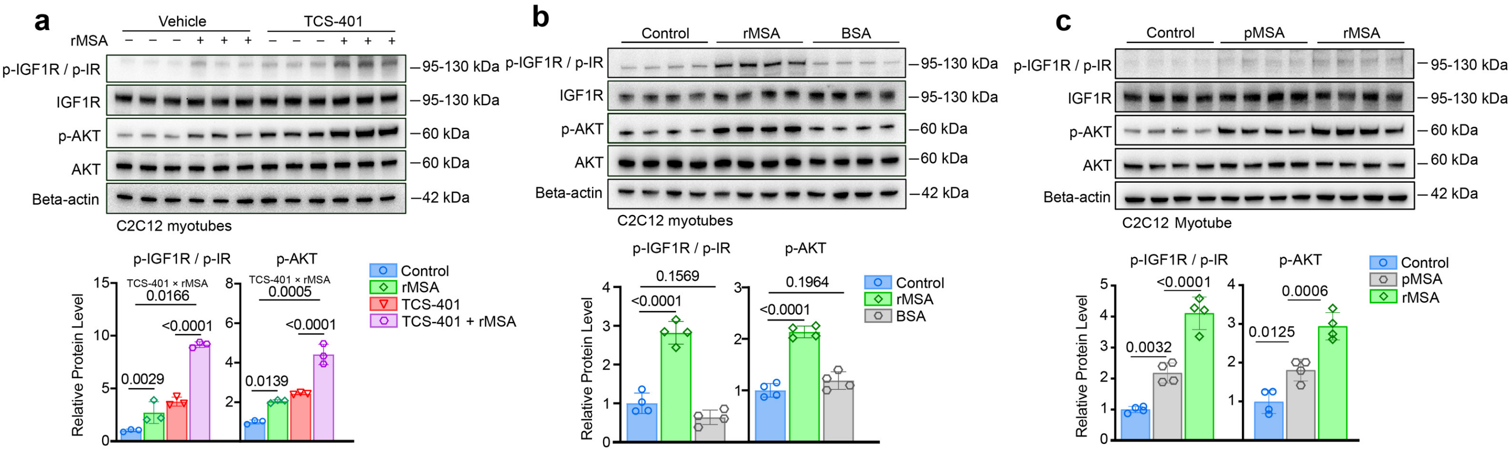


**Fig. S17.** Albumin-dependent IGF/insulin receptor-associated signalling in C2C12 myotubes. (a) Immunoblots and quantification of immunoreactivity for the phosphorylated forms of insulin-like growth factor 1 receptor and insulin receptor (p-IGF1R/p-IR) and phosphorylated AKT (p-AKT) after protein tyrosine phosphatase 1B (PTP1B) inhibition with TCS-401 (1 μM), with or without recombinant mouse serum albumin (rMSA). (b) Immunoblots and quantification of p-IGF1R/p-IR and p-AKT after rMSA or bovine serum albumin (BSA) at matched concentrations. (c) Representative immunoblots and quantification of immunoreactivity for p-IGF1R/p-IR and p-AKT in control C2C12 myotubes and myotubes treated with plasma-derived mouse serum albumin (pMSA) or rMSA (150 μM each) for 4 h. In (a–c), p-IGF1R/p-IR and p-AKT were normalised to total IGF1R and total AKT, respectively. Data are mean ± SD, and each point represents one independent culture experiment. For (a), $n = 3$ independent experiments per group. For (b, c), $n = 4$ independent experiments per group. All analysed samples are shown in the immunoblots in (a, b). Data in (a) were analysed by two-way ANOVA followed by Šídák’s multiple-comparisons test. Data in (b, c) were analysed by one-way ANOVA followed by Tukey’s multiple-comparisons test. Exact *P* values, interaction *P* values and multiplicity-adjusted *P* values are shown, as applicable.

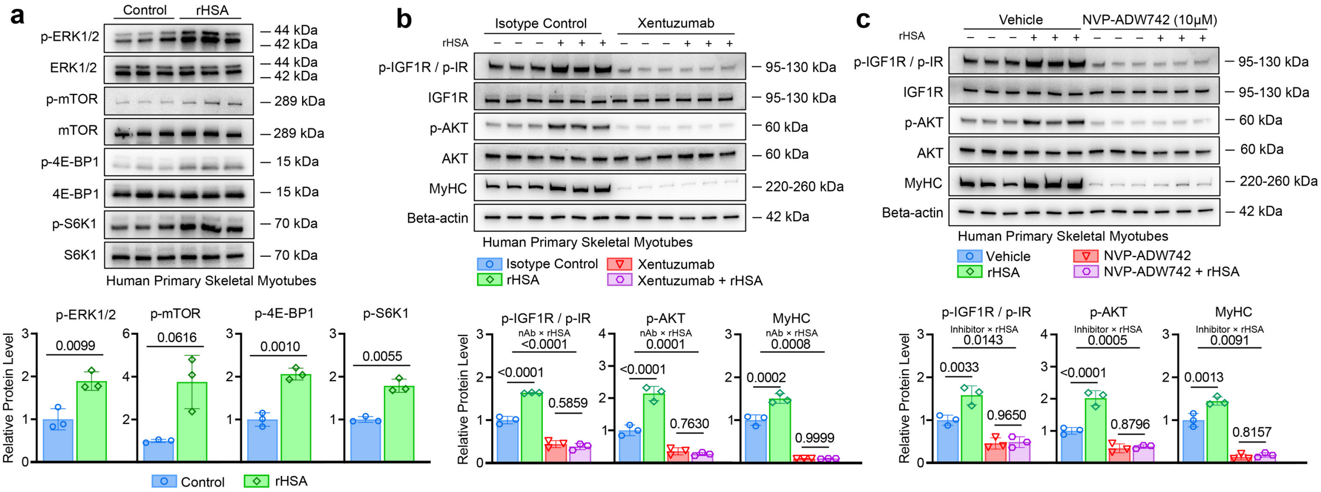



**Fig. S18.** Albumin-dependent signalling in human primary skeletal myotubes. (a) Immunoblots and quantification of phosphorylated extracellular signal-regulated kinase 1/2 (p-ERK1/2), phosphorylated mechanistic target of rapamycin (p-mTOR), phosphorylated eukaryotic translation initiation factor 4E-binding protein 1 (p-4EBP1) and phosphorylated ribosomal protein S6 kinase 1 (p-S6K1) after recombinant human serum albumin (rHSA) treatment. (b, c) Immunoblots and quantification of immunoreactivity for the phosphorylated forms of insulin-like growth factor 1 receptor and insulin receptor (p-IGF1R/p-IR) and phosphorylated AKT (p-AKT) and myosin heavy chain (MyHC) after insulin-like growth factor ligand neutralisation with xentuzumab (b) or insulin-like growth factor 1 receptor (IGF1R) inhibition with NVP-ADW742 (c), with or without rHSA. Phosphorylated proteins were normalised to their corresponding total proteins; p-IGF1R/p-IR was normalised to total IGF1R, and MyHC was normalised to beta-actin. Data are mean ± SD; each point represents one independent culture experiment. For (a–c), $n = 3$ independent experiments. All analysed samples are shown in the immunoblots. Data in (a) were analysed by two-tailed Welch’s *t*-test; data in (b, c) by two-way ANOVA followed by Šídák’s multiple-comparisons test. Exact *P* values, interaction *P* values and multiplicity-adjusted *P* values are shown, as applicable.

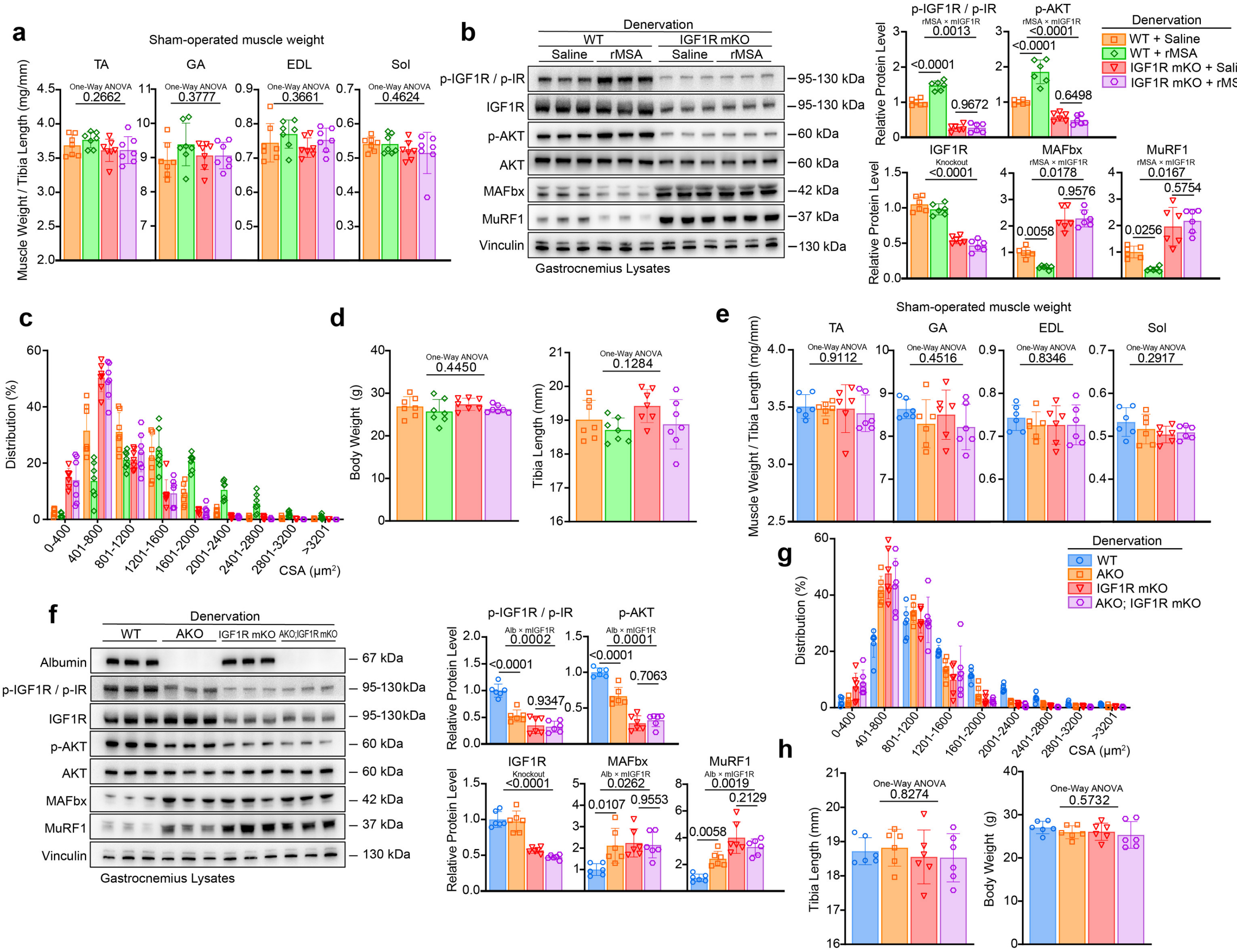


**Fig. S19.** Muscle IGF1R is required for albumin-dependent protection after denervation. (a–d) Sham-operated tibialis anterior (TA), gastrocnemius (GA), extensor digitorum longus (EDL) and soleus (Sol) wet weights normalised to tibial length (a), representative immunoblots and quantification of immunoreactivity for the phosphorylated forms of insulin-like growth factor 1 receptor and insulin receptor (p-IGF1R/p-IR) and phosphorylated AKT (p-AKT), total insulin-like growth factor 1 receptor (IGF1R), and muscle atrophy F-box protein (MAFbx) and muscle RING-finger protein 1 (MuRF1) in denervated GA lysates (b), denervated GA myofibre cross-sectional area (CSA) distribution (c), and body weight and tibial length (d) in wild-type (WT; $Igf1r^{wt/wt}$) and skeletal muscle-specific IGF1R-knockout (IGF1R mKO; $Igf1r^{fl/fl}$) mice receiving intravenous saline or recombinant mouse serum albumin (rMSA), corresponding to Fig. 5i–k. (e–h) Sham-operated TA, GA, EDL and Sol wet weights normalised to tibial length (e), representative GA immunoblots for albumin, p-IGF1R/p-IR, total IGF1R, p-AKT, MAFbx and MuRF1, with quantification of all targets except albumin (f), denervated GA myofibre CSA distribution (g), and body weight and tibial length (h) in WT ($Alb^{+/+}$ $Igf1r^{\mathrm{wt/wt}}$), constitutive albumin-knockout (AKO; $Alb^{-/-}$ $Igf1r^{\mathrm{wt/wt}}$), IGF1R mKO ($Alb^{+/+}$ $Igf1r^{\mathrm{fl/fl}}$) and combined AKO; IGF1R mKO ($Alb^{-/-}$ $Igf1r^{\mathrm{fl/fl}}$) mice after denervation, corresponding to Fig. 5l–n. p-IGF1R/p-IR and total IGF1R were normalised to Vinculin, p-AKT was normalised to total AKT, and MAFbx and MuRF1 were normalised to Vinculin. Mice were male and 6–8 weeks old at MyoAAV2A-ACTA1-iCre administration. Data are mean ± SD; each point represents one biologically independent mouse. For (a, c, d), $n = 7$ mice per group; for (b), $n = 6$ mice per group, with three representative samples per group shown; for (e–h), $n = 6$ mice per group, with three representative samples per group shown in (f). Data in (a, d, e, h) were analysed by one-way ANOVA followed by Tukey’s multiple-comparisons test. Immunoblot quantifications in (b) were analysed by two-way ANOVA followed by Šídák’s multiple-comparisons test, with rMSA treatment and muscle IGF1R status as factors. Data in (f) were analysed similarly, with albumin status and muscle IGF1R status as factors. Myofibre CSA distributions in (c, g) show the percentage of fibres within each CSA interval calculated for each mouse. Exact omnibus or interaction $P$ values and multiplicity-adjusted $P$ values are shown, as applicable.

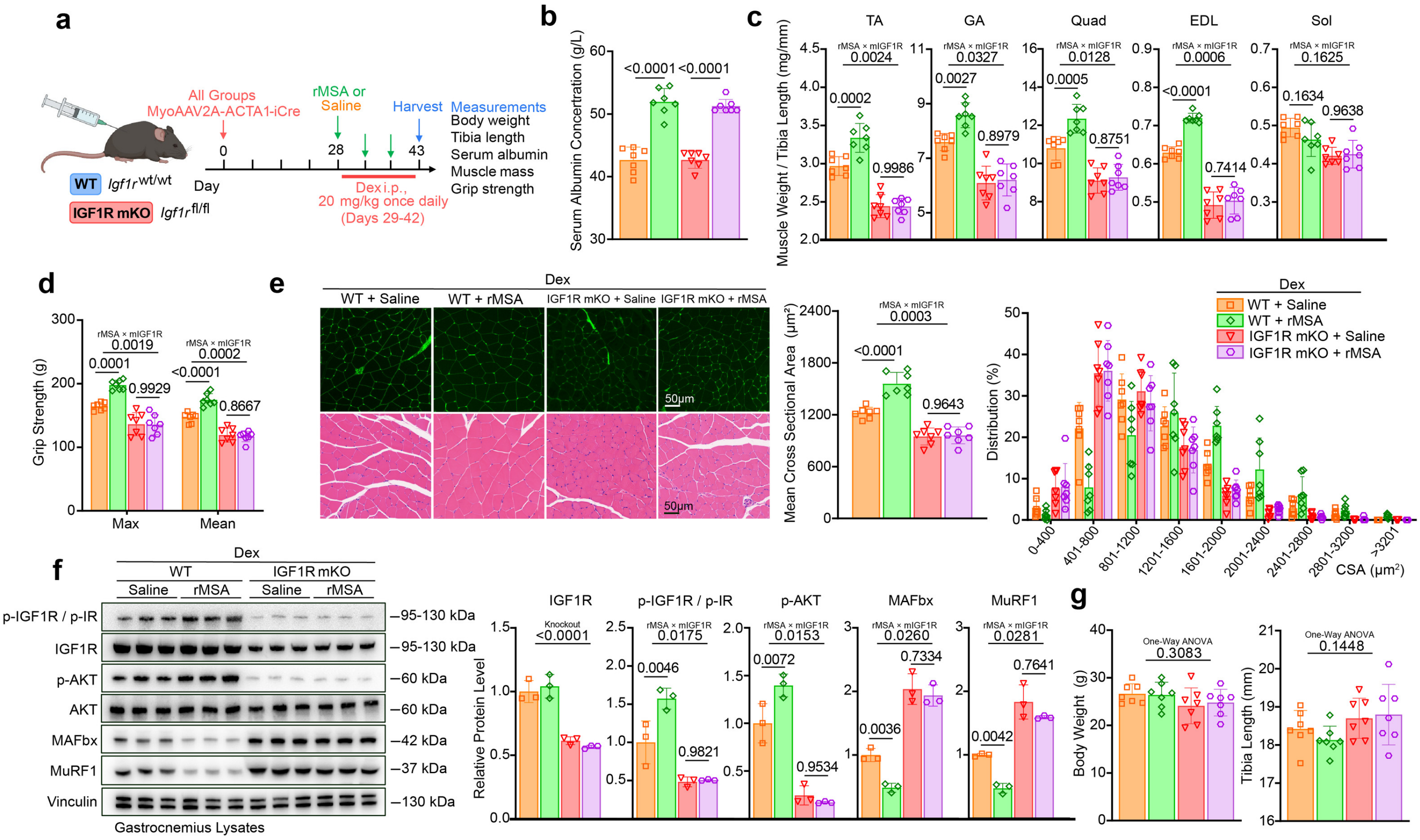


**Fig. S20.** Muscle IGF1R is required for albumin-dependent protection during dexamethasone treatment. (a) Experimental design in dexamethasone (Dex)-treated wild-type (WT; $Igf1r^{\mathrm{wt/wt}}$) and skeletal muscle-specific insulin-like growth factor 1 receptor-knockout (IGF1R mKO; $Igf1r^{\mathrm{fl/fl}}$) mice receiving intravenous saline or recombinant mouse serum albumin (rMSA). Dex was administered intraperitoneally at 20 mg $\mathrm{kg}^{-1}$ once daily on days 29–42, and tissues were collected on day 43. (b–g) Endpoint serum albumin concentration (b), tibialis anterior (TA), gastrocnemius (GA), quadriceps (Quad), extensor digitorum longus (EDL) and soleus (Sol) wet weights normalised to tibial length (c), absolute maximum and mean four-limb grip strength (d), representative wheat germ agglutinin (WGA)- and haematoxylin and eosin (H&E)-stained GA sections, mean myofibre cross-sectional area (CSA) and CSA distribution (e), representative immunoblots and quantification of immunoreactivity for the phosphorylated forms of insulin-like growth factor 1 receptor and insulin receptor (p-IGF1R/p-IR), phosphorylated AKT (p-AKT), muscle atrophy F-box protein (MAFbx) and muscle RING-finger protein 1 (MuRF1), with total IGF1R also quantified in GA lysates (f), and body weight and tibial length (g). p-IGF1R/p-IR and total IGF1R were normalised to Vinculin, p-AKT was normalised to total AKT, and MAFbx and MuRF1 were normalised to Vinculin. Mice were male and 6–8 weeks old at MyoAAV2A-ACTA1-iCre administration. Data are mean ± SD; each point represents one biologically independent mouse. For (b–e, g), $n = 7$ mice per group; for (f), $n = 3$ mice per group, with all samples shown. Data in (b, g) were analysed by one-way ANOVA followed by Tukey’s multiple-comparisons test. Muscle wet weights in (c), grip strength in (d), mean myofibre CSA in (e) and immunoblot quantifications in (f) were analysed by two-way ANOVA followed by Šídák’s multiple-comparisons test, with rMSA treatment and muscle IGF1R status as factors. Myofibre CSA distributions in (e) show the percentage of fibres within each CSA interval calculated for each mouse. Exact omnibus or interaction $P$ values and multiplicity-adjusted $P$ values are shown, as applicable. Scale bars, 50 μm (e).

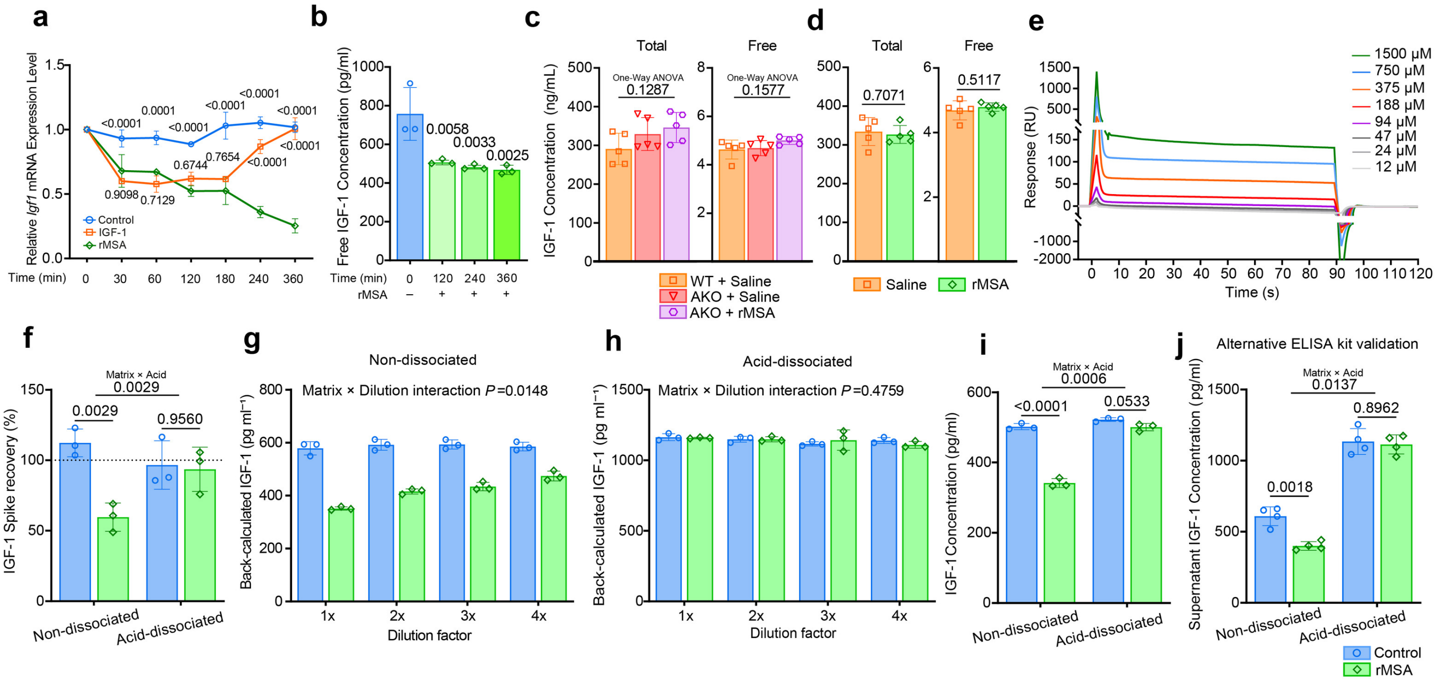


**Fig. S21.** Analytical characterisation of albumin–IGF-1 association and assay-defined free IGF-1. (a) Relative *Igf1* mRNA expression in differentiated C2C12 myotubes at the indicated times after treatment with vehicle (Control), insulin-like growth factor 1 (IGF-1) or recombinant mouse serum albumin (rMSA). (b) Assay-defined free IGF-1 concentration in culture supernatants before rMSA addition (0-min control) and at the indicated times after addition. (c) Total and assay-defined free serum IGF-1 concentrations in wild-type (WT; $Alb^{+/+}$) mice receiving saline, constitutive albumin-knockout (AKO; $Alb^{-/-}$) mice receiving saline, and AKO mice receiving rMSA. (d) Total and assay-defined free serum IGF-1 concentrations in WT mice receiving saline or rMSA. (e) Surface plasmon resonance (SPR) sensorgrams showing the reversible interaction between rMSA and immobilised IGF-1 at the indicated analyte concentrations. (f) IGF-1 spike recovery in control and rMSA-containing samples measured under non-dissociated and acid-dissociated conditions. The dotted line indicates 100% recovery. (g, h) Back-calculated IGF-1 concentrations across serial dilutions of control and rMSA-containing samples under non-dissociated (g) and acid-dissociated (h) conditions. (i) IGF-1 concentrations in cell-free medium containing recombinant IGF-1 with or without rMSA, measured under non-dissociated and acid-dissociated conditions. (j) IGF-1 concentrations in culture supernatants measured using an alternative enzyme-linked immunosorbent assay (ELISA) kit. Quantitative data are mean ± SD. For (a, b, f–j), each point represents one independent experiment; for (c, d), each point represents one biologically independent mouse. For (a, b), $n = 3$ independent experiments; for (c, d), $n = 5$ mice per group; for (f–i), $n = 3$ independent experiments per condition; for (j), $n = 4$ independent experiments per condition. Data in (a) were analysed by ordinary two-way ANOVA followed by Šídák’s multiple-comparisons test; data in (b) by one-way ANOVA followed by Dunnett’s multiple-comparisons test, with each time point compared with the 0-min control; data in (c) by one-way ANOVA followed by Tukey’s multiple-comparisons test; and data in (d) by two-tailed Welch’s $t$-test. Data in (f, i, j) were analysed by ordinary two-way ANOVA followed by Šídák’s multiple-comparisons test, with matrix and acid dissociation as factors. Data in (g) and (h) were analysed separately by ordinary two-way ANOVA, with matrix and dilution factor as factors. Exact unadjusted $P$ values, omnibus or interaction $P$ values and multiplicity-adjusted $P$ values are shown, as applicable.

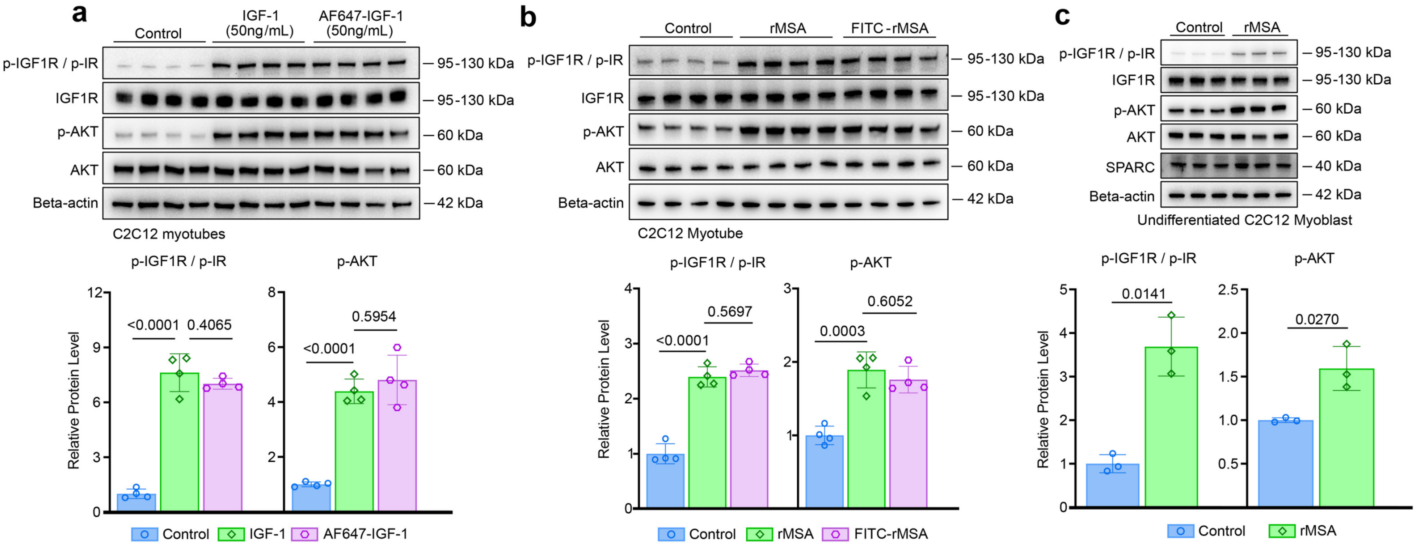


**Fig. S22.** Signalling activity of fluorescently labelled IGF-1 and albumin, and response to albumin in undifferentiated myoblasts. (a) Immunoblots and quantification of immunoreactivity for the phosphorylated forms of insulin-like growth factor 1 receptor and insulin receptor (p-IGF1R/p-IR) and phosphorylated AKT (p-AKT), showing that Alexa Fluor 647-labelled insulin-like growth factor 1 (AF647–IGF-1) retains signalling activity comparable to unlabelled IGF-1 in differentiated C2C12 myotubes, with both ligands administered at 50 ng $ml^{-1}$. (b) Immunoblots and quantification of p-IGF1R/p-IR and p-AKT in C2C12 myotubes treated with vehicle, recombinant mouse serum albumin (rMSA) or fluorescein isothiocyanate (FITC)-labelled rMSA (FITC–rMSA). (c) Immunoblots of p-IGF1R/p-IR, total insulin-like growth factor 1 receptor (IGF1R), p-AKT, total AKT and secreted protein acidic and rich in cysteine (SPARC), with quantification of p-IGF1R/p-IR and p-AKT, in undifferentiated C2C12 myoblasts treated with vehicle or rMSA. p-IGF1R/p-IR and p-AKT were normalised to total IGF1R and total AKT, respectively. Data are mean ± SD. Each point represents one independent experiment. For (a, b), $n = 4$ independent experiments per condition; for (c), $n = 3$. Data in (a, b) were analysed by one-way ANOVA followed by Tukey’s multiple-comparisons test and those in (c) by two-tailed Welch’s t-test. Exact unadjusted, omnibus and multiplicity-adjusted P values are shown, as applicable.

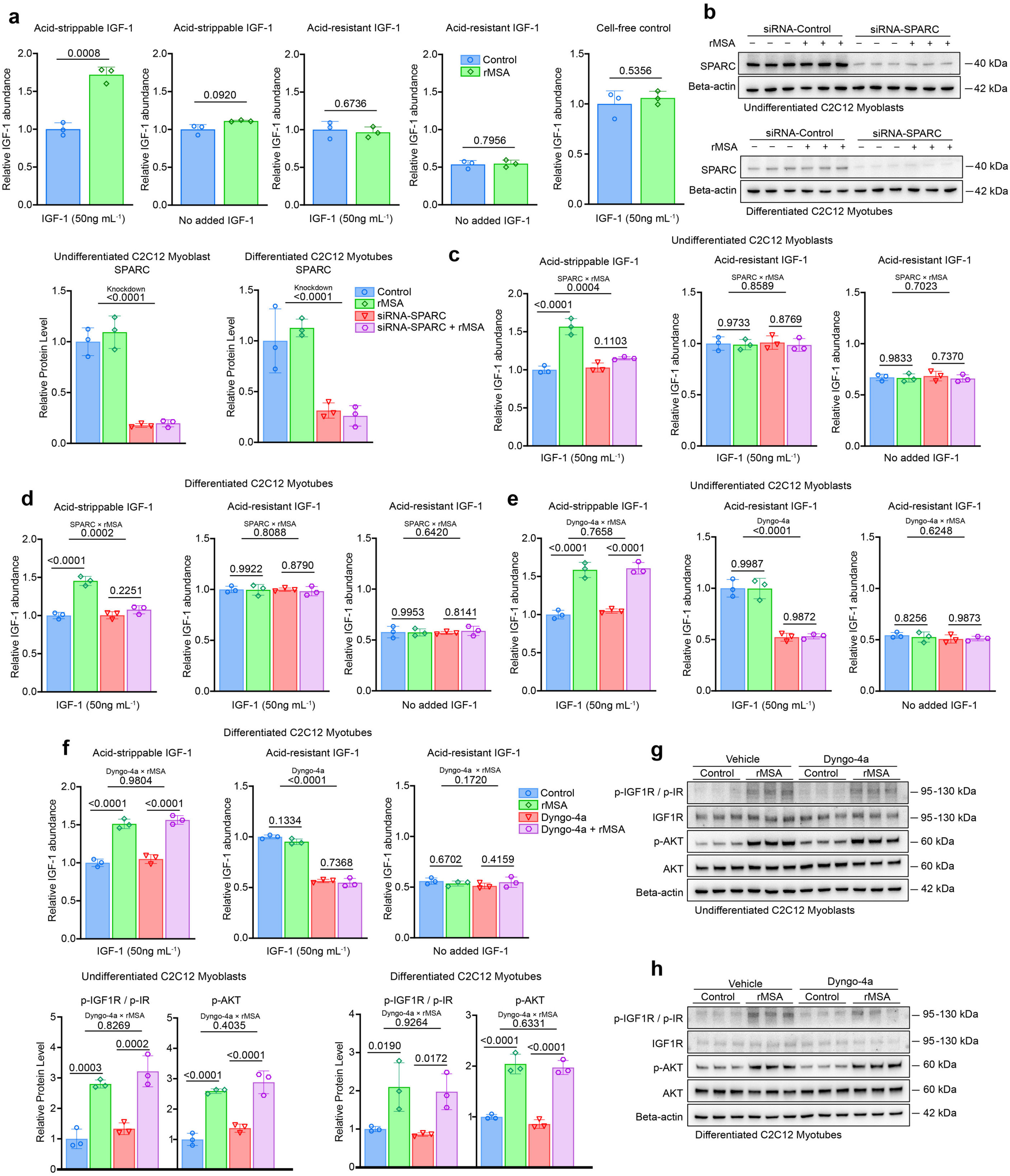


**Fig. S23.** Biochemical and pharmacological validation of SPARC-associated albumin-dependent IGF-1 enrichment and signalling. (a) Relative insulin-like growth factor 1 (IGF-1) abundance in acid-strippable and acid-resistant fractions from undifferentiated C2C12

myoblasts treated with or without recombinant mouse serum albumin (rMSA; 150 μM), in the presence or absence of exogenous IGF-1 (50 ng $ml^{-1}$). Cell-free controls containing IGF-1 with or without rMSA are also shown. Acid-strippable IGF-1 was recovered by cold acid washing, whereas acid-resistant cell-associated IGF-1 was measured in cell lysates collected after acid stripping. (b) Representative immunoblots and quantification of secreted protein acidic and rich in cysteine (SPARC) in control small interfering RNA (siRNA)- or SPARC siRNA-transfected undifferentiated C2C12 myoblasts and differentiated myotubes treated with or without rMSA. (c, d) Relative acid-strippable and acid-resistant IGF-1 abundance in control siRNA- or SPARC siRNA-transfected undifferentiated C2C12 myoblasts (c) and differentiated myotubes (d) treated with or without rMSA in the presence of exogenous IGF-1 (50 ng $ml^{-1}$). Corresponding acid-resistant IGF-1 measurements in cultures without exogenously added IGF-1 are also shown. (e, f) Relative acid-strippable and acid-resistant IGF-1 abundance in undifferentiated C2C12 myoblasts (e) and differentiated myotubes (f) treated with vehicle or Dyngo-4a, with or without rMSA, in the presence of exogenous IGF-1 (50 ng $ml^{-1}$). Corresponding acid-resistant IGF-1 measurements in cultures without exogenously added IGF-1 are also shown. (g, h) Representative immunoblots and quantification of immunoreactivity for the phosphorylated forms of insulin-like growth factor 1 receptor and insulin receptor (p-IGF1R/p-IR) and phosphorylated AKT (p-AKT) in undifferentiated C2C12 myoblasts (g) and differentiated myotubes (h) treated with vehicle or Dyngo-4a, with or without rMSA, in the presence of exogenous IGF-1 (50 ng $ml^{-1}$). Cells were pretreated with Dyngo-4a (80 μM) or vehicle for 30 min. Cells in (e, f) were collected 15 min after treatment, and parallel cultures in (g, h) were collected after 4 h without acid stripping. For immunoblot analyses, SPARC was normalised to beta-actin, whereas p-IGF1R/p-IR and p-AKT were normalised to total IGF1R and total AKT, respectively. For enzyme-linked immunosorbent assay (ELISA) analyses in (a), acid-strippable IGF-1 abundance and cell-free measurements were normalised to the corresponding rMSA-untreated control within each experimental condition. For (c–f), acid-strippable IGF-1 abundance was normalised to the mean of the corresponding control siRNA or vehicle group without rMSA. Acid-resistant IGF-1 measurements with and without exogenous IGF-1 in (a, c–f) were normalised to a common reference, defined as the mean acid-resistant IGF-1 abundance in the corresponding control group treated with exogenous IGF-1 but without rMSA (control siRNA or vehicle, where applicable), separately for each cell model and experimental dataset. Data are mean ± SD; each point represents one independent experimental replicate. For (a–h), $n = 3$ independent experiments per condition. Data in (a) were analysed by two-tailed Welch’s *t*-test. Data in (b–d) were analysed by ordinary two-way ANOVA followed by Šídák’s multiple-comparisons test, with SPARC depletion and rMSA treatment as factors. Data in (e–h) were analysed by ordinary two-way ANOVA followed by Šídák’s multiple-comparisons test, with Dyngo-4a and rMSA treatment as factors. Exact unadjusted, main-effect or interaction *P* values and multiplicity-adjusted *P* values are shown, as applicable.

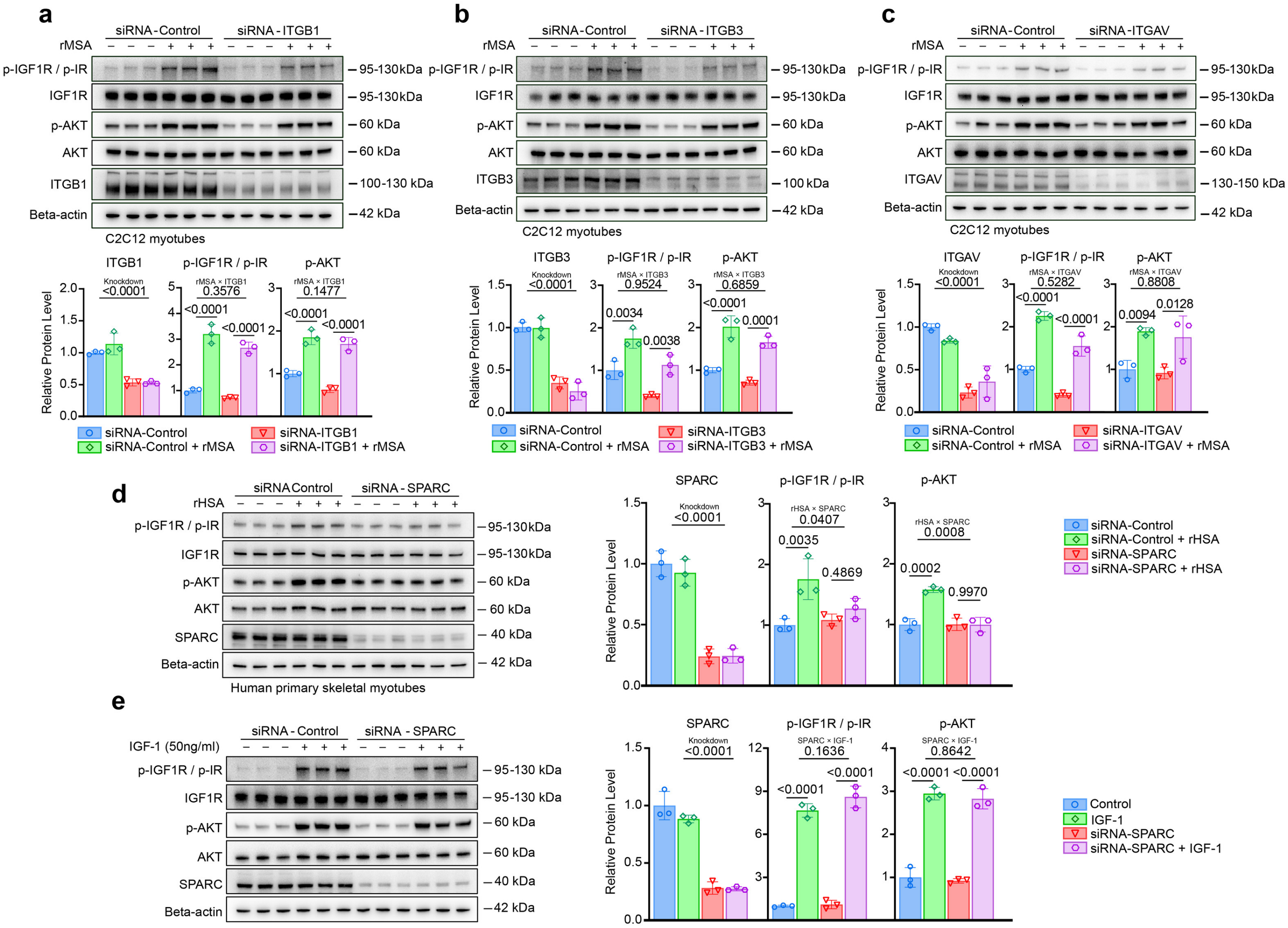


**Fig. S24.** Integrin and SPARC knockdown in albumin-associated and direct IGF-1 signalling assays. (a–c) Immunoblots and quantification of immunoreactivity for the phosphorylated forms of insulin-like growth factor 1 receptor and insulin receptor (p-IGF1R/p-IR) and phosphorylated AKT (p-AKT), together with validation of small interfering RNA (siRNA)-mediated knockdown of integrin beta 1 (ITGB1) (a), integrin beta 3 (ITGB3) (b) or integrin alpha V (ITGAV) (c), in differentiated C2C12 myotubes treated with vehicle or recombinant mouse serum albumin (rMSA). (d) Corresponding immunoblots and quantification in human primary skeletal myotubes transfected with control siRNA or siRNA targeting secreted protein acidic and rich in cysteine (SPARC) and treated with vehicle or recombinant human serum albumin (rHSA). (e) Immunoblots and quantification of p-IGF1R/p-IR, p-AKT and

SPARC in control siRNA- or SPARC siRNA-transfected C2C12 myotubes treated with vehicle or recombinant insulin-like growth factor 1 (IGF-1; 50 ng $ml^{-1}$). p-IGF1R/p-IR and p-AKT were normalised to total IGF1R and total AKT, respectively. In (e), SPARC was normalised to beta-actin. Data are mean ± SD; each point represents one independent experiment. For (a–d), $n = 3$ independent experiments; for (e), $n = 3$ independent experiments per condition. Data in (a–d) were analysed by ordinary two-way ANOVA followed by Šídák’s multiple-comparisons test. In (e), SPARC abundance was analysed by one-way ANOVA followed by Tukey’s multiple-comparisons test, and p-IGF1R/p-IR and p-AKT were analysed by ordinary two-way ANOVA followed by Šídák’s multiple-comparisons test, with SPARC depletion and IGF-1 treatment as factors. Exact unadjusted $P$ values, omnibus or interaction $P$ values and multiplicity-adjusted $P$ values are shown, as applicable.

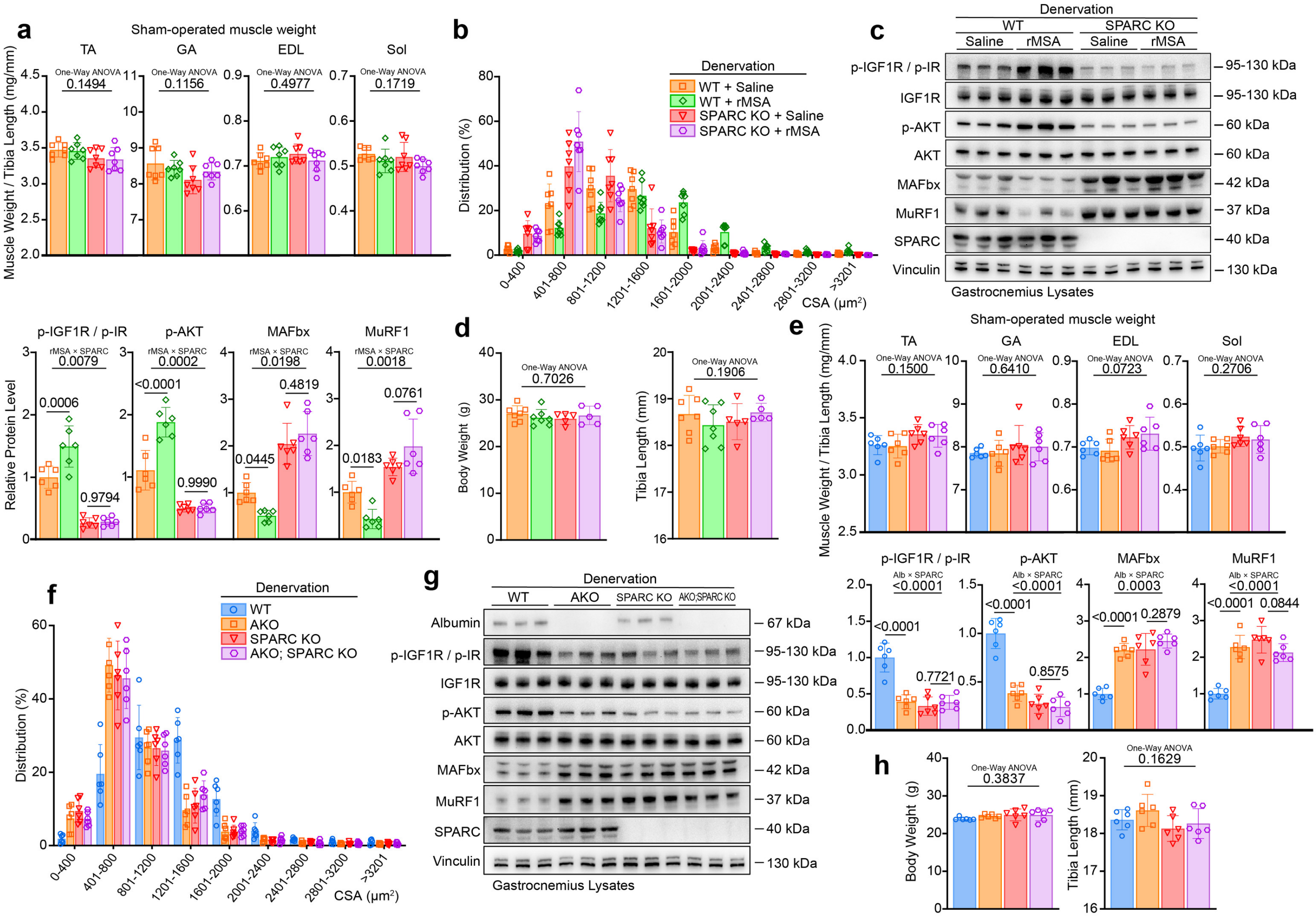


**Fig. S25.** SPARC is required for albumin-dependent skeletal muscle protection after denervation. (a–d) Sham-operated tibialis anterior (TA), gastrocnemius (GA), extensor digitorum longus (EDL) and soleus (Sol) wet weights normalised to tibial length (a), denervated GA myofibre cross-sectional area (CSA) distribution (b), immunoblots and quantification of immunoreactivity for the phosphorylated forms of insulin-like growth factor 1 receptor and insulin receptor (p-IGF1R/p-IR), phosphorylated AKT (p-AKT), muscle atrophy F-box protein (MAFbx) and muscle RING-finger protein 1 (MuRF1) (c), and body weight and tibial length (d) in wild-type (WT; $Sparc^{+/+}$) and global secreted protein acidic and rich in cysteine-knockout (SPARC KO; $Sparc^{-/-}$) mice receiving saline or recombinant mouse serum albumin (rMSA) before and after unilateral sciatic denervation. (e–h) Sham-operated TA, GA, EDL and Sol wet weights normalised to tibial length (e), denervated GA myofibre CSA distribution (f), immunoblots and quantification of p-IGF1R/p-IR, p-AKT, MAFbx and MuRF1 (g), and body weight and tibial length (h) in WT ($Alb^{+/+}$ $Sparc^{+/+}$), constitutive albumin-knockout (AKO; $Alb^{-/-}$ $Sparc^{+/+}$), SPARC KO ($Alb^{+/+}$ $Sparc^{-/-}$) and combined AKO; SPARC KO ($Alb^{-/-}$ $Sparc^{-/-}$) mice after unilateral sciatic denervation. Immunoblots of SPARC (c) and albumin and SPARC (g) are included to validate the corresponding protein deficiencies. p-IGF1R/p-IR and p-AKT were normalised to total IGF1R and total AKT, respectively; MAFbx and MuRF1 were normalised to Vinculin. Data are mean ± SD; each point represents one biologically independent mouse. For (a, b, d), $n = 7$ mice per group; for (c), $n = 6$ mice per group, with three representative samples per group shown. For (e–h), $n = 6$ mice per group; in (g), three representative samples per group are shown. Data in (a, d, e, h) were analysed by one-way ANOVA followed by Tukey’s multiple-comparisons test. Quantitative data in (c) were analysed by ordinary two-way ANOVA followed by Šídák’s multiple-comparisons test, with rMSA treatment and SPARC status as factors; data in (g) were analysed similarly, with albumin status and SPARC status as factors. CSA distributions in (b, f) show mouse-level percentages within each interval. Exact omnibus or interaction and multiplicity-adjusted $P$ values are shown, as applicable.

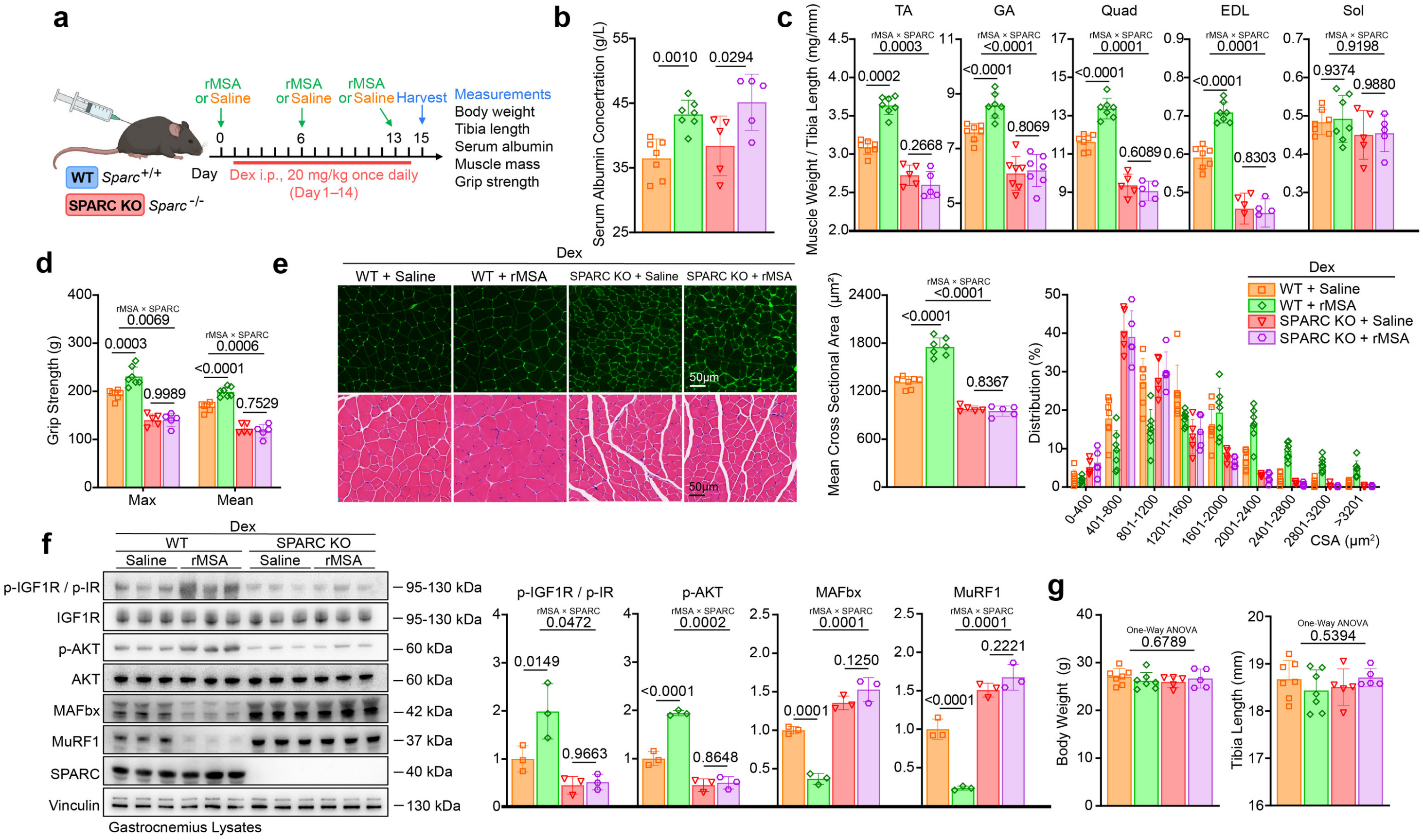


**Fig. S26.** SPARC is required for albumin-dependent skeletal muscle protection during dexamethasone treatment. (a) Experimental design in dexamethasone (Dex)-treated wild-type (WT; $Sparc^{+/+}$) and global secreted protein acidic and rich in cysteine-knockout (SPARC KO; $Sparc^{-/-}$) mice receiving saline or recombinant mouse serum albumin (rMSA). Dex was administered intraperitoneally at 20 mg $kg^{-1}$ once daily on days 1–14, and tissues were collected on day 15. (b–g) Endpoint serum albumin concentration (b), tibialis anterior (TA), gastrocnemius (GA), quadriceps (Quad), extensor digitorum longus (EDL) and soleus (Sol) wet weights normalised to tibial length (c), absolute maximum and mean four-limb grip strength (d), representative wheat germ agglutinin (WGA)- and haematoxylin and eosin (H&E)-stained GA sections, mean myofibre cross-sectional area (CSA) and CSA distribution (e), immunoblots and quantification of immunoreactivity for the phosphorylated forms of insulin-like growth factor 1 receptor and insulin receptor (p-IGF1R/p-IR), phosphorylated AKT (p-AKT), muscle atrophy F-box protein (MAFbx) and muscle RING-finger protein 1 (MuRF1) (f), and body weight and tibial length (g). An immunoblot of SPARC in (f) is included to validate the corresponding protein deficiency. p-IGF1R/p-IR and p-AKT were normalised to total IGF1R and total AKT, respectively; MAFbx and MuRF1 were normalised to Vinculin. Data are mean ± SD; each point represents one biologically independent mouse. For (b–e, g), $n = 7$ mice per WT treatment group and $n = 5$ mice per SPARC KO treatment group; for (f), $n = 3$ mice per group, with all samples shown. Data in (b, g) were analysed by one-way ANOVA followed by Tukey’s multiple-comparisons test. Quantitative data in (c–f) were analysed by ordinary two-way ANOVA followed by Šídák’s multiple-comparisons test, with rMSA treatment and SPARC status as factors. CSA distributions in (e) show mouse-level percentages within each interval. Exact omnibus or interaction and multiplicity-adjusted $P$ values are shown, as applicable. Scale bars, 50 μm (e).

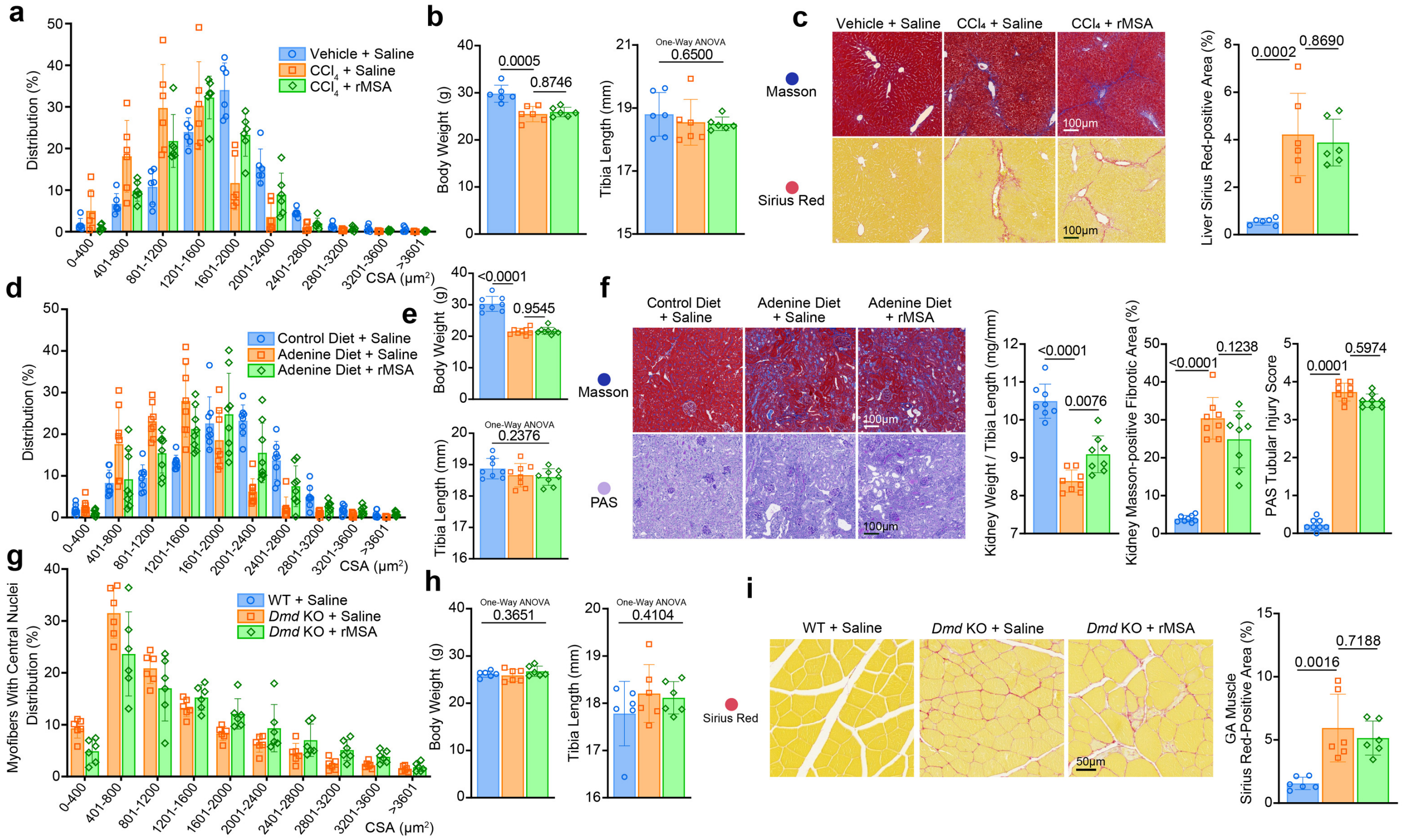


**Fig. S27.** Skeletal muscle and organ-level outcomes of albumin supplementation in liver injury, kidney injury and dystrophin deficiency. (a–c) Gastrocnemius (GA) myofibre cross-sectional area (CSA) distribution (a), body weight and tibial length (b), and representative Masson’s trichrome- and Sirius Red-stained liver sections and Sirius Red-positive area (c) in vehicle-treated wild-type (WT; $Alb^{+/+}$) mice receiving saline and mice with carbon tetrachloride ($CCl_4$)-induced chronic liver injury receiving saline or recombinant mouse serum albumin (rMSA), corresponding to Fig. 7a–e. (d–f) GA myofibre CSA distribution (d), body weight and tibial length (e), and representative Masson’s trichrome- and periodic acid–Schiff (PAS)-stained kidney sections, kidney weight normalised to tibial length, Masson-positive fibrotic area and PAS tubular injury score (f) in control-diet WT mice receiving saline and mice with adenine-induced chronic kidney injury receiving saline or rMSA, corresponding to Fig. 7f–j. (g) CSA distribution of centrally nucleated GA myofibres in dystrophin-deficient knockout (*Dmd* KO; B10-Dmd-KO) mice receiving saline or rMSA.

(h, i) Body weight and tibial length (h), and representative Sirius Red-stained GA sections and Sirius Red-positive area (i) in age-matched C57BL/10 WT mice receiving saline and *Dmd* KO mice receiving saline or rMSA, corresponding to Fig. 7k–m. All mice were male. The $CCl_4$ and adenine studies used 9–13-week-old WT mice, and the *Dmd* KO study enrolled mice at 4 weeks of age. Data are mean ± SD; each point represents one biologically independent mouse. For (a–c), $n = 6$ mice per group; for (d–f), $n = 8$ mice per group; for (g), $n = 6$ mice per *Dmd* KO treatment group; for (h, i), $n = 6$ mice per group. Body weight and tibial length in (b, e, h), histopathological quantifications in (c, i), and kidney weight and Masson-positive fibrotic area in (f) were analysed by one-way ANOVA followed by Tukey’s multiple-comparisons test. PAS tubular injury scores in (f) were analysed using the Kruskal–Wallis test followed by Dunn’s multiple-comparisons test. Myofibre CSA distributions in (a, d, g) show the percentage of fibres within each CSA interval calculated for each mouse and were not subjected to an additional omnibus statistical test. Exact omnibus and multiplicity-adjusted $P$ values are shown, as applicable. Scale bars, 100 μm (c, f) and 50 μm (i).

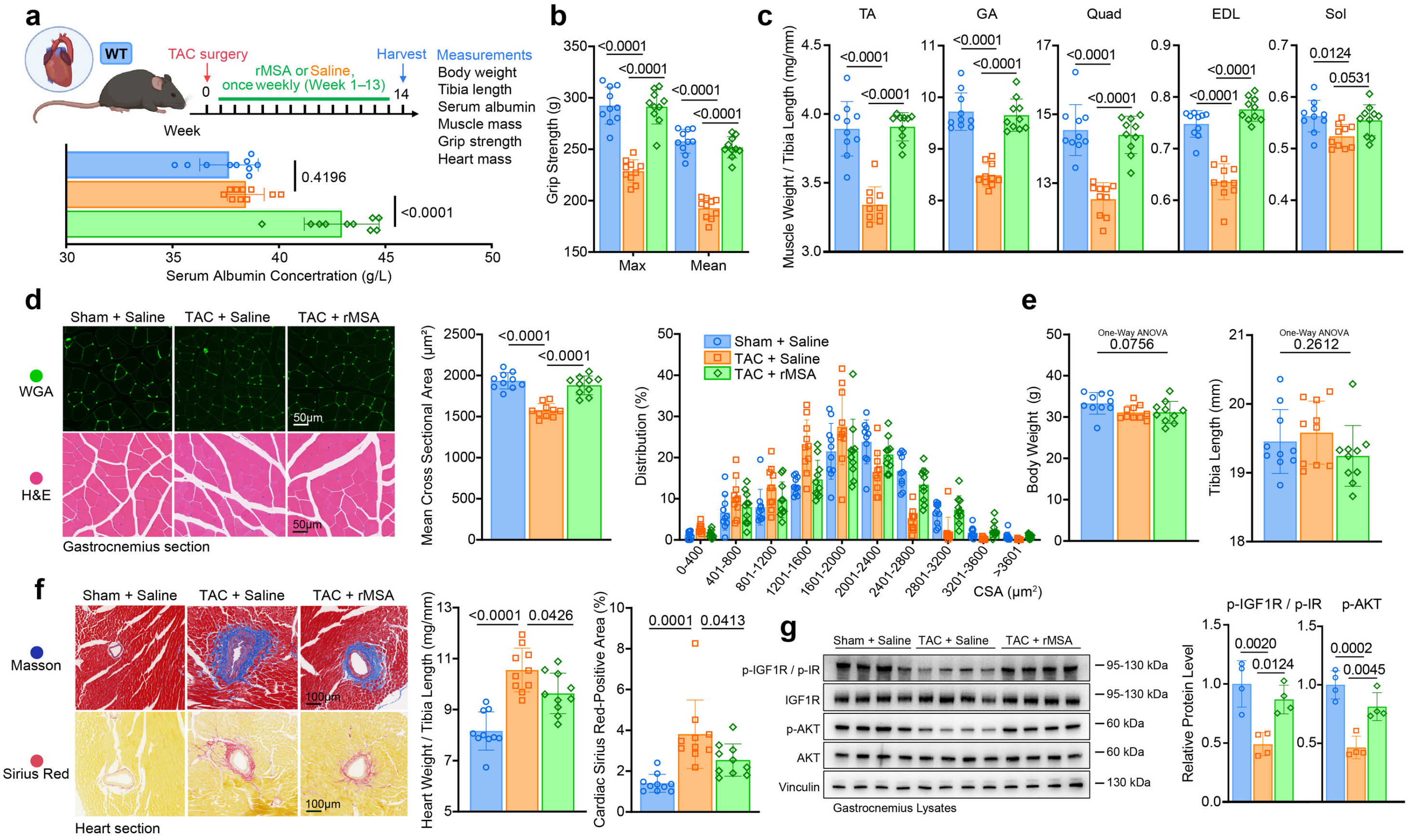


**Fig. S28.** Skeletal muscle and cardiac outcomes of albumin supplementation after transverse aortic constriction. (a–g) Experimental design and endpoint serum albumin concentration (a), absolute maximum and mean four-limb grip strength (b), tibialis anterior (TA), gastrocnemius (GA), quadriceps (Quad), extensor digitorum longus (EDL) and soleus (Sol) wet weights normalised to tibial length (c), representative wheat germ agglutinin (WGA)- and haematoxylin and eosin (H&E)-stained GA sections, mean myofibre cross-sectional area (CSA) and CSA distribution (d), body weight and tibial length (e), representative Masson’s trichrome- and Sirius Red-stained heart sections, heart weight normalised to tibial length and cardiac Sirius Red-positive area (f), and representative immunoblots and quantification of immunoreactivity for the phosphorylated forms of insulin-like growth factor 1 receptor and insulin receptor (p-IGF1R/p-IR) and phosphorylated AKT (p-AKT) in GA lysates (g) in sham-operated wild-type (WT; C57BL/6J) mice receiving saline and mice subjected to transverse aortic constriction (TAC) while receiving saline or recombinant mouse serum albumin (rMSA). p-IGF1R/p-IR and p-AKT were normalised to total IGF1R and total AKT, respectively. TAC surgery was performed in 9–13-week-old male WT mice. Data are mean ± SD; each point represents one biologically independent mouse. For (a–f), $n = 10$ mice per group; for (g), $n = 4$ mice per group, with all analysed samples shown in the immunoblot. Quantitative data, except the myofibre CSA distribution in (d), were analysed by one-way ANOVA followed by Tukey’s multiple-comparisons test. Myofibre CSA distributions in (d) show the percentage of fibres within each CSA interval calculated for each mouse and were not subjected to an additional omnibus statistical test. Exact omnibus and multiplicity-adjusted $P$ values are shown, as applicable. Scale bars, 50 μm (d) and 100 μm (f).

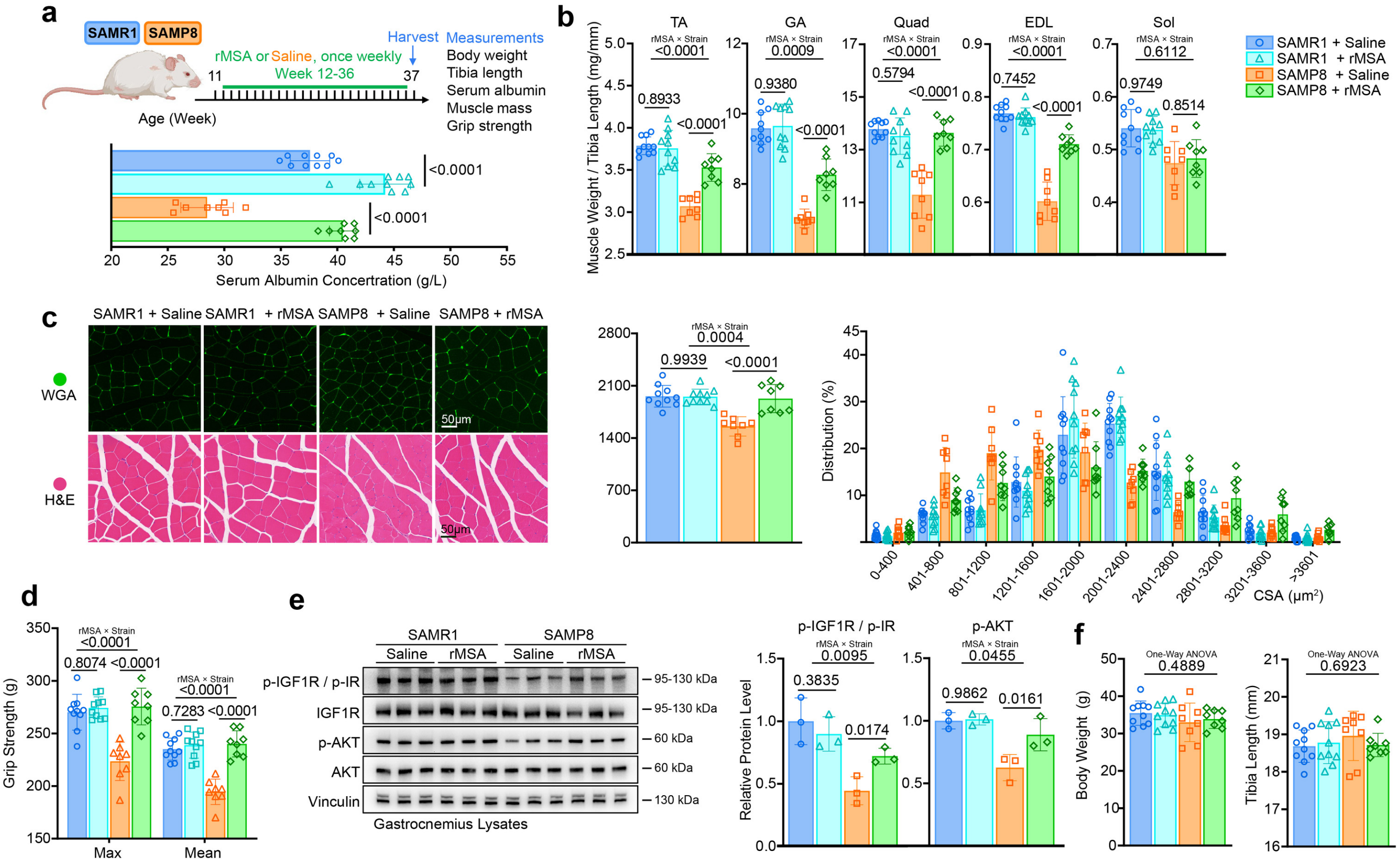


**Fig. S29.** Systemic albumin supplementation preserves skeletal muscle in accelerated ageing. (a–f) Experimental design and endpoint serum albumin concentration (a), tibialis anterior (TA), gastrocnemius (GA), quadriceps (Quad), extensor digitorum longus (EDL) and soleus (Sol) wet weights normalised to tibial length (b), representative wheat germ agglutinin (WGA)- and haematoxylin and eosin (H&E)-stained GA sections, mean myofibre cross-sectional area (CSA) and CSA distribution (c), absolute maximum and mean four-limb grip strength (d), immunoblots and quantification of immunoreactivity for the phosphorylated forms of insulin-like growth factor 1 receptor and insulin receptor (p-IGF1R/p-IR) and phosphorylated AKT (p-AKT) (e), and body weight and tibial length (f) in male senescence-accelerated mouse resistant 1 (SAMR1) and senescence-accelerated mouse prone 8 (SAMP8) mice receiving saline or recombinant mouse serum albumin (rMSA). Mice entered the study at 11 weeks of age, received weekly saline or rMSA from 12 to 36 weeks of age and were analysed at 37 weeks of age. p-IGF1R/p-IR and p-AKT were normalised to total IGF1R and total AKT, respectively. Data are mean ± SD; each point represents one biologically independent mouse. For (a–d, f), $n = 10$ mice per SAMR1 treatment group and $n = 8$ mice per SAMP8 treatment group; for (e), $n = 3$ samples per group, with all samples shown in the immunoblot. Serum albumin concentration in (a) and body weight and tibial length in (f) were analysed by one-way ANOVA followed by Tukey’s multiple-comparisons test. Normalised muscle wet weights in (b), mean myofibre CSA in (c), grip strength in (d) and immunoblot quantifications in (e) were analysed by ordinary two-way ANOVA followed by Šídák’s multiple-comparisons test, with strain and rMSA treatment as factors. CSA distributions show mouse-level percentages within each interval. Exact omnibus or interaction $P$ values and multiplicity-adjusted $P$ values are shown, as applicable. Scale bars, 50 μm.

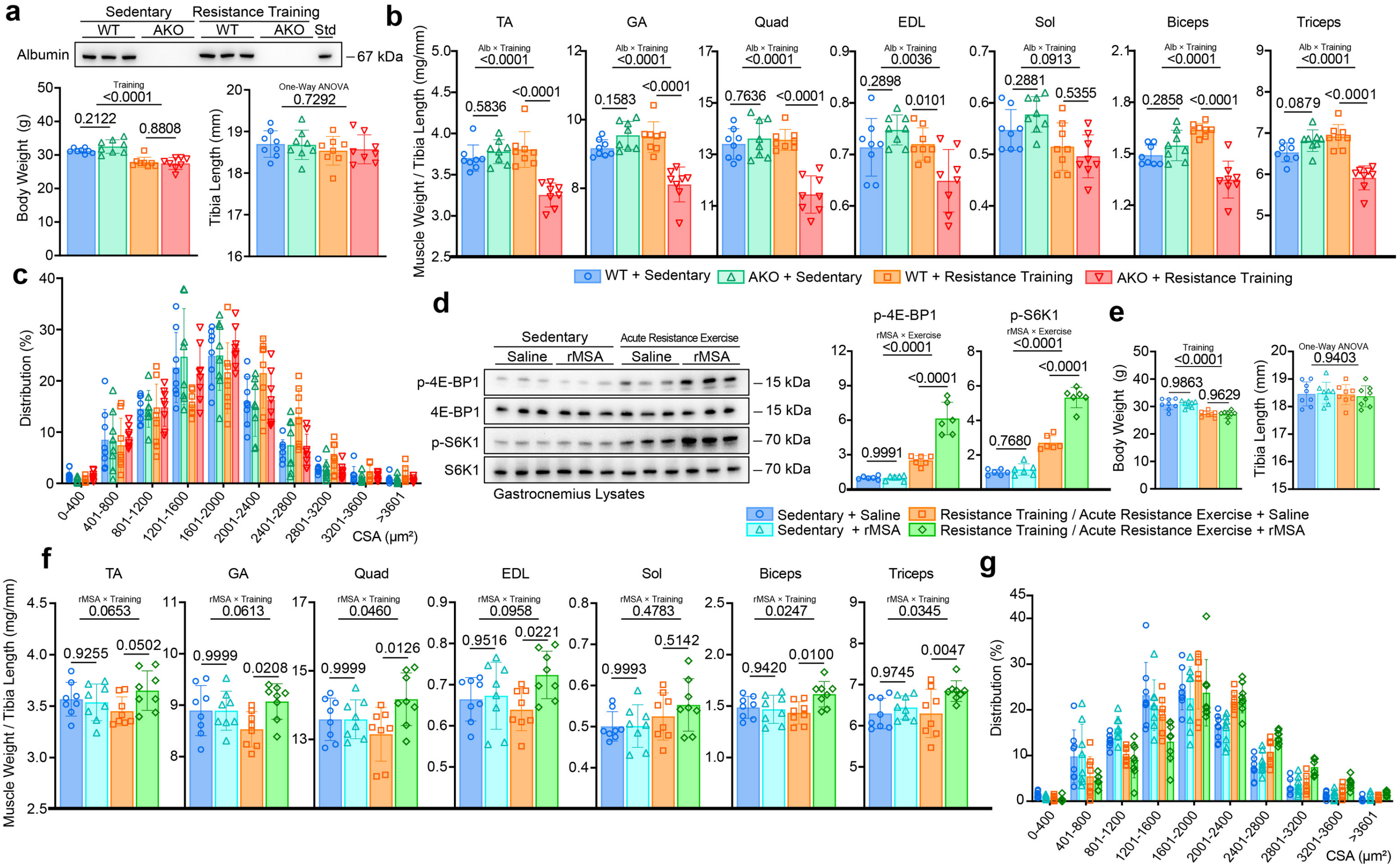


**Fig. S30.** Albumin deficiency and supplementation during resistance-training adaptation. (a) Representative serum albumin immunoblot, body weight and tibial length in sedentary and resistance-trained male wild-type (WT; $Alb^{+/+}$) and constitutive albumin-knockout (AKO; $Alb^{-/-}$) mice corresponding to Fig. 8a–d. (b) Tibialis anterior (TA), gastrocnemius (GA), quadriceps (Quad), extensor digitorum longus (EDL) and soleus (Sol), biceps and triceps wet weights normalised to tibial length. (c) GA myofibre cross-sectional area (CSA) distribution. (d) Representative immunoblots and quantification of phosphorylated eukaryotic translation initiation factor 4E-binding protein 1 (p-4EBP1) and phosphorylated ribosomal protein S6 kinase 1 (p-S6K1) in GA lysates from an independent cohort of sedentary WT mice and WT mice collected 4 h after a single bout of weighted ladder climbing, with each activity condition receiving a single intravenous injection of saline or recombinant mouse serum albumin (rMSA; 1 g $kg^{-1}$) 2 days before the exercise bout or the corresponding time point in sedentary controls, using the same cohort as Fig. 8j. (e–g) Body weight and tibial length (e),

TA, GA, Quad, EDL, Sol, biceps and triceps wet weights normalised to tibial length (f), and GA myofibre CSA distribution (g) in sedentary and resistance-trained WT mice receiving saline or rMSA. Phosphorylated proteins were normalised to their corresponding total proteins. All mice were male and 9–13 weeks of age at study initiation. Data are mean ± SD; each point represents one biologically independent mouse. For (a–c, e–g), $n = 8$ mice per group; three representative serum samples per group are shown in (a). For (d), $n = 6$ mice per group, with three representative samples per group shown. Body weight in (a) and normalised muscle wet weights in (b) were analysed by two-way ANOVA followed by Šídák’s multiple-comparisons test, with albumin status and resistance training as factors. Immunoblot quantifications in (d) were analysed by two-way ANOVA followed by Šídák’s multiple-comparisons test, with rMSA treatment and acute resistance exercise as factors. Body weight in (e) and normalised muscle wet weights in (f) were analysed by two-way ANOVA followed by Šídák’s multiple-comparisons test, with rMSA treatment and resistance training as factors. Tibial length in (a, e) was analysed by one-way ANOVA followed by Tukey’s multiple-comparisons test. CSA distributions in (c, g) show the percentage of fibres within each CSA interval calculated for each mouse and were not subjected to an additional omnibus statistical test. Exact omnibus, interaction and multiplicity-adjusted $P$ values are shown, as applicable. The standard (Std) lane contains a recombinant mouse serum albumin standard.

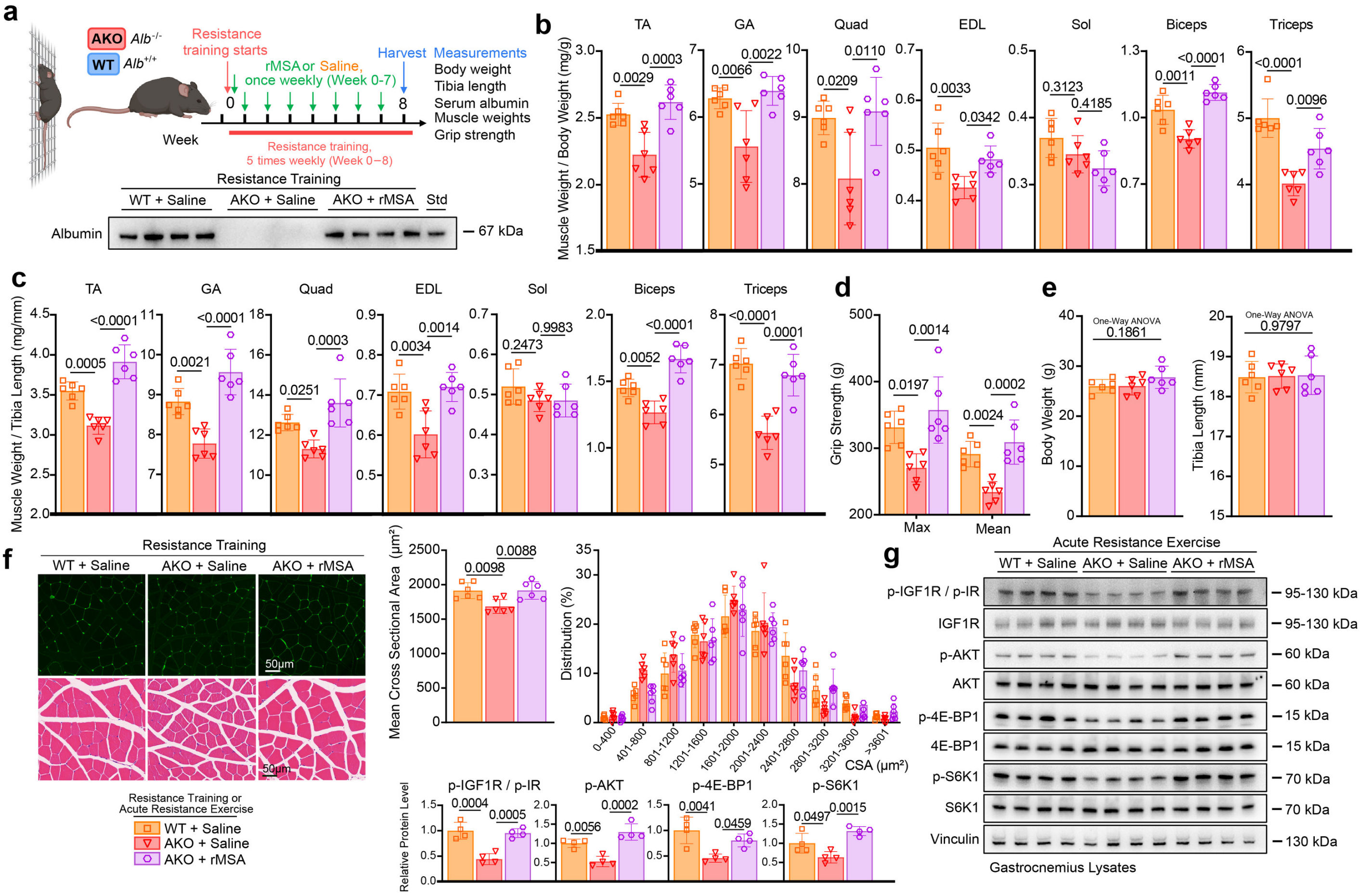


**Fig. S31.** Albumin repletion during resistance-training adaptation. (a) Experimental design and representative serum albumin immunoblot for albumin repletion during an 8-week resistance-training programme in wild-type (WT; $Alb^{+/+}$) mice receiving saline, constitutive albumin-knockout (AKO; $Alb^{-/-}$) mice receiving saline and AKO mice receiving recombinant mouse serum albumin (rMSA), with intravenous injections once weekly during weeks 0–7. (b, c) Tibialis anterior (TA), gastrocnemius (GA), quadriceps (Quad), extensor digitorum longus (EDL) and soleus (Sol), biceps and triceps wet weights normalised to body weight (b) or tibial length (c). (d) Absolute maximum and mean four-limb grip strength. (e) Body weight and tibial length. (f) Representative wheat germ agglutinin (WGA)- and haematoxylin and eosin (H&E)-stained GA sections, mean myofibre cross-sectional area (CSA) and CSA distribution. (g) Representative immunoblots and quantification of immunoreactivity for the phosphorylated forms of insulin-like growth factor 1 receptor and insulin receptor (p-IGF1R/p-IR) and phosphorylated AKT (p-AKT), phosphorylated eukaryotic translation initiation factor 4E-binding protein 1 (p-4EBP1) and phosphorylated ribosomal protein S6 kinase 1 (p-S6K1) in GA lysates from an independent acute resistance-exercise cohort of WT mice receiving saline, AKO mice receiving saline and AKO mice receiving rMSA. Saline or rMSA (1.5 g $kg^{-1}$) was administered as a single intravenous injection 2 days before a single bout of weighted ladder climbing, and tissues were collected 4 h after exercise. Phosphorylated proteins were normalised to their corresponding total proteins; Vinculin is shown as a loading control in (g). All mice were male and 9–13 weeks of age at study initiation. Data are mean ± SD; each point represents one biologically independent mouse. For (a–f), $n = 6$ mice per group; four representative serum samples per group are shown in (a). For (g), $n = 4$ mice per group, with all samples shown. Quantitative data in (b–e), mean CSA in (f) and immunoblot quantifications in (g) were analysed by one-way ANOVA followed by Tukey’s multiple-comparisons test. CSA distributions in (f) show the percentage of fibres within each CSA interval calculated for each mouse and were not subjected to an additional omnibus statistical test. Exact omnibus, interaction and multiplicity-adjusted $P$ values are shown, as applicable. Scale bars, 50 μm (f). The standard (Std) lane contains a recombinant mouse serum albumin standard.

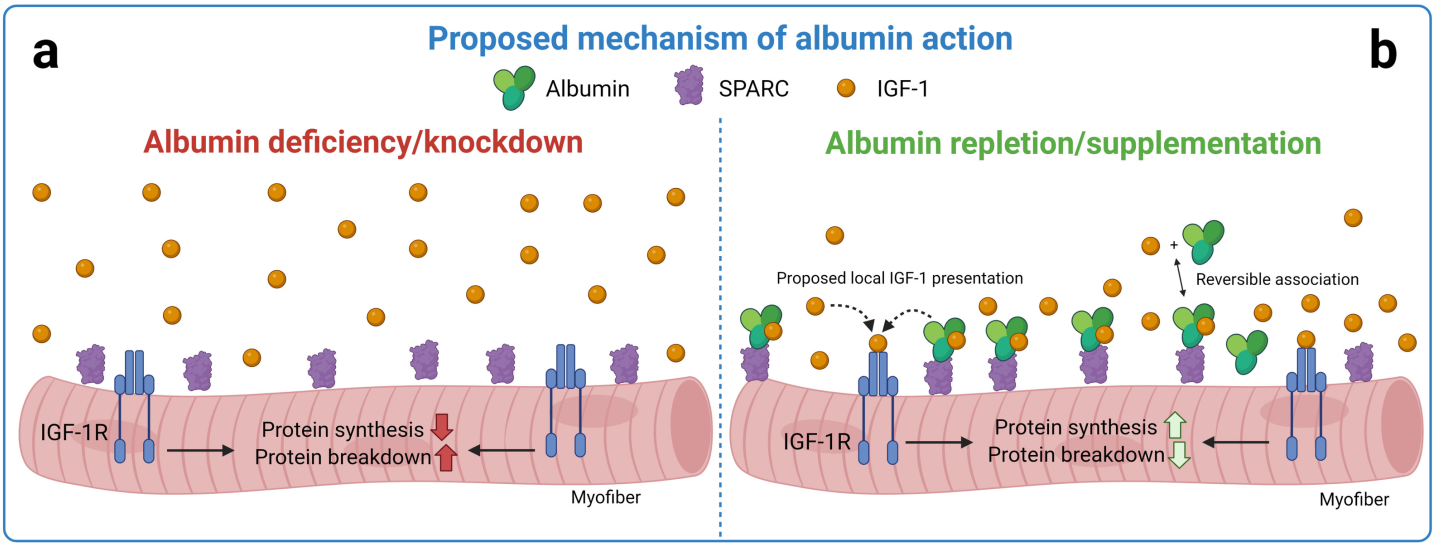


**Fig. S32.** Proposed model of albumin-dependent IGF-1 presentation in skeletal muscle. (a) Under albumin deficiency or knockdown, local presentation of insulin-like growth factor 1 (IGF-1) to the insulin-like growth factor 1 receptor (IGF1R) at the myofibre surface is proposed to be reduced, with reduced protein synthesis and increased protein breakdown. (b) With albumin repletion or supplementation, albumin reversibly associates with IGF-1, and secreted protein acidic and rich in cysteine (SPARC) is proposed to support their local enrichment near the myofibre surface, facilitating IGF-1 presentation to its receptor. In this model, protein synthesis increases and protein breakdown decreases. Molecular positions and densities are schematic.
